# Temporal restructuring reshapes biodiversity–environment relationships in insects across cities

**DOI:** 10.64898/2026.12.02.770877

**Authors:** Atilla Çelikgil, Alexandra Schmidt, Selina Friedel, Linda Boockmann, Panagiotis Theodorou

## Abstract

Biodiversity–environment relationships are often treated as temporally stable despite seasonal restructuring of ecological communities. We examined how insect biodiversity and its environmental associations varied from late spring through summer across 326 sites along rural–urban gradients in three German cities. Differences in sampling date were more strongly associated with species composition than geographic distance, particularly for bees and hoverflies, while community trait composition followed temporal trajectories across insect guilds. Urban intensity, landscape characteristics and local habitat conditions were associated with guild-specific variation in species and trait composition, richness and abundance. Urban intensity was negatively associated with wasp and hoverfly richness and abundance, whereas these relationships were weak in bees. Approximately one-third of the biodiversity–environment relationships fluctuated substantially relative to constant-effect expectations, particularly those involving flowering plant richness, semi-natural cover, landscape diversity and land surface temperature. Our findings highlight the importance of accounting for temporal variation when assessing biodiversity patterns and their responses to urban environmental gradients.

## 1 Introduction

Biodiversity patterns emerge from the interplay between environmental conditions and ecological processes operating across multiple spatial and temporal scales^1,2^. Landscape composition, configuration and connectivity shape the spatial distribution of resources and dispersal pathways, while local environmental conditions, including microclimate, resource availability and habitat quality, influence species occurrence and persistence^3,4^. These environmental gradients underpin much of our understanding of biodiversity responses to natural and anthropogenic change^3,5^. Yet biodiversity-environment relationships are often treated as temporally stationary, despite the inherently dynamic nature of ecological communities and the processes governing their assembly^1,6,7^.

Seasonal changes in species composition, abundance and functional characteristics challenge this assumption of temporal stationarity. Species differ in phenology, life-history strategies and resource requirements, leading to changes in community composition and the relative representation of ecological strategies throughout the season^6–9^. As species with contrasting environmental requirements become active or decline in abundance, the strength and potentially the direction of community-level biodiversity–environment relationships may shift^6,10–12^. Importantly, such shifts may arise even when species-specific environmental responses remain unchanged, simply because different species contribute to community-level biodiversity patterns at different times. Consequently, environmental associations estimated during one part of the season may differ from those inferred at another^6,10^. This raises an important distinction between accounting for seasonal variation in biodiversity and determining whether biodiversity–environment relationships themselves change through time.

Yet, many landscape ecological studies are better suited to addressing the former than the latter. Studies frequently rely on restricted sampling periods or biodiversity observations aggregated across time^6,13–15^. Even when temporal variation is considered, sampling date is often included as an additional predictor or represented by broad seasonal categories (e.g., early vs. late season or dry vs. wet season)^14,16^ or linear trends^17^. While these approaches can capture temporal patterns in biodiversity, they do not necessarily reveal nonlinear changes in the strength or direction of its associations with environmental conditions^6,7^. This limitation may be particularly consequential in urban landscapes, where biodiversity responds to multiple, interacting environmental gradients. Urbanisation simultaneously modifies habitat composition and configuration, microclimatic conditions and resource availability^18,19^, creating heterogeneous environments and context-dependent biodiversity responses^15,20–23^. Previous research has demonstrated that urban and agricultural landscapes can alter seasonal patterns of bee abundance and richness^24^. However, identifying temporal changes in biodiversity is not equivalent to determining whether its relationships with environmental conditions vary throughout the season. Whether such associations exhibit continuous temporal variation, and which environmental gradients are most affected, therefore remains insufficiently understood.

Insect communities provide a particularly suitable system for investigating temporal variation in biodiversity–environment relationships because species differ markedly in their phenology, life histories and resource requirements^25,26^. For example, many solitary bees, including several *Andrena* and *Osmia* species, are primarily active in spring, whereas other bee species emerge or remain active later in the season^27^. Social wasp colonies generally increase in size throughout summer, while solitary wasps exhibit species-specific activity periods^28,29^. Hoverflies also display diverse phenological strategies, with adult activity and larval development linked to resources that differ among species^30^. Such differences contribute to seasonal variation in species composition^26,31^ and the relative representation of ecological strategies, including body size, nesting behaviour, diet breadth and trophic relationships^22,32^. At the same time, the availability of floral resources, nesting substrates and larval habitats varies both spatially and seasonally^33,34^. Together, these differences provide an opportunity to examine whether temporal changes in community composition are accompanied by variation in biodiversity–environment relationships and whether such patterns differ among insect guilds.

To investigate these patterns, we sampled bees, wasps and hoverflies at 326 sites across three German cities (Hamburg, Leipzig and Halle) between late May and late August, with each site surveyed once. Given this temporally staggered sampling design, we modelled spatial structure, assessed the representation of environmental gradients across sampling dates and used constant-effect simulations to evaluate temporal fluctuations in environmental associations relative to stationary expectations. Combining analyses of species composition, community trait composition and biodiversity metrics within a Bayesian spatiotemporal framework (Fig. 1), we addressed three related questions. First, how do species and trait composition differ across sampling dates and environmental gradients and to what extent is community dissimilarity associated with temporal versus geographic separation? Second, how are urban intensity, landscape characteristics and local habitat conditions associated with species richness and abundance, and do these relationships differ among bees, wasps and hoverflies? Third, do the strength and direction of biodiversity–environment relationships vary nonlinearly throughout the sampling period and does the observed temporal variation exceed that expected under models with temporally constant environmental effects? Together, our study provides an integrated assessment of temporal community restructuring and variation in biodiversity–environment relationships, highlighting the importance of considering sampling date when interpreting ecological patterns across heterogeneous landscapes.

**Fig. 1.**
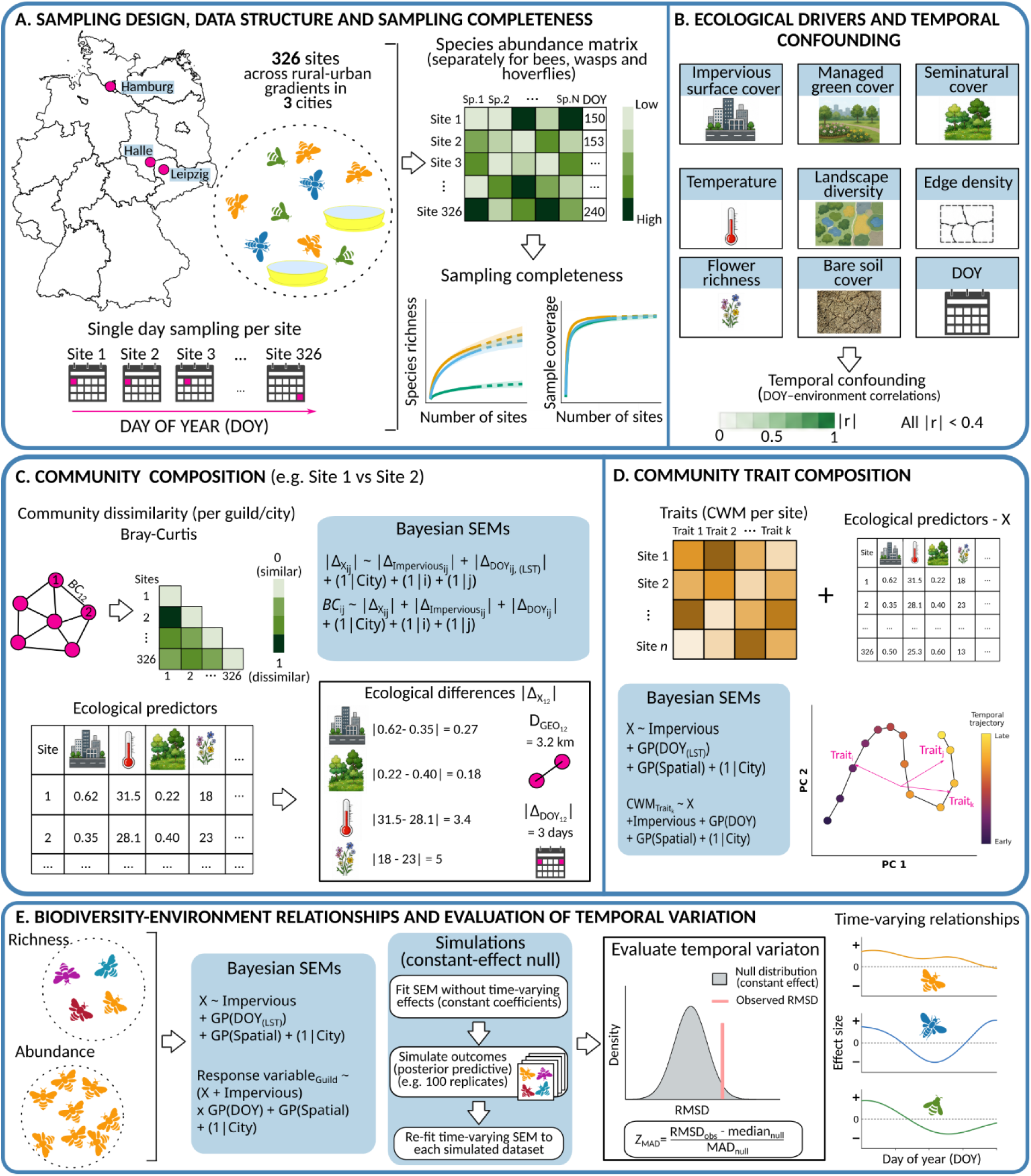
Study design and analytical framework for examining temporal variation in biodiversity–environment relationships across rural–urban gradients. **(A)** Insect communities were sampled once at 326 sites across three German cities. Species abundance matrices were constructed for bees, wasps and hoverflies, and sampling completeness was evaluated. **(B)** Environmental predictors were examined for temporal sampling imbalances. **(C)** Bayesian structural equation models (SEMs) related community dissimilarity to environmental, temporal and geographic differences. **(D)** Bayesian SEMs assessed environmental and temporal associations with community-weighted traits, with principal component analysis (PCA) visualising temporal trajectories. **(E)** Bayesian spatiotemporal SEMs estimated time-averaged and time-varying associations between environmental predictors and insect richness and abundance. Temporal variation was evaluated against 100 constant-effect null simulations, retaining the observed sampling design and refitting the time-varying models. Observed and simulated coefficient dispersion were compared using root-mean-square deviation (RMSD) and median absolute deviation (MAD)-standardised scores (Z_MAD_).

## 2 Results

Across 326 sampling sites in three German cities (Hamburg, Leipzig and Halle), we recorded 15,735 individuals representing 127 bee species, 116 wasp species and 30 hoverfly species (Fig. 2, Figs S1 & S2). Sampling covered late May to late August, with most sites surveyed during the central sampling period (Fig. 2D). Incidence-based rarefaction and extrapolation curves continued to increase with sampling effort, particularly for bees and wasps, indicating that additional species would likely be detected with further sampling (Fig. 2E). Nevertheless, estimated sample coverage was high across all three guilds, reaching 97.3% for bees, 95.4% for wasps and 94.5% for hoverflies (Fig. 2E). Thus, the surveys captured a high proportion of the estimated species-incidence probability despite incomplete species inventories. Species richness and abundance generally differed little among urban green-space types, although some guild-specific differences were observed (Fig. S3, Tables S1–S6).

**Fig. 2.**
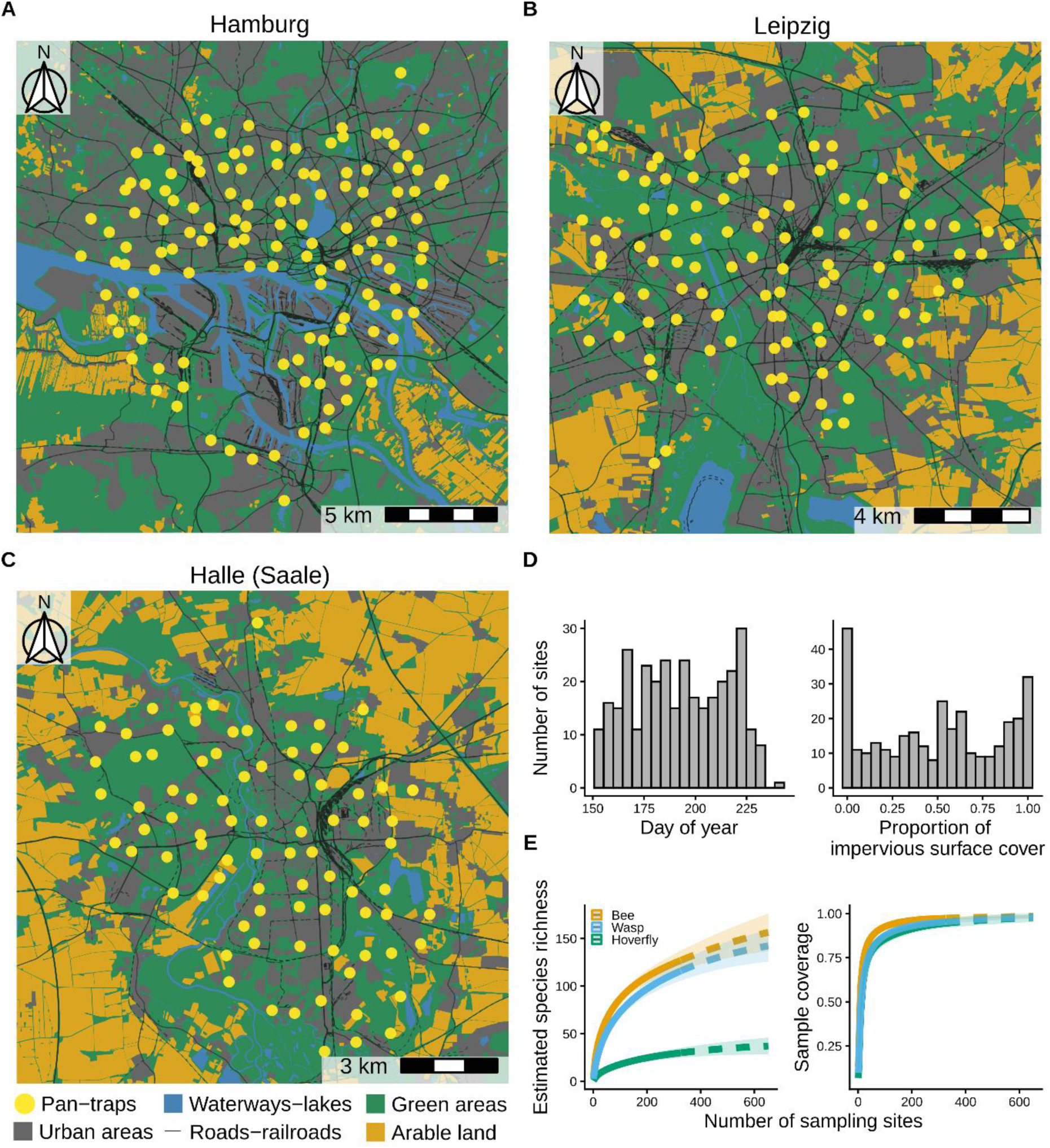
**(A–C)** Spatial distribution of sampling locations (yellow points; pan traps) in **(A)** Hamburg, **(B)** Leipzig, and **(C)** Halle (Saale). Background layers show land cover classes, including urban areas (grey), green areas (green), arable land (orange), waterways and lakes (blue), and major roads and railways (black lines). Maps were generated in R using OpenStreetMap data. © OpenStreetMap contributors; data available under the Open Database License (ODbL, https://opendatacommons.org/licenses/odbl/). **(D)** Distribution of sampling dates (day of year) and impervious surface cover across sampling sites. Histograms show the number of sites per bin. **(E)** Incidence-based rarefaction and extrapolation of species richness for bees, wasps and hoverflies across 326 sampling sites. Solid lines represent interpolated species richness, dashed lines indicate extrapolation to twice the observed sampling effort (652 sites), and shaded areas represent 95% confidence intervals based on 200 bootstrap replicates. Symbols indicate observed species richness at the reference sample size.

Environmental characteristics varied substantially along the urbanisation gradient, broadly reflecting the hypothesised relationships in the a priori structural equation models (SEMs) (Figs. S4 & S5, Tables S1–S21). Increasing impervious surface cover was associated with lower seminatural cover, landscape diversity and managed green cover, but higher edge density, whereas associations with land surface temperature (LST) were comparatively weak. Across sampling sites, impervious and seminatural cover ranged from 0 to 1, managed green cover from 0 to 0.95, landscape diversity from 0 to 2.13, edge density from 0.01 to 0.363 and LST from 17.1 to 44.3 °C (500 m buffer). Across all three cities, environmental predictors at the 500 m scale showed relatively weak to moderate correlations with day of year (|r| < 0.4; Figs. S6–S7), indicating that environmental gradients were broadly represented across the sampling period.

### 2.1 Species composition across temporal and environmental gradients

Community dissimilarity increased with temporal separation between sampling sites across all three insect guilds, revealing pronounced temporal structuring of species composition (Fig. 3; Tables S7–S12). Temporal separation was the strongest positive predictor of community dissimilarity in bees (posterior median = 0.219, PD = 1.00) and hoverflies (0.149, PD = 1.00), whereas its association was comparatively weaker in wasps (0.038, PD = 1.00). In contrast, geographic distance showed weak and uncertain associations across all three guilds, indicating that differences in sampling date were more strongly associated with community dissimilarity than geographic separation.

**Fig. 3.**
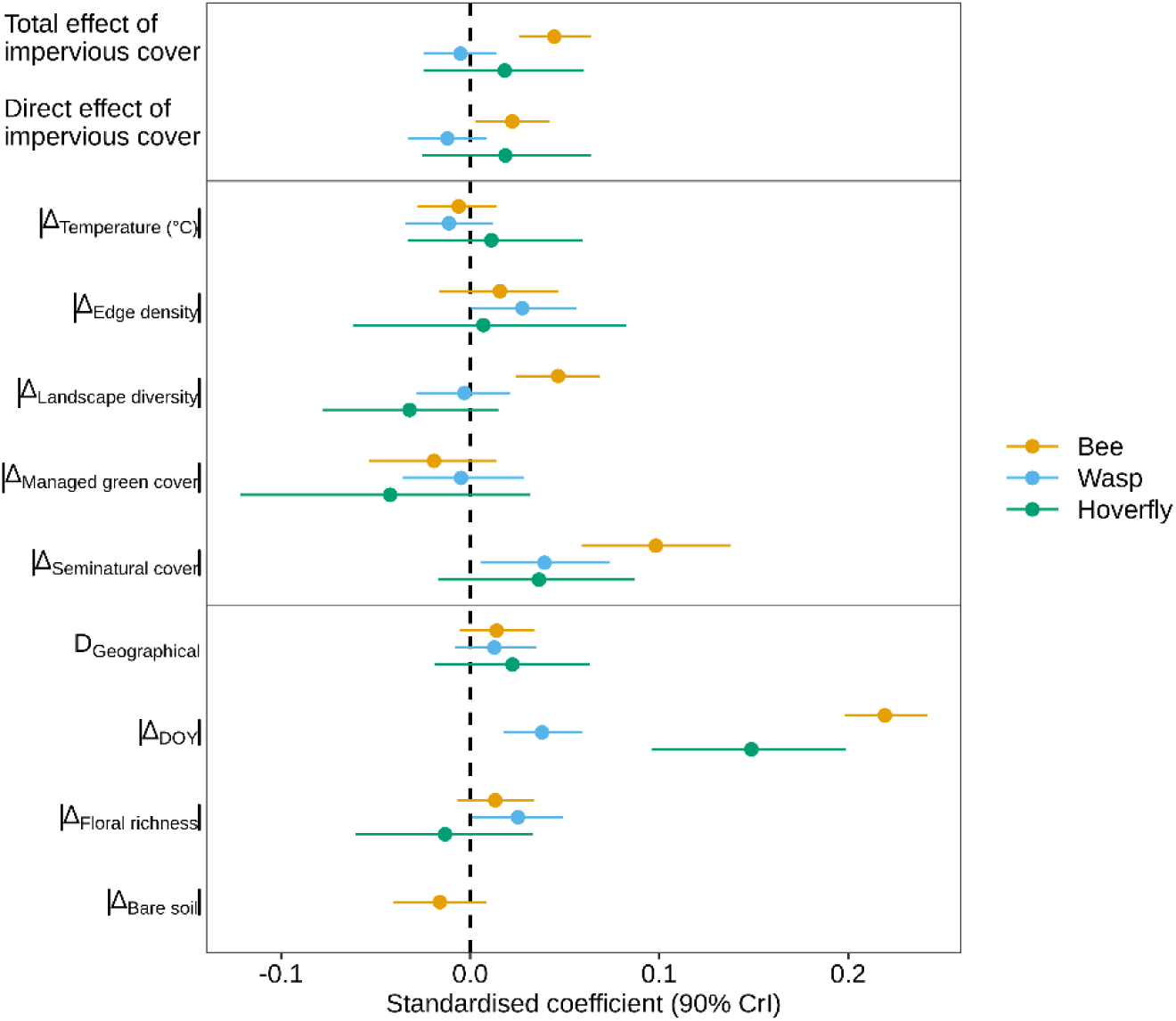
Associations of environmental differences, temporal separation and geographic difference with insect community dissimilarity estimated using Bayesian structural equation models (SEMs). Points show posterior medians and horizontal bars indicate 90% credible intervals for bees (yellow), wasps (blue) and hoverflies (green). Estimates include direct and total associations of impervious surface cover, alongside differences in land surface temperature, edge density, landscape diversity, managed green cover, seminatural cover, flowering plant richness and bare soil cover (bees only). Temporal separation was expressed as the absolute difference in day of year (|ΔDOY|). Environmental predictors were expressed as absolute differences between sampling sites (|Δ|) and standardised within each guild. Positive coefficients indicate greater community dissimilarity with increasing predictor values. The dashed vertical line indicates zero association.

Sensitivity analyses incorporating an interaction between temporal separation and geographic distance revealed that the strength of the temporal association declined with increasing geographic distance, particularly in hoverflies (interaction coefficient = −0.059, PD = 0.99), with a weaker tendency in bees (−0.018, PD = 0.93; Fig. S8; Tables S10–S12). Nevertheless, the conditional associations with temporal separation remained positive at both short and long geographic distances (±1 SD) in bees and hoverflies, suggesting that the temporal patterns were not restricted to comparisons among geographically distant sites. No clear interaction was detected in wasps.

Landscape and local environmental differences further contributed to community dissimilarity, although their associations varied among insect guilds (Fig. 3; Tables S7–S9). In bees, greater differences in impervious surface cover were positively associated with community dissimilarity through both direct (0.022, PD = 0.97) and total associations (0.044, PD = 1.00), whereas corresponding associations in wasps and hoverflies were weak and uncertain. Among landscape variables, differences in seminatural cover and landscape diversity showed the strongest positive associations with bee dissimilarity (0.098, PD = 1.00; 0.047, PD = 1.00, respectively). Wasp dissimilarity was positively associated with differences in seminatural cover (0.039, PD = 0.97), edge density (0.028, PD = 0.95) and local flowering plant richness (0.025, PD = 0.96). In contrast, landscape and local environmental associations were generally weaker and more uncertain in hoverflies. Differences in managed green cover and LST showed little evidence of consistent associations across guilds, while differences in bare soil cover exhibited a weak, uncertain negative association with bee dissimilarity.

### 2.2 Trait composition across temporal and environmental gradients

Community trait composition varied across sampling dates in all three insect guilds, following distinct temporal trajectories through multivariate trait space (Fig. 4, Figs. S9 & S10. Tables S13–S15). These patterns indicate substantial temporal variation in the functional characteristics of sampled communities. Across the urbanisation gradient, predicted trajectories occupied different positions in trait space, although their overall temporal patterns remained broadly similar (Fig. S10).

**Fig. 4.**
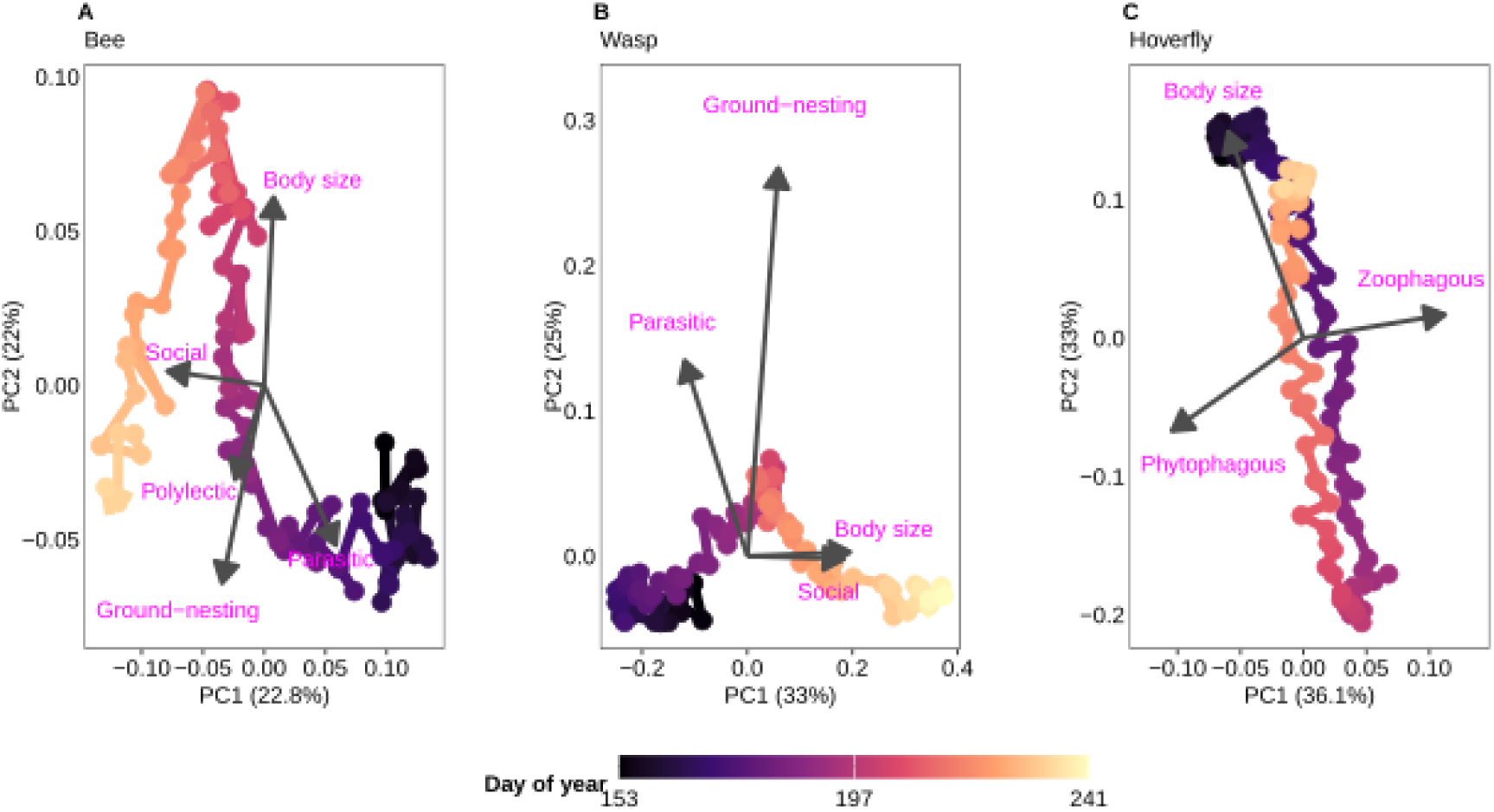
Temporal trajectories in community trait composition of **(A)** bees, **(B)** wasps and **(C)** hoverflies based on principal component analysis (PCA) of posterior-predicted community-weighted mean (CWM) trait values from Bayesian models. Separate PCAs were performed for each insect guild, with impervious surface cover held at its mean. Point colours indicate sampling date, from early (dark) to late (light), while arrows show trait contributions to the PCA axes. Traits included body size, ground-nesting, polylectic diet, sociality and parasitism for bees; body size, ground-nesting, sociality and parasitism for wasps; and body size, zoophagous larvae and phytophagous larvae for hoverflies.

Associations between environmental characteristics and community trait composition differed among guilds (Fig. S9; Tables S13–S15). In bees, increasing impervious surface cover was associated with greater relative representation of ground-nesting species (0.030, PD = 0.97) and polylectic species (0.022, PD = 0.97), whereas parasitic species showed a weaker negative association (−0.013, PD = 0.94). In wasps, urban intensity was positively associated with community-weighted body size (0.037, PD = 0.97) and the relative representation of social species (0.055, PD = 1.00). Similarly, hoverfly communities exhibited larger community-weighted body size with increasing urban intensity (0.070, PD = 1.00), while associations with larval feeding strategies were weak and uncertain. These patterns were primarily reflected in the total associations with urban intensity, whereas direct associations were generally less strongly supported.

Landscape and local environmental variables showed additional guild-specific associations with community trait composition (Fig. S9; Tables S13–S15). In bees, increasing flowering plant richness was associated with lower representation of polylectic (−0.029, PD = 0.97) and parasitic species (−0.030, PD = 1.00), while bare soil was also negatively associated with parasitic species (−0.022, PD = 0.99). In wasps, LST was positively associated with community-weighted body size (0.105, PD = 0.91) and the representation of social species (0.070, PD = 0.90). Flowering plant richness showed a negative association with the representation of parasitic species (−0.047, PD = 0.94). In hoverflies, increasing flowering plant richness was associated with smaller community-weighted body size (−0.050, PD = 0.98). Associations with the remaining landscape variables were generally weak or uncertain across guilds.

### 2.3 Temporal variation in biodiversity–environment associations

Fitted associations between environmental characteristics and insect biodiversity differed among guilds and followed nonlinear trajectories across the sampling period (Figs. 5–6; Figs. S11–S15; Tables S16–S21). Urban intensity showed predominantly negative direct associations with wasp richness and abundance. However, the corresponding total associations were weaker. Hoverflies also exhibited predominantly negative total associations with urban intensity for richness and abundance, with the magnitude and occasionally the direction of fitted associations varying across sampling dates. In contrast, bees exhibited comparatively weak total associations with urban intensity, with estimates close to zero for both richness and abundance, despite fluctuations in their fitted temporal trajectories.

**Fig. 5.**
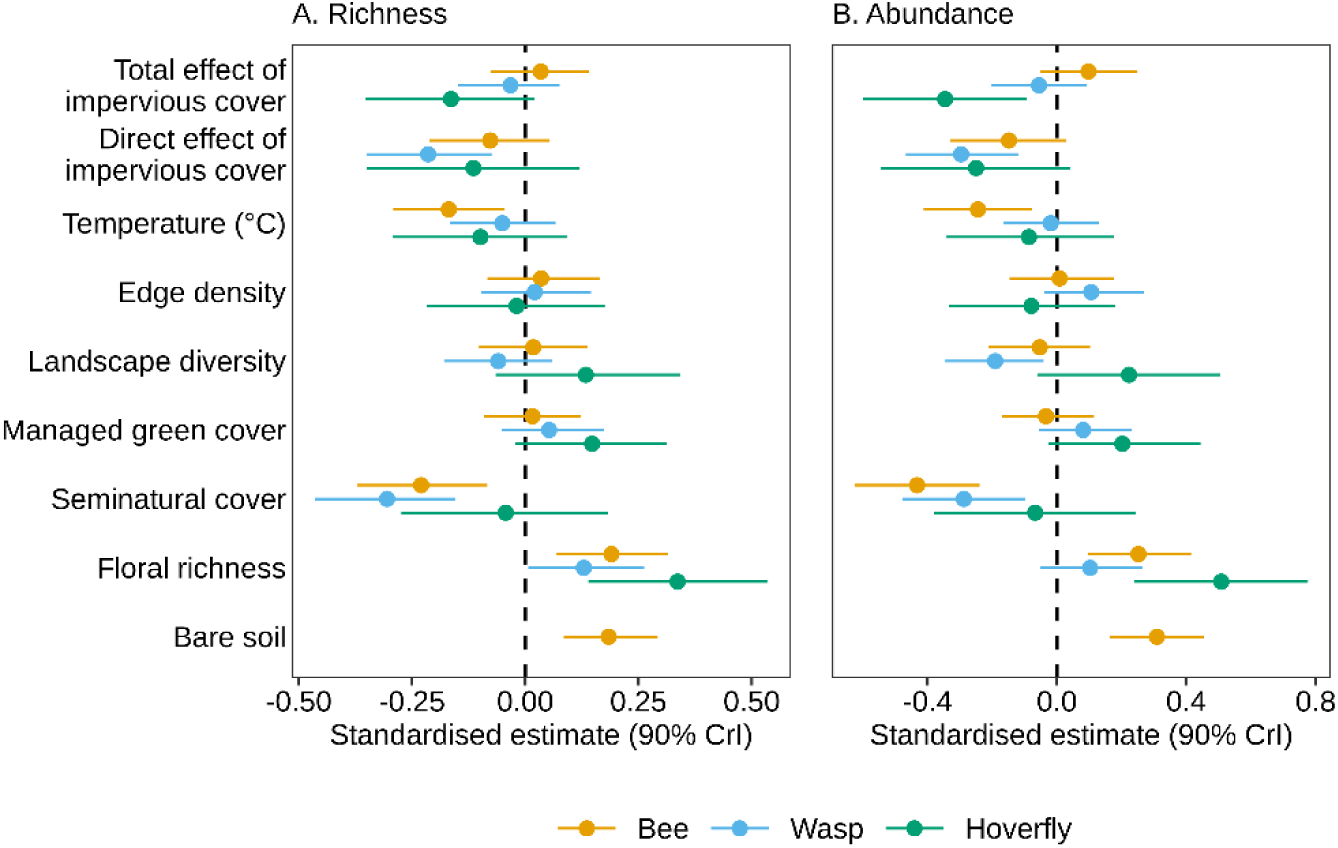
Time-averaged associations between environmental predictors and **(A)** species richness and **(B)** abundance, estimated using Bayesian structural equation models (SEMs). Points show posterior medians and horizontal bars indicate 90% credible intervals for bees (orange), wasps (blue) and hoverflies (green). Estimates were averaged across the sampling period to account for temporally varying effects. Predictors included direct and total associations of impervious surface cover, landscape characteristics (land surface temperature, edge density, landscape diversity, managed green cover and seminatural cover) and local habitat variables (flowering plant richness and bare soil cover, bees only). Coefficients represent changes on the log-link scale per standard deviation increase in each predictor. The dashed vertical line indicates zero association.

**Fig. 6.**
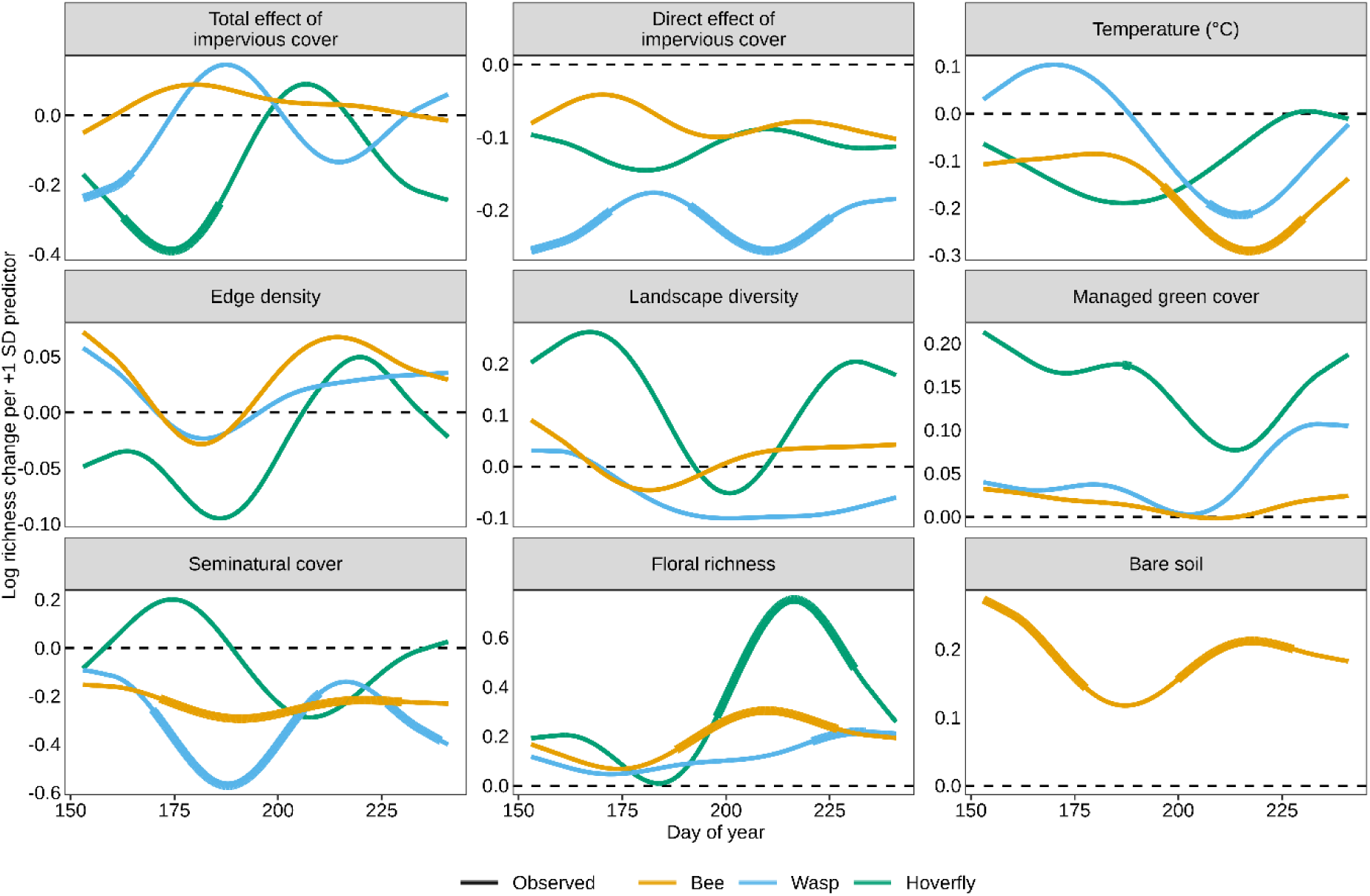
Time-varying associations of environmental predictors and insect species richness estimated using Bayesian spatiotemporal models. Lines show posterior median coefficients across the sampling period for bees (orange), wasps (blue) and hoverflies (green). Coefficients represent changes in log species richness per standard deviation increase in each predictor, conditional on day of year (DOY). Impervious surface cover included direct and total associations. Bold segments indicate directional support (probability of direction, PD ≥ 0.89), while thinner segments indicate lower directional support. The dashed horizontal line indicates zero association.

Landscape characteristics showed additional guild-specific patterns. Seminatural cover was predominantly negatively associated with bee and wasp richness and abundance, whereas fitted associations in hoverflies fluctuated more strongly and changed direction across the sampling period. Landscape diversity showed predominantly negative associations with bee and wasp abundance, while hoverfly associations were more variable. Managed green cover was positively associated with hoverfly richness and abundance across much of the sampling period, although the strength of these associations fluctuated. Associations with edge density were generally weaker and less consistent among guilds.

Land surface temperature also showed distinct temporal patterns among guilds. In bees, fitted associations with richness and abundance became increasingly negative towards the later part of the sampling period. Wasp richness exhibited a transition from positive associations earlier in the season to negative associations later, while abundance associations were more variable. Hoverfly responses with LST were comparatively weak or inconsistent. Local habitat resources were generally positively associated with biodiversity, particularly flowering plant richness in hoverflies and bare soil cover in bees. The positive associations between flowering plant richness and hoverfly richness and abundance were especially pronounced during parts of the season, while bare soil cover remained positively associated with bee richness and abundance across much of the sampling period.

To assess whether temporal fluctuations in biodiversity–environment associations were elevated relative to constant-effect expectations, we compared the observed root-mean-square deviation (RMSD) of each coefficient trajectory with its simulated null distribution using median absolute deviation (MAD)-standardised scores (*Z*_MAD_; see Methods). Of the 50 evaluated relationships, 16 (32%) exhibited temporal fluctuations exceeding three MADs above the null median (*Z*_MAD_ > 3, Tables S22 & S23). These departures involved flowering plant richness (four relationships), seminatural cover (four), LST (four) and landscape diversity (three) and the total association of impervious surface cover with wasp richness.

The most pronounced temporal dispersion relative to constant-effect expectations was observed for the association between flowering plant richness and hoverfly abundance (*Z*_MAD_ = 11.88), followed by LST and bee abundance (*Z*_MAD_ = 7.45), flowering plant richness and hoverfly richness (*Z*_MAD_ = 7.17), and seminatural cover and wasp richness (*Z*_MAD_ = 7.11). Among the remaining relationships exceeding the threshold, elevated temporal dispersion was observed for seminatural cover in relation to wasp abundance and hoverfly richness and abundance; landscape diversity in relation to abundance across all three guilds; flowering plant richness in relation to bee richness and wasp abundance; LST in relation to bee richness and wasp richness and abundance; and the total association of impervious surface cover with wasp richness (*Z*_MAD_ = 3.20–7.03).

## 3 Discussion

Across three German cities, our findings reveal that the timing of observation is an important dimension of insect biodiversity patterns and their environmental associations. Differences in sampling dates were strongly associated with species composition, while predicted functional composition also varied across the sampling period. Importantly, temporal variation in biodiversity–environment relationships was concentrated in particular environmental gradients rather than occurring uniformly across predictors or insect guilds. Together, these findings suggest that understanding biodiversity responses to environmental conditions requires considering not only which species and ecological strategies are represented within communities, but also when these communities are observed.

## Temporal restructuring of species and trait composition

Temporal separation was more strongly associated with community dissimilarity than geographic distance, particularly in bees and hoverflies, highlighting the importance of seasonal dynamics in structuring insect assemblages. These patterns are consistent with pronounced phenological differences among insects in emergence, activity periods, voltinism and resource requirements^14,26,31,35–37^. Consequently, sites with similar environmental characteristics may support distinct assemblages depending on when they are surveyed. Notably, the association between temporal separation and community dissimilarity persisted among geographically proximate sites, while its strength declined with increasing geographic distance, most clearly in hoverflies. This suggests that sampling date may be particularly important for distinguishing insect assemblages among nearby sites, where differences in species pools and broad environmental conditions are likely to be smaller.

Temporal restructuring also extended to the predicted functional characteristics of insect communities, with all three guilds showing distinct trajectories in community-weighted trait composition across the sampling period. Such patterns are consistent with temporal changes in the relative representation of species exhibiting contrasting body sizes, nesting strategies, sociality and trophic requirements^22,32^. Interestingly, although predicted trait trajectories occupied different positions within multivariate trait space along the urbanisation gradient, their overall temporal patterns remained broadly similar. This suggests that spatial environmental gradients and sampling date capture partly distinct dimensions of functional community organisation: urban conditions are associated with differences in the ecological strategies represented within assemblages, while seasonal differences influence their relative representation across sampling dates. Such patterns highlight the importance of considering both taxonomic and functional composition when interpreting insect community differences across heterogeneous landscapes.

### Environmental gradients alter community composition beyond richness and abundance

Urban intensity and landscape characteristics were associated with differences in species and trait composition, although responses varied among insect guilds. Bees showed the clearest compositional differentiation along the urbanisation gradient, accompanied by greater relative representation of ground-nesting and polylectic species and a weaker tendency towards reduced representation of parasitic taxa. These patterns may reflect differences in nesting opportunities, floral resource heterogeneity and the ability of species to exploit variable resources in urban environments^21,38,39^. Interestingly, the greater relative representation of ground-nesting bees contrasts with the negative responses of below-ground-nesting bees reported in a broader meta-analysis^22^, potentially reflecting differences in local habitat conditions, regional species pools and the distinction between relative trait representation and absolute abundance. In wasps and hoverflies, associations between urban intensity and species composition were generally weaker, although urbanisation was associated with larger community-weighted body size in both guilds and greater representation of social wasps.

Landscape structure and local habitat characteristics provided additional dimensions of community differentiation. Differences in seminatural cover and landscape diversity were associated with greater bee community dissimilarity, while seminatural cover and edge density were also associated with wasp dissimilarity. These relationships may reflect variation in habitat resources, nesting opportunities and species-specific habitat requirements. Associations with hoverfly species composition were comparatively weak, indicating that the environmental gradients examined did not structure all guilds equally. Moreover, taxonomic differences were not always accompanied by equally pronounced changes in community-weighted traits, suggesting that species replacement along environmental gradients may occur among taxa sharing broadly similar ecological strategies. Local flowering plant richness was also associated with functional composition, including lower relative representation of polylectic and parasitic bees and parasitic wasps, potentially reflecting differences in the habitat requirements and resource use of the species represented within communities^40,41^.

Importantly, compositional differences were not consistently reflected in species richness or abundance. This contrast was particularly evident in bees, for which urban intensity was associated with pronounced differences in species and trait composition despite comparatively weak total associations with richness and abundance. Similar patterns have been reported along urbanisation gradients in French cities, where bee communities exhibited substantial species turnover despite relatively stable abundance^42^. Thus, comparable numbers of species or individuals can conceal considerable differences in taxonomic identity and functional characteristics. Assessments relying exclusively on richness and abundance may therefore underestimate ecological differences among sites, reinforcing the importance of integrating complementary dimensions of biodiversity^11,43^.

### Environmental associations vary across the sampling period

Beyond differences in community composition, our analyses revealed that the temporal consistency of biodiversity–environment relationships varied substantially among environmental predictors. Sixteen of the 50 evaluated relationships (32%) exhibited temporal fluctuations exceeding the variability expected under constant-effect models. These elevated departures were concentrated in associations involving flowering plant richness, seminatural cover, land surface temperature and landscape diversity. Together with the pronounced temporal differentiation in species and trait composition, these findings are consistent with the possibility that temporal changes in the representation of species with contrasting ecological requirements contribute to variation in biodiversity–environment associations.

However, this variation was not equally pronounced across environmental drivers. Urban intensity showed predominantly negative direct associations with wasp richness and abundance, whereas negative total associations with hoverfly biodiversity received weaker support and total associations with bee biodiversity were comparatively weak. Although fitted relationships fluctuated across sampling dates, only the total association between impervious surface cover and wasp richness exceeded the three-MAD threshold, whereas none of the direct associations did so. Thus, substantial differences in species and trait composition along the urbanisation gradient were not accompanied by similarly pronounced temporal dispersion in most urban-intensity associations with richness and abundance. This suggests that environmental gradients can be associated with strong compositional differentiation without necessarily exhibiting marked temporal variation in their relationships with aggregate biodiversity metrics. It also indicates that the seasonal context of observation may be more consequential for some habitat and resource gradients than for urban intensity itself.

Among landscape characteristics, seminatural cover showed pronounced temporal dispersion in its associations with wasp and hoverfly richness and abundance, while landscape diversity exhibited elevated dispersion in abundance associations across all three guilds. The predominantly negative associations of seminatural cover with bee and wasp biodiversity contrast with the generally positive contribution of seminatural habitats reported in agricultural landscapes^44,45^. However, these associations should not be interpreted as evidence that seminatural habitats inherently reduce insect biodiversity. They represent conditional relationships within a multivariable model and may reflect the types, configuration and spatial distribution of seminatural habitats represented across the study landscapes. In contrast, managed green cover showed predominantly positive associations with hoverfly richness and abundance, suggesting that different forms of green space may have distinct relationships with insect biodiversity. Consistent with these patterns, Kammerer et al.^14^ also identified seasonal differences in the relative importance of landscape-scale and local habitat resources for bee communities. Together, these findings suggest that the ecological relevance of landscape characteristics may differ across sampling periods, potentially reflecting variation in habitat use and resource requirements among the species active at different times.

Land surface temperature provided another example of temporal variation in environmental associations. In bees, fitted relationships with richness and abundance became increasingly negative towards later sampling dates, while wasp richness showed a transition from positive to negative associations. Temporal dispersion was particularly pronounced for both richness and abundance in bees and wasps. Such patterns may be consistent with seasonal differences in species composition, thermal requirements and activity, together with changes in the physiological and behavioural constraints associated with temperature^46–49^. However, land surface temperature represents a landscape-level thermal characteristic rather than direct measurements of the conditions experienced by individual insects. These mechanisms therefore remain plausible explanations rather than processes demonstrated by our analyses. Nevertheless, the results suggest that temperature–biodiversity relationships inferred during restricted sampling periods may not capture the range of associations observed across the season.

Local habitat resources also exhibited distinct temporal patterns. Flowering plant richness was generally positively associated with insect biodiversity, particularly hoverfly richness and abundance, but the strength of these associations varied considerably across sampling dates. Notably, the association between flowering plant richness and hoverfly abundance exhibited the most pronounced temporal dispersion relative to constant-effect expectations, with elevated dispersion also observed for hoverfly richness, wasp abundance and bee richness. These patterns suggest that the importance of floral resources may vary seasonally across insect guilds, potentially reflecting differences in phenology, resource requirements and the ecological roles of flowering plants. For bees, floral resources are essential for adult nutrition and larval provisioning, whereas adult wasps may exploit floral nectar while depending on other resources, including prey or hosts, for reproduction. Hoverflies similarly depend on floral resources as adults but exhibit diverse larval feeding strategies and habitat requirements^30,50^. Consequently, seasonal changes in community composition and resource availability could therefore contribute to variation in floral-resource associations across guilds, although the underlying mechanisms may differ. Previous studies have documented seasonal variation in insect responses to local habitat resources^14,51^, and substantial seasonal turnover in floral composition and nectar availability in urban gardens^52^. These findings highlight the potential importance of considering resource availability and insect community composition together when interpreting associations between local habitat conditions and biodiversity.

Taken together, these patterns suggest that temporal variation in environmental associations may reflect a combination of changes in community composition, resource availability and environmental constraints. However, our analyses cannot establish the relative contribution of these mechanisms. The broader implication is that environmental relationships should not automatically be assumed to remain consistent throughout the sampling season, particularly for habitat, resource and temperature gradients whose ecological relevance may differ among insect guilds and sampling periods.

### Methodological considerations and implications

Our study integrates species composition, functional traits and biodiversity–environment relationships across three cities, although the single-visit sampling design requires careful interpretation. Temporal patterns were inferred from comparisons among sites sampled at different dates rather than repeated observations of the same communities. We addressed potential confounding by accounting for geographic structure, evaluating the temporal representation of environmental gradients and examining community dissimilarity among geographically proximate sites. Constant-effect null simulations further allowed us to evaluate whether observed fluctuations in environmental associations were pronounced relative to those expected under the sampling design. Although these approaches cannot fully exclude spatial confounding or establish within-site seasonal turnover, they provide complementary evidence for the importance of temporal context.

Our findings have important implications for biodiversity monitoring. Surveys conducted across extended sampling periods may capture substantial differences in species and functional composition, while selected environmental associations may also vary across sampling dates. Repeated sampling across seasons and years, ideally combined with temporally resolved measurements of habitat resources and microclimatic conditions, would help disentangle the mechanisms underlying these patterns. More broadly, integrating sampling date with taxonomic, functional and environmental information can improve our understanding of insect community responses across heterogeneous landscapes.

## Conclusions

Our findings challenge the assumption that biodiversity–environment relationships inferred from restricted sampling periods necessarily represent consistent ecological patterns throughout the season. By revealing pronounced temporal variation in selected environmental associations alongside changes in taxonomic and functional community composition, our study highlights the importance of considering when biodiversity is observed, not simply where. More broadly, integrating temporal variation with multiple dimensions of biodiversity can strengthen ecological inference and provide a more informative basis for biodiversity monitoring in heterogeneous landscapes.

## 4 Materials and Methods

### 4.1 Study sites

Field sampling was conducted between 31 May and 24 August 2022 across rural-urban gradients in and around three German cities: Hamburg, Leipzig and Halle (Fig. 2A-D). Within each study region, a grid of 1-km^2^ cells was established, from which cells were randomly selected for sampling. In each selected cell, the green-space habitat closest to the grid-cell centre was surveyed once. Sampling sites encompassed a range of urban and peri-urban green land-uses, including parks, gardens, grasslands, verges and other managed or seminatural habitats (Fig. S1). At each site, sampling was conducted between 08:00 and 17:00 under suitable weather conditions (no rain, clear skies and low wind speeds). In total, 326 sites were surveyed, comprising 132 in Hamburg, 110 in Leipzig and 84 in Halle (Fig. 2A-C). Together, these sites spanned a broad gradient of impervious surface cover across the three study regions (Fig. 2D).

### 4.2 Sample collection, processing and species identification

At each sampling site, two yellow pan traps were deployed approximately 10 m apart to increase within-site sampling coverage. Each trap consisted of a yellow plastic bowl (21 × 17 × 2.8 cm) filled with unscented soapy water. Traps were exposed for approximately nine hours before collection. Yellow pan traps are widely used to sample flying insects, including bees, wasps and hoverflies^53^. Although capture efficiency may vary among taxa^54^, their standardised deployment across all sampling sites ensured consistent sampling effort, facilitating comparisons of insect assemblages among sites. Following collection, specimens were washed and preserved in 100% ethanol at -20 °C until identification.

Specimens belonging to the three focal insect guilds (bees, wasps and hoverflies) were identified to the lowest possible taxonomic level, generally species, using standard morphological identification keys^55–62^. Morphological identification was supplemented by DNA barcoding of the mitochondrial cytochrome c oxidase subunit I (COI) gene^63^; Supplementary Methods 1). Voucher specimens are deposited in the General Zoology research group at Martin Luther University Halle-Wittenberg, Germany. COI sequences were deposited in GenBank under accession numbers PZ159729-PZ160297.

### 4.3 Local and landscape variables

To examine biodiversity-environment relationships, we quantified local (site-level) habitat characteristics and landscape-scale variables known to influence insect communities^13,15,41,45,64^.

At the local scale, we quantified flowering plant richness and bare soil cover as indicators of floral resource diversity and potential nesting habitat for ground-nesting bees, respectively^41,65^. At each sampling site, ten 1-m² quadrats were randomly placed within the sampling area. Flowering plant species were recorded using the mobile application Pl@ntNet v3.9.17 (Pl@ntNet, 2022, ^66^), while bare soil cover was visually estimated. Quadrat-level observations were subsequently averaged to obtain site-level estimates.

At the landscape scale, we quantified urban intensity, landscape composition, landscape heterogeneity, landscape configuration and thermal conditions surrounding each sampling site. Urban intensity was quantified as the proportion of impervious surface cover, using the proportion of land classified as continuous and discontinuous urban fabric in CORINE Land Cover data^67^. Landscape composition was characterised by the proportions of managed green spaces (parks, recreation grounds, allotment gardens and cemeteries) and seminatural habitats (forests, scrublands, grasslands and heathlands). Landscape heterogeneity was quantified using the Shannon diversity index of land-use classes, while landscape configuration was characterised by edge density. Landscape composition and configuration metrics were calculated from regional land-use data obtained through GeoFabrik GmbH (OpenStreetMap-based data; http://www.geofabrik.de/). Thermal conditions were characterised using land surface temperature (LST), extracted from MODIS imagery in Google Earth Engine^68^. For each sampling site, LST was calculated as the median of daily values over a five-day period comprising the sampling day and the preceding four days. Unlike the land-cover variables, LST therefore represented thermal conditions specific to the sampling period at each site.

To account for differences in the spatial extent at which insect guilds respond to landscape characteristics, environmental variables were quantified within circular buffers ranging from 500 to 1,000 m in 100-m increments around each sampling site. We compared preliminary models of the relationships between urban intensity and biodiversity metrics across these spatial scales and selected the best-supported radius for each guild. The resulting scales were 500 m for bees, 600 m for wasps and 800 m for hoverflies, broadly consistent with differences in movement and resource-use characteristics among taxa^30,69,70^. These guild-specific scales were subsequently used in the biodiversity–environment analyses.

Spatial data processing and landscape metric calculations were performed in R v4.6.1^71^, using the packages *rgee* v1.1.8, sf v1.1-1, *terra* v1.9-34, *vegan* v2.7.0 and *exactextractr* v0.10.1^72–76^.

### 4.4 Statistical analyses

#### 4.4.1 Species accumulation and temporal environmental coverage

Sampling completeness was assessed separately for bees, wasps and hoverflies using incidence-based rarefaction and extrapolation implemented in the R package *iNEXT* v3.0.2^77^. Analyses were based on species presence-absence matrices comprising all 326 sampling sites, including sites where no individuals or the focal guild were recorded. Sampling sites were treated as sampling units and species richness was extrapolated to twice the observed sampling effort (652 sites). Sampling completeness was further evaluated using incidence-based sample coverage and asymptotic species richness estimates (Chao2), with 95% confidence intervals obtained from 200 bootstrap replicates.

Because each site was sampled only once, differences among sampling dates could partly reflect variation in the environmental characteristics of the surveyed sites. We therefore assessed the temporal representation of environmental gradients by examining correlations between day of year (DOY) and environmental predictors, both across all sites and separately for each city. Predictor distributions were further examined within two-week sampling intervals to evaluate their representation throughout the season (Fig. S6). To identify potential imbalances along the urbanisation gradient, we additionally quantified the number of sampling sites within combinations of two-week DOY intervals and impervious surface-cover classes at the 500 m buffer scale (Fig. S7). These diagnostics were used to assess temporal sampling imbalances and the overlap of environmental conditions across sampling dates.

#### 4.4.2 Effects of categorical land-use classes

To examine variation in insect biodiversity among urban green-space types (allotments, cemeteries, forests, grasslands, parks, residential gardens, verges, shrublands, wastelands and water verges), we fitted Bayesian generalised linear mixed models (GLMMs) separately for species richness and abundance within each guild. Richness and abundance were modelled using negative binomial distributions. Models included flowering plant richness and bare soil cover (for bees) as covariates, with land-use class and city included as random intercepts. Nonlinear temporal and spatial variation were accounted for using Gaussian processes (GPs) over DOY and projected geographic coordinates, respectively, with Matérn covariance functions. Differences among land-use classes were evaluated using posterior pairwise contrasts. Because all pairwise contrasts were derived from the same joint posterior distribution, this approach provides a coherent treatment of the multiplicity that arises when many land-use classes are compared simultaneously^78^.

#### 4.4.3 Species composition analyses

Species composition was analysed separately for bees, wasps and hoverflies using pairwise Bray-Curtis dissimilarities calculated from species abundance matrices with the *vegdist* function in the R package *vegan* v2.7.0^75^. Pairwise comparisons were restricted to sampling sites within the same city where focal guild was recorded. To investigate how differences in urban intensity, landscape characteristics, local habitat conditions and sampling date were associated with community dissimilarity, we fitted separate Bayesian structural equation models (SEMs) for each guild. These models represented hypothesised direct and indirect pathways linking differences in impervious surface cover to community dissimilarity through five landscape variables (Fig. S4).

For each guild, differences in impervious surface cover (|Δ_Impervious cover_|) were included as the focal predictor, with LST (|Δ_Temperature_|), edge density (|Δ_Edge density_|), landscape diversity (|Δ_Landscape diversity_|), proportion of managed green cover (|Δ_Managed green cover_|) and proportion of seminatural cover (|Δ_Seminatural cover_|) specified as potential mediators. All environmental differences were expressed as absolute differences between sites, with landscape variables calculated at guild-specific spatial scales (500 m for bees, 600 m for wasps and 800 m for hoverflies). The five mediator responses were modelled jointly using a multivariate Gaussian distribution, allowing for correlated residual variation. Each mediator was modelled as a function of differences in impervious surface cover, with temporal separation (|ΔDOY|) additionally included as a predictor of temperature differences. Community dissimilarity was modelled as a function of differences in impervious cover, the five landscape mediators, geographic distance (D_Geographical_), temporal separation (|Δ_DOY_|) and differences in local flowering plant richness (|Δ_Floral richness_|). Bee models additionally included differences in bare soil cover (|Δ_Bare soil cover_|). Community-dissimilarity was modelled using an ordered beta distribution^79^, accommodating dissimilarity values of zero and one. City-level random intercepts and multi-membership site-level random effects were included in the mediator and community-dissimilarity submodels to account for variation among cities and the non-independence of pairwise comparisons involving shared sites. Continuous predictors were standardised separately for each insect guild. Direct, mediator-specific indirect and total associations between differences in impervious cover and community dissimilarity were estimated from the joint posterior distributions.

To evaluate the extent to which temporal associations with community dissimilarity depended on spatial separation, we conducted a sensitivity analysis incorporating an interaction between temporal separation (|Δ_DOY_|) and geographic distance. This allowed us to estimate how the association between temporal separation and community dissimilarity varied across geographic distances, with particular emphasis on geographically proximate sites, where differences associated with broad-scale spatial separation are reduced. We examined the conditional temporal effects and their posterior uncertainty across the observed geographic-distance gradient to assess whether positive temporal associations persisted at short distances. Models without the interaction were retained as the primary analyses, while interaction models were used to evaluate the spatial dependence and robustness of the observed temporal associations (Fig. S8).

#### 4.4.4 Trait composition analyses

Community trait composition was analysed separately for bees, wasps and hoverflies using abundance-weighted community mean (CWM) trait values based on species-level ecological information compiled from the literature (references provided in the accompanying trait dataset). For bees, we considered body size, nesting strategy (ground- vs. above-ground-nesting), diet breadth (polylectic vs. oligolectic), sociality (solitary vs. social) and parasitic lifestyle. For wasps, we considered body size, nesting strategy (ground- vs. above-ground-nesting), sociality (solitary vs. social) and parasitic lifestyle. For hoverflies, we considered body size and larval feeding strategy (zoophagous, phytophagous or saprophagous). Categorical traits were represented by binary indicators, such that their CWMs reflected the relative abundance of individuals belonging to each trait category. For continuous traits, CWMs represented abundance-weighted mean trait values. All CWMs were calculated separately for each sampling site.

To examine associations between urban intensity and community trait composition, we fitted multivariate Bayesian SEMs separately for each insect guild. Following the hypothesised pathways described above, impervious surface cover was linked to community trait composition both directly and indirectly through five landscape variables: LST, edge density, landscape diversity, managed green cover and seminatural cover. Environmental predictors were quantified at guild-specific spatial scales (500 m for bees, 600 m for wasps and 800 m for hoverflies). The five landscape mediators were modelled as functions of impervious cover, with LST additionally including a nonlinear effect of DOY. The CWM submodels included impervious surface cover, all five landscape mediators and local flowering plant richness as predictors, with bare soil cover additionally included for bees. Mediator and CWM responses were fitted jointly using multivariate Gaussian models, allowing for correlated residual variation among responses. City was included as a random intercept, while nonlinear temporal and spatial variation in CWMs was accounted for using GPs over DOY and two-dimensional projected geographic coordinates, respectively. Continuous predictors were standardised before model fitting. Direct, mediator-specific indirect and total associations of impervious surface cover with community trait composition were derived from the joint posterior distributions.

To visualise temporal patterns in community trait composition, we generated posterior-predicted CWM values across the observed sampling period and summarised their multivariate variation using principal component analysis (PCA), performed separately for each insect guild. The first two principal components (PC1 and PC2) were used to visualise predicted temporal trajectories through trait space across sampling dates. To explore how these trajectories differed along the urbanisation gradient, we additionally generated predictions at four standardised levels of impervious surface cover (−1.5, −0.5, 0.5 and 1.5 SD), accounting for corresponding model-predicted changes in the landscape mediators.

#### 4.4.5 Biodiversity–environment relationships

Relationships between environmental drivers and insect biodiversity were examined using Bayesian SEMs fitted separately for species richness and abundance within each guild. Following the framework described above, the models represented hypothesised direct and indirect pathways, linking urban intensity, measured as impervious surface cover, to biodiversity through five landscape variables: LST, edge density, landscape diversity, proportion of managed green cover and proportion of seminatural cover. Environmental variables were quantified at guild-specific spatial scales (500 m for bees, 600 m for wasps and 800 m for hoverflies).

Each SEM comprised five Gaussian mediator submodels and one biodiversity submodel, fitted jointly. The landscape mediators were modelled as functions of impervious surface cover, with LST additionally including a nonlinear effect of DOY. City was included as a random intercept in the mediator submodels and residual correlations were estimated among the Gaussian mediator responses. Species richness and abundance were modelled using negative binomial distributions with log-link functions. The biodiversity submodels included impervious surface cover, all five landscape mediators and local flowering plant richness as predictors, with bare soil cover additionally included for bees. Direct, mediator-specific indirect and total associations with impervious cover were estimated from the joint posterior distributions.

To account for temporal variation in biodiversity, the biodiversity submodels included GPs over DOY. We further allowed the coefficients of impervious surface cover, the five landscape mediators and local habitat predictors to vary smoothly with DOY using predictor-specific GP terms. This varying-coefficient approach enabled us to estimate how the magnitude and direction of biodiversity–environment associations differed across the sampling period, beyond changes in baseline biodiversity. Spatial variation was accounted for using a two-dimensional GP over projected geographic coordinates, while city was included as a random intercept. Continuous predictors were standardised prior to model fitting.

#### 4.4.6 Model implementation and diagnostics

All analyses were conducted in R v4.6.1^71^. Bayesian models of biodiversity metrics and trait composition were implemented using *brms* v. 2.23.0^80^, interfaced with Stan through *CmdStan* v2.40.0^81^ and *cmdstanr* v0.9.0^82^. Community-dissimilarity SEMs were implemented directly in Stan using *cmdstanr* v0.9.0^82^. Where applicable, temporal and spatial dependencies were modelled using Gaussian processes (GPs) with Matérn covariance functions. Posterior distributions were estimated using the No-U-Turn Sampler (NUTS)^83^, with weakly informative priors specified for model parameters (Table S24). Continuous predictors were standardised to a mean of zero and a standard deviation of one.

Model convergence and diagnostics were assessed using *shinystan* v2.7.0^84,85^ and model fits were evaluated with posterior predictive checks^86^. Posterior estimates are reported as posterior medians together with the probability of direction (PD), defined as the larger proportion of posterior draws above or below zero; associations with PD ≥ 0.89 were classified as directionally supported. Credible intervals and full posterior summaries are provided in Tables S7–S21.

#### 4.4.7 Simulation-based null distributions of temporal effect dispersion

To assess whether the estimated temporal variation in biodiversity–environment associations exceeded that expected under temporally constant environmental effects, we implemented a simulation-based null-model analysis. For each of the six biodiversity models (three guilds × two biodiversity responses), we fitted a corresponding null SEM in which predictor-specific time-varying GP terms were removed, while retaining the baseline temporal GP, spatial GP, city random effects and remaining model structure. This allowed us to evaluate apparent temporal variation under models that preserved the observed sampling design but assumed constant environmental coefficients.

For each null model, we generated 100 posterior-predictive replicate datasets by drawing parameter values from the fitted posterior distribution and simulating biodiversity responses from the corresponding negative binomial distribution. Observed sampling dates, site coordinates, city identities and environmental predictors were held fixed. Each simulated dataset was subsequently refitted using the original full SEM, including the predictor-specific time-varying coefficients, with the same model specification, priors and sampler settings as those used for the observed data.

For each environmental predictor, posterior coefficient trajectories were evaluated across 100 evenly spaced day-of-year (DOY) values spanning the observed sampling period. Temporal effect dispersion was quantified as the root-mean-square deviation (RMSD) of each posterior coefficient trajectory from its own temporal mean. RMSD was calculated separately for each posterior draw and subsequently summarised using the posterior median, thereby quantifying temporal fluctuations independently of the overall magnitude of the environmental association and retaining variability among individual posterior trajectories.

To assess the magnitude of observed temporal dispersion relative to that expected under constant environmental effects, we compared the observed RMSD with the distribution of RMSD values obtained from 100 null simulations, calculated using the same procedure. For each environmental association, we calculated the median (*M*_null_) and median absolute deviation (*MAD*_null_) of the simulated RMSD distribution. We then calculated a MAD-standardised score:

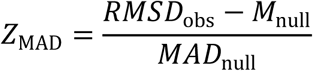

where *RMSD*_obs_ represents the observed temporal dispersion, *M*_null_ is the median RMSD across the 100 null simulations and *MAD*_null_ is the median of the absolute deviations of simulated RMSD values from their median.

We considered observed temporal dispersion to be elevated relative to the central null distribution when *Z*_MAD_ > 3, corresponding to an observed RMSD exceeding the null median by more than three unscaled MADs. This robust descriptive criterion reduces sensitivity to extreme simulated values but does not represent a calibrated statistical significance threshold. The procedure was applied to the direct and total associations of impervious surface cover, as well as to the associations of each landscape and local habitat predictor with species richness and abundance. This approach allowed us to identify environmental associations exhibiting pronounced temporal fluctuations relative to the central variability expected under the fitted constant-effect models.

## Acknowledgements.

We would like to thank Shanti Leitner, Simone Dongwa Baur, Franziska Kerl, Judy Kolster, Alexander Doll and Alexander Pape, for their valuable assistance. We are grateful to Dr. Hannes Hoffmann (BUKEA Hamburg), Maik Hausotte (AfU Leipzig), Dr. Peer Schnitter and Dr. Daniel Rolke (LAU) for providing sampling permits.

## Funding

The study was funded by the *Deutsche Forschungsgemeinschaft* (DFG, German Research Foundation) under grant number 490618597.

## Author contributions

A.Ç. and P.T. designed the study; A.Ç. carried out the research, curated the data, performed the formal analysis and drafted the manuscript; A.Ç., A.S., S.F., and L.B. collected data; P.T. reviewed and edited the manuscript. P.T. acquired funding and administered the project.

## Competing interests

The authors declare no competing interests.

## Notes

### Competing Interest Statement

The authors have declared no competing interest.

## References

1. Levin, S. A. The Problem of Pattern and Scale in Ecology: The Robert H. MacArthur Award Lecture. Ecology 73, 1943–1967 (1992).

2. Wiens, J. A. & Milne, B. T. Scaling of ‘landscapes’ in landscape ecology, or, landscape ecology from a beetle’s perspective. Landscape Ecol 3, 87–96 (1989).

3. Fahrig, L. et al. Functional landscape heterogeneity and animal biodiversity in agricultural landscapes. Ecology Letters 14, 101–112 (2011).

4. Tscharntke, T. et al. Landscape moderation of biodiversity patterns and processes - eight hypotheses. Biol Rev Camb Philos Soc 87, 661–685 (2012).

5. Stein, A., Gerstner, K. & Kreft, H. Environmental heterogeneity as a universal driver of species richness across taxa, biomes and spatial scales. Ecol Lett 17, 866–880 (2014).

6. Gent, J., van Bodegom, P. M. & Si, Y. A conceptual framework for the temporal dynamics of spatial environmental heterogeneity–biodiversity relationships. Front. Ecol. Evol. 14, (2026).

7. Ryo, M., Aguilar-Trigueros, C. A., Pinek, L., Muller, L. A. H. & Rillig, M. C. Basic Principles of Temporal Dynamics. Trends in Ecology & Evolution 34, 723–733 (2019).

8. Park, J. S. & Post, E. Seasonal timing on a cyclical Earth: Towards a theoretical framework for the evolution of phenology. PLOS Biology 20, e3001952 (2022).

9. Theodorou, P. The effects of urbanisation on ecological interactions. Current opinion in insect science 52, 100922 (2022).

10. Magnuson, J. J. Long-Term Ecological Research and the Invisible Present. BioScience 40, 495–501 (1990).

11. Magurran, A. E., Dornelas, M., Moyes, F. & Henderson, P. A. Temporal β diversity—A macroecological perspective. Global Ecology and Biogeography 28, 1949–1960 (2019).

12. Sutherland, W. J. et al. Identification of 100 fundamental ecological questions. Journal of Ecology 101, 58–67 (2013).

13. Geppert, C. et al. Temperature and not landscape composition shapes wild bee communities in an urban environment. Insect Conservation and Diversity 16, 65–76 (2023).

14. Kammerer, M., Iverson, A. L., Li, K., Tooker, J. F. & Grozinger, C. M. Seasonal bee communities vary in their responses to resources at local and landscape scales: implication for land managers. Landsc Ecol 39, 97 (2024).

15. Theodorou, P. et al. Urban areas as hotspots for bees and pollination but not a panacea for all insects. Nat Commun 11, 576 (2020).

16. Escobedo-Kenefic, N. et al. Disentangling the effects of local resources, landscape heterogeneity and climatic seasonality on bee diversity and plant-pollinator networks in tropical highlands. Oecologia 194, 333–344 (2020).

17. Papanikolaou, A. D., Kühn, I., Frenzel, M. & Schweiger, O. Semi-natural habitats mitigate the effects of temperature rise on wild bees. Journal of Applied Ecology 54, 527–536 (2017).

18. Grimm, N. B. et al. Global change and the ecology of cities. Science 319, 756–760 (2008).

19. Huang, K., Li, X., Liu, X. & Seto, K. C. Projecting global urban land expansion and heat island intensification through 2050. Environ. Res. Lett. 14, 114037 (2019).

20. Baldock, K. C. R. et al. Where is the UK’s pollinator biodiversity? The importance of urban areas for flower-visiting insects. Proc. R. Soc. Lond. B 282, 20142849 (2015).

21. Banaszak-Cibicka, W. & Żmihorski, M. Wild bees along an urban gradient: winners and losers. J Insect Conserv 16, 331–343 (2012).

22. Liang, H., He, Y.-D., Theodorou, P. & Yang, C.-F. The effects of urbanization on pollinators and pollination: A meta-analysis. Ecol Lett 26, 1629–1642 (2023).

23. Rivkin, L. R. et al. A roadmap for urban evolutionary ecology. Evolutionary applications 12, 384–398 (2019).

24. Leong, M., Ponisio, L. C., Kremen, C., Thorp, R. W. & Roderick, G. K. Temporal dynamics influenced by global change: bee community phenology in urban, agricultural, and natural landscapes. Global Change Biology 22, 1046–1053 (2016).

25. Neff, F. et al. Moth communities are shaped by season, weather, elevation, and landscape composition. Insect Conservation and Diversity 18, 670–680 (2025).

26. Osorio-Canadas, S., Arnan, X., Bassols, E., Vicens, N. & Bosch, J. Seasonal dynamics in a cavity-nesting bee-wasp community: Shifts in composition, functional diversity and host-parasitoid network structure. PLOS ONE 13, e0205854 (2018).

27. Westrich, P. Die Wildbienen Deutschlands. (Eugen Ulmer KG, Stuttgart, 2018).

28. O’Neill, K. M. Solitary Wasps: Behavior and Natural History. (Cornell University Press, Ithaca, NY, 2001). doi:10.7591/9781501737367.

29. Spradbery, J. P. Wasps: An Account of the Biology and Natural History of Solitary and Social Wasps. (University of Washington Press, Seattle, 1973).

30. Rotheray, G. E. & Gilbert, F. The Natural History of Hoverflies. (Forrest Text, Cardigan, 2011).

31. Balfour, N. J., Ollerton, J., Castellanos, M. C. & Ratnieks, F. L. W. British phenological records indicate high diversity and extinction rates among late-summer-flying pollinators. Biological Conservation 222, 278–283 (2018).

32. Wenzel, A., Grass, I., Belavadi, V. V. & Tscharntke, T. How urbanization is driving pollinator diversity and pollination – A systematic review. Biological Conservation 241, 108321 (2020).

33. Harris, C., Balfour, N. J. & Ratnieks, F. L. W. Seasonal variation in the general availability of floral resources for pollinators in northwest Europe: A review of the data. Biological Conservation 298, 110774 (2024).

34. Steffan-Dewenter, I. Landscape context affects trap-nesting bees, wasps, and their natural enemies. Ecological Entomology 27, 631–637 (2002).

35. Djellab, S., Mebarkia, N., Neffar, S. & Chenchouni, H. Diversity and phenology of hoverflies (Diptera: Syrphidae) in pine forests (*Pinus halepensis* Miller) of Algeria. Journal of Asia-Pacific Entomology 22, 766–777 (2019).

36. Herrera, C. M., Núñez, A., Aguado, L. O. & Alonso, C. Seasonality of pollinators in montane habitats: Cool-blooded bees for early-blooming plants. Ecological Monographs 93, e1570 (2023).

37. Ulyshen, M. D., Robertson, K., Horn, S. & Dixon, C. Characterization of the bee community and pollination network in a southeastern U.S. pine savanna. Front. Ecol. Evol. 12, (2024).

38. Ferrari, A. & Polidori, C. How city traits affect taxonomic and functional diversity of urban wild bee communities: insights from a worldwide analysis. Apidologie 53, 46 (2022).

39. Geslin, B., Gauzens, B., Thébault, E. & Dajoz, I. Plant Pollinator Networks along a Gradient of Urbanisation. PLOS ONE 8, e63421 (2013).

40. Potts, S. G., Vulliamy, B., Dafni, A., Ne’eman, G. & Willmer, P. Linking Bees and Flowers: How Do Floral Communities Structure Pollinator Communities? Ecology 84, 2628–2642 (2003).

41. Theodorou, P. et al. Urban fragmentation leads to lower floral diversity, with knock-on impacts on bee biodiversity. Sci Rep 10, 21756 (2020).

42. Villalta, I., Bouget, C., Lopez-Vaamonde, C. & Baude, M. Phylogenetic, functional and taxonomic responses of wild bee communities along urbanisation gradients. Science of The Total Environment 832, 154926 (2022).

43. McGill, B. J., Enquist, B. J., Weiher, E. & Westoby, M. Rebuilding community ecology from functional traits. Trends in Ecology & Evolution 21, 178–185 (2006).

44. Harrison, T. & Winfree, R. Urban drivers of plant-pollinator interactions. Functional Ecology 29, 879–888 (2015).

45. Kennedy, C. M. et al. A global quantitative synthesis of local and landscape effects on wild bee pollinators in agroecosystems. Ecology Letters 16, 584–599 (2013).

46. Gérard, M. et al. Experimental elevated temperature affects bumblebee foraging and flight speed. Proc Biol Sci 291, 20241598 (2024).

47. Kovac, H., Stabentheiner, A. & Brodschneider, R. What do foraging wasps optimize in a variable environment, energy investment or body temperature? J Comp Physiol A Neuroethol Sens Neural Behav Physiol 201, 1043–1052 (2015).

48. Pincebourde, S., Dillon, M. E. & Woods, H. A. Body size determines the thermal coupling between insects and plant surfaces. Functional Ecology 35, 1424–1436 (2021).

49. Stabentheiner, A. et al. Effect of climate on strategies of nest and body temperature regulation in paper wasps, Polistes biglumis and Polistes gallicus. Sci Rep 12, 3372 (2022).

50. Branquart, E. & Hemptinne, J.-L. Selectivity in the exploitation of floral resources by hoverflies (Diptera: Syrphinae). Ecography 23, 732–742 (2000).

51. Lequerica Tamara, M. E., Latty, T., Threlfall, C. G., Young, A. & Hochuli, D. F. Responses of hover fly diversity and abundance to urbanisation and local attributes of urban greenspaces. Basic and Applied Ecology 70, 12–26 (2023).

52. Tew, N. E., Baldock, K. C. R., Vaughan, I. P., Bird, S. & Memmott, J. Turnover in floral composition explains species diversity and temporal stability in the nectar supply of urban residential gardens. Journal of Applied Ecology 59, 801–811 (2022).

53. Vrdoljak, S. M. & Samways, M. J. Optimising coloured pan traps to survey flower visiting insects. J Insect Conserv 16, 345–354 (2012).

54. Westphal, C. et al. MEASURING BEE DIVERSITY IN DIFFERENT EUROPEAN HABITATS AND BIOGEOGRAPHICAL REGIONS. Ecological Monographs 78, 653–671 (2008).

55. Amiet, F., Herrmann, M., Müller, A. & Neumeyer, R. Apidae. 3: Halictus, Lasioglossum. (Centre suisse de cartographie de la faune : Schweizerische Entomologische Gesellschaft, Neuchâtel, 2001).

56. Amiet, F., Herrmann, M., Müller, A. & Neumeyer, R. Apidae. 4: Anthidium, Chelostoma, Coelioxys, Dioxys, Heriades, Lithurgus, Megachile, Osmia, Stelis. (Schweizerische Entomologische Gesellschaft, Neuchâtel, 2004).

57. Amiet, F., Herrmann, M., Müller, A. & Neumeyer, R. *Apidae. 5: Ammobates, Ammobatoides, Anthophora, Biastes, Ceratina, Dasypoda, Epeoloides, Epeolus, Eucera, Macropis, Melecta, Melitta, Nomada, Pasites, Tetralonia, Thyreus, Xylocopa*. (Schweizerische Entomologische Gesellschaft, Neuchâtel, 2007).

58. Amiet, F., Müller, A. & Neumeyer, R. Apidae. 2: Colletes, Dufourea, Hylaeus, Nomia, Nomioides, Rhophitoides, Rophites, Sphecodes, Systropha. (Centre suisse de cartographie de la faune : Schweizerische Entomologische Gesellschaft, Neuchâtel, 1999).

59. Amiet, F., Herrmann, M., Müller, A. & Neumeyer, R. *Apidae. 6: Andrena, Melitturga, Panurginus, Panurgus*. (Centre suisse de cartographie de la faune (CSCF/SZKF) : Schweizer Entomologische Gesellschaft (SEG/SES), Neuchâtel, 2010).

60. Amiet, F., Müller, A. & Praz, C. *Apidae. 1: Allgemeiner Teil, Gattungen, Apis, Bombus = Partie générale, genres, Apis, Bombus*. (info fauna Centre suisse de cartographie de la faune, Neuchâtel, 2017).

61. Veen, M. P. van. *Hoverflies of Northwest Europe: Identification Keys to the Syrphidae*. (Koninklijke Nederlandse Natuurhistorische Vereniging, Stichting Uitgeverij, Boston, 2010).

62. Wilmer, P. Bees, Ants and Wasps: A Key to Genera of the British Aculeates. (Mad River Pr Inc, Place of publication not identified, 1985).

63. Ratnasingham, S. & Hebert, P. D. N. bold: The Barcode of Life Data System (http://www.barcodinglife.org). Molecular Ecology Notes 7, 355–364 (2007).

64. Steckel, J. et al. Landscape composition and configuration differently affect trap-nesting bees, wasps and their antagonists. Biological Conservation 172, 56–64 (2014).

65. Potts, S. G. et al. Role of nesting resources in organising diverse bee communities in a Mediterranean landscape. Ecological Entomology 30, 78–85 (2005).

66. Hart, A. G. et al. Assessing the accuracy of free automated plant identification applications. People and Nature 5, 929–937 (2023).

67. European Environment Agency. CORINE Land Cover 2018 (vector), Europe, 6-yearly-version 2020_20u1, May 2020. European Environment Agency 10.2909/71C95A07-E296-44FC-B22B-415F42ACFDF0 (2019).

68. Gorelick, N. et al. Google Earth Engine: Planetary-scale geospatial analysis for everyone. Remote Sensing of Environment 202, 18–27 (2017).

69. Greenleaf, S. S., Williams, N. M., Winfree, R. & Kremen, C. Bee foraging ranges and their relationship to body size. Oecologia 153, 589–596 (2007).

70. Zurbuchen, A. et al. Maximum foraging ranges in solitary bees: only few individuals have the capability to cover long foraging distances. Biological Conservation 143, 669–676 (2010).

71. R Core Team. R: A language and environment for statistical computing. R Foundation for Statistical Computing (2026).

72. Aybar, C., et al. rgee: R Bindings for Calling the ‘Earth Engine’ API. (2025).

73. Baston, D., ISciences & LLC. exactextractr: Fast Extraction from Raster Datasets using Polygons. (2025).

74. Hijmans, R. J., et al. terra: Spatial Data Analysis. (2026).

75. Oksanen, J. et al. vegan: Community Ecology Package. (2026).

76. Pebesma, E., et al. sf: Simple Features for R. (2026).

77. Hsieh, T. C., Ma, K. H. & Chao, A. iNEXT: Interpolation and Extrapolation for Species Diversity. (2025).

78. Gelman, A., Hill, J. & Yajima, M. Why We (Usually) Don’t Have to Worry About Multiple Comparisons. Journal of Research on Educational Effectiveness 5, 189–211 (2012).

79. Kubinec, R. Ordered Beta Regression: A Parsimonious, Well-Fitting Model for Continuous Data with Lower and Upper Bounds. Political Analysis 31, 519–536 (2023).

80. Bürkner, P.-C., et al. brms: Bayesian Regression Models using ‘Stan’. (2025).

81. Stan Development Team. Stan Reference Manual. (2026).

82. Gabry, J., Češnovar, R., Johnson, A. & Bronder, S. cmdstanr: R Interface to ‘CmdStan’. (2025).

83. Hoffman, M. D. & Gelman, A. The No-U-Turn sampler: adaptively setting path lengths in Hamiltonian Monte Carlo. Journal of Machine Learning Research 15, 1593–1623 (2014).

84. Gabry, J., et al. shinystan: Interactive Visual and Numerical Diagnostics and Posterior Analysis for Bayesian Models. (2025).

85. Gelman, A., Hwang, J. & Vehtari, A. Understanding predictive information criteria for Bayesian models. Stat Comput 24, 997–1016 (2014).

86. Gelman, A. et al. Bayesian Workflow. (CRC Press, Boca Raton, FL ; Abingdon, Oxon, 2026).

