## Supplementary Material for "Temporal restructuring reshapes biodiversity–environment relationships in insects across cities"

Atilla Çelikgil, General Zoology, Institute of Biology, Martin-Luther-University Halle-Wittenberg, Hoher Weg 8, 06120 Halle (Saale), Germany, E-mail: [atillacelikgil@gmail.com](mailto:atillacelikgil@gmail.com)

**Supporting Information, Methods 1.** Detailed protocol for species identification using COI barcoding.

DNA was extracted from individual specimens for species identification using mitochondrial cytochrome oxidase I (COI) barcoding. A ~650 bp region of the mitochondrial cytochrome-c oxidase subunit-I gene was amplified with the primers LCO-1490 and HCO-2198^1^. PCR reactions were carried out in 10 µL volumes consisting of 1 x PCR buffer containing 1.5 mM MgCl_2_ (Promega, Madison, WI, USA), 200 µM of each dNTP, 0.4 µM of each primer, 1.5 U Taq-polymerase (Promega) and 2 µL of template DNA (ca. 25-50 ng). PCRs were performed with a thermocycler (Biometra, Göttingen, Germany) under the following thermal regime: 3 min at 94°C, followed by 35 cycles of 30 s at 94°C, 45 s of annealing at 50°C and 1 min at 72°C for elongation and a final elongation step at 72°C for 8 min. PCR products were purified using an ExoSAP-IT PCR product cleanup kit (Affymetrix, Santa Clara, CA, USA) and Sanger sequenced using the LCO-1490 primer. Sequences were trimmed and quality-checked in Geneious v. 7.1.9 (https://www.geneious.com) and species were identified using NCBI GenBank and BOLD, with a ≥98% identity threshold^2,3^.

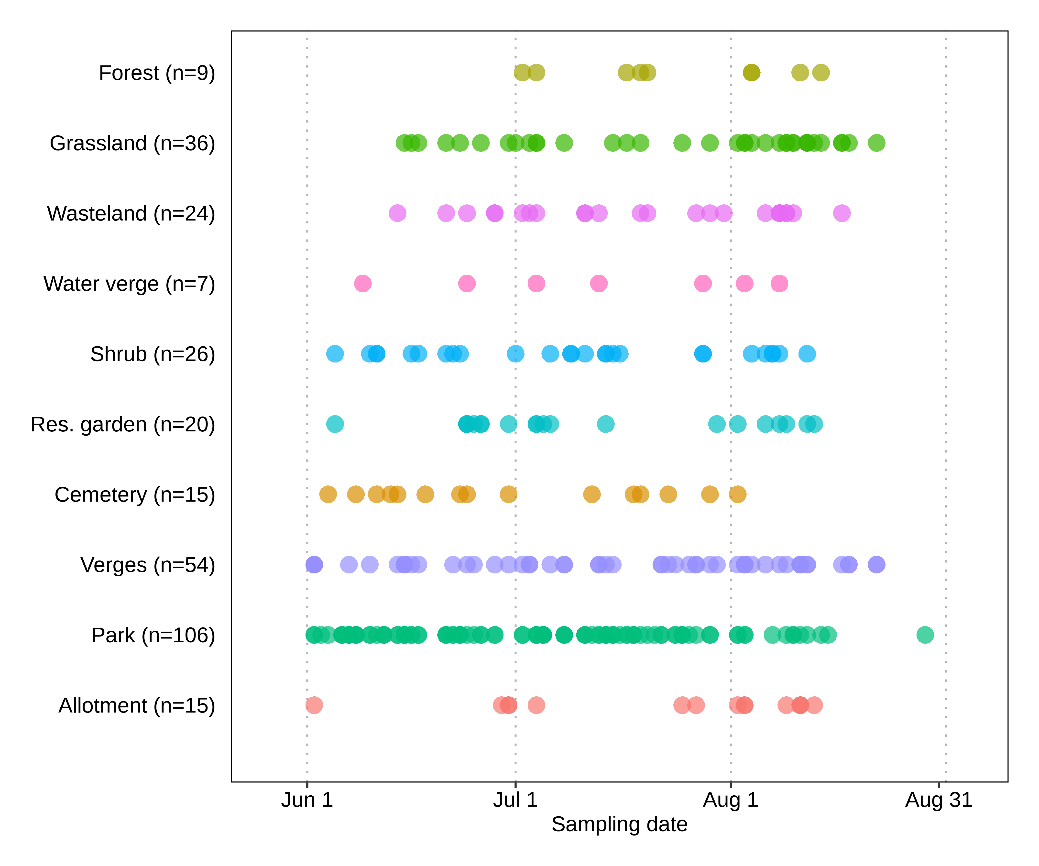

**Fig. S1.** Distribution of sampling dates among urban land-use types. Each point represents a pan-trap sampling event at an individual site. The figure illustrates the temporal coverage of the land-use categories during the sampling period.

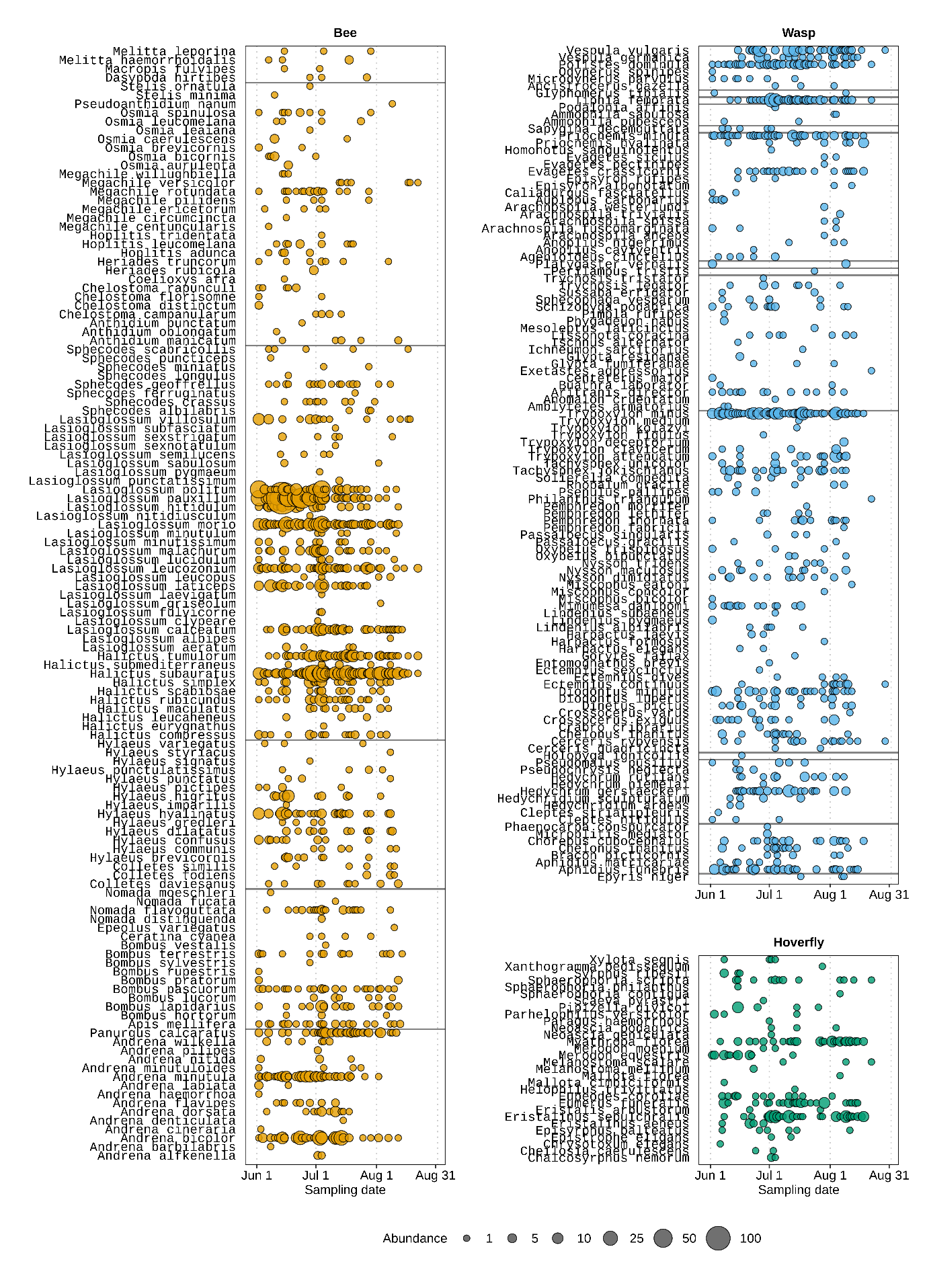

**Fig. S2.** Temporal occurrence and abundance of bee, wasp and hoverfly species. Each point represents the occurrence of a species at a sampling site, with point size proportional to the number of individuals recorded. Species are grouped by insect guild and arranged along the y-axis; sampling date (day of year) is shown along the x-axis. The plot illustrates variation in species occurrence and relative abundance across the sampling period.

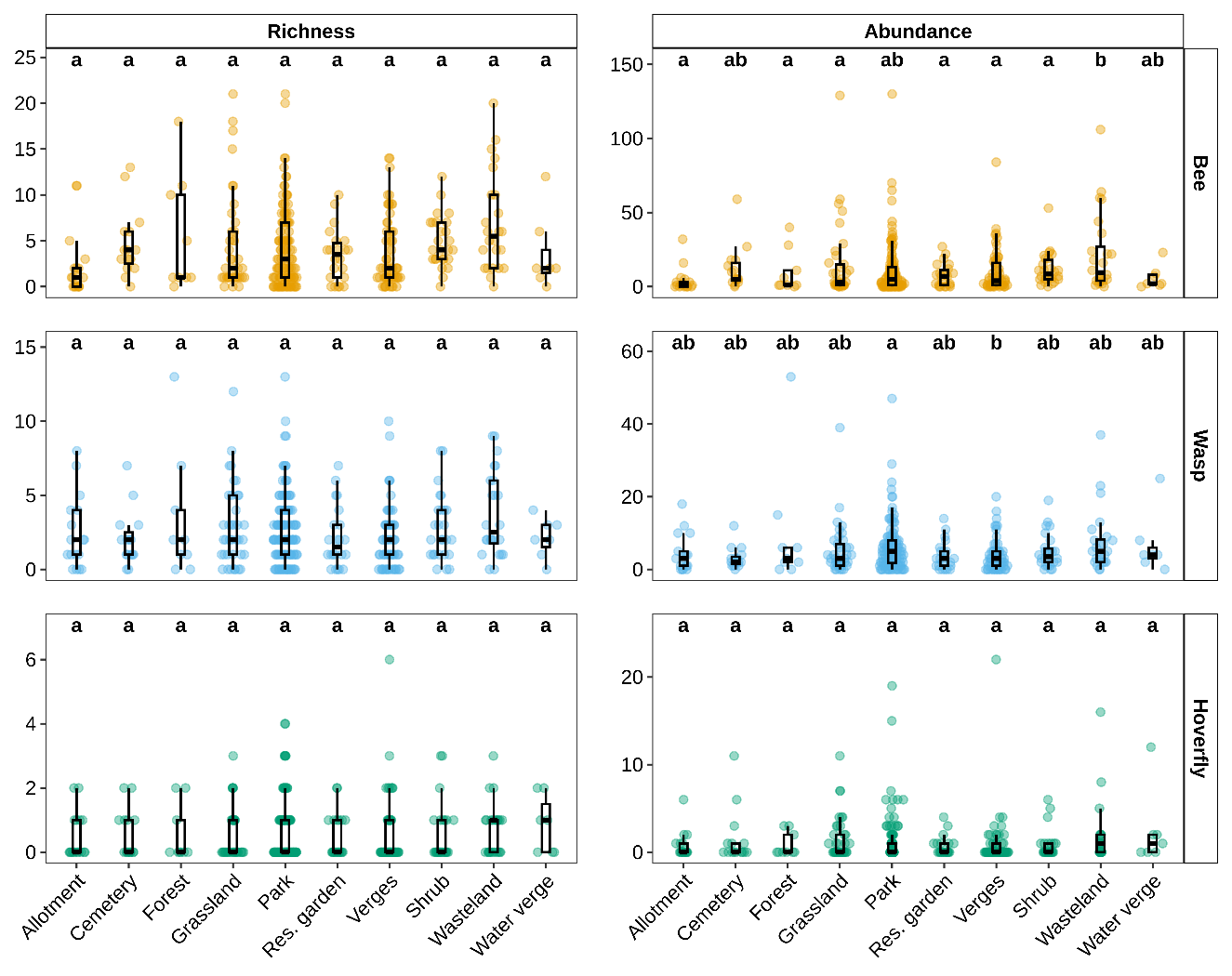

**Fig. S3.** Observed species richness and abundance across urban land-use types for bees, wasps and hoverflies. Rows correspond to insect guilds, and columns show species richness (left) and abundance (right). Points indicate site-level observations; boxes show the median and interquartile range, with whiskers extending to the plotted extremes. Letters summarise pairwise contrasts from Bayesian hierarchical models: categories sharing a letter have contrasts whose 89% credible intervals include zero.

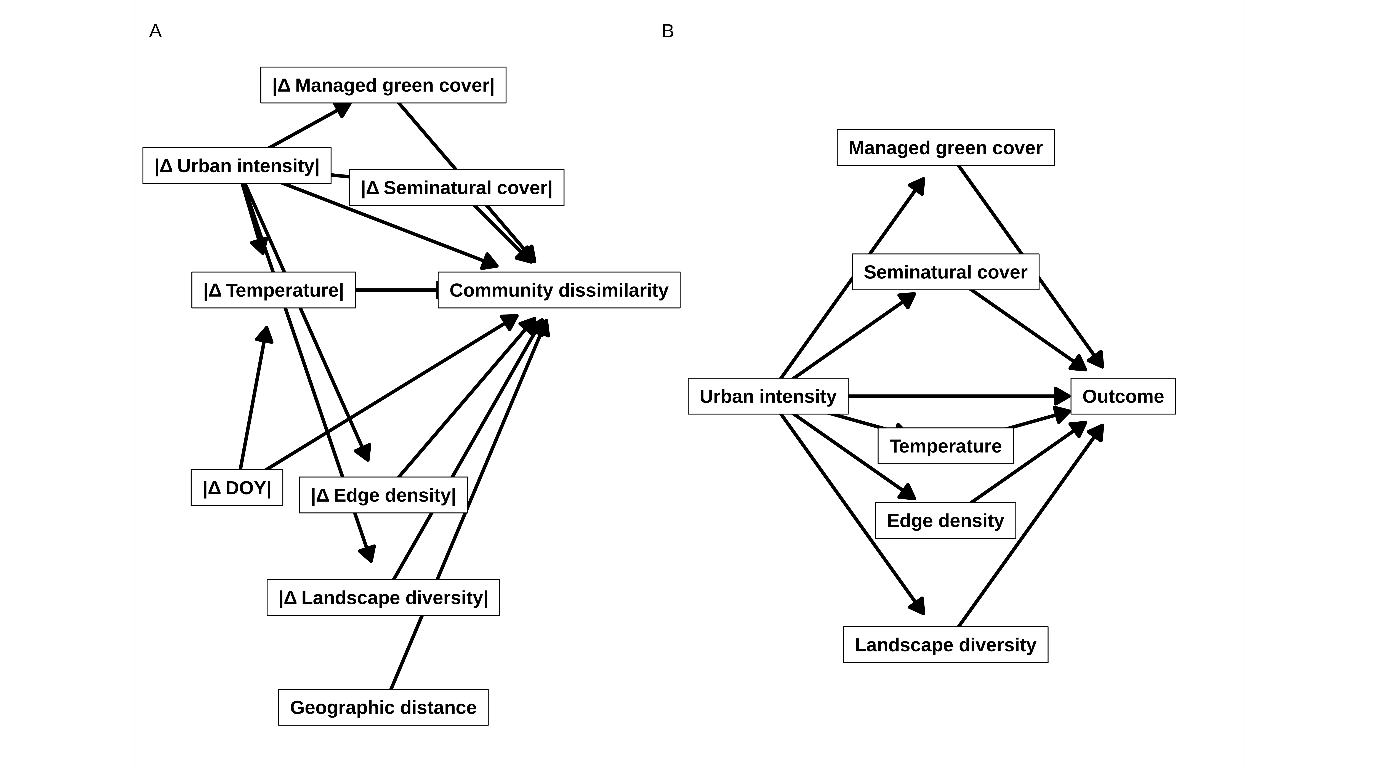

**Fig. S4.** A-priori Directed Acyclic Graphs (DAGs) specifying hypothesised relationships between urban intensity and insect biodiversity. (A) Community-composition DAG showing hypothesised direct associations between differences in urban intensity (absolute differences in impervious surface cover) and community dissimilarity, as well as indirect pathways through differences in managed green cover, seminatural cover, land surface temperature, landscape diversity and edge density. Geographic distance is included to account for spatial separation between sites. (B) Biodiversity DAG showing hypothesised direct associations between urban intensity and richness or abundance, alongside indirect associations through the same five landscape mediators. Arrows indicate pathways specified before model fitting, not necessarily associations supported by the data.

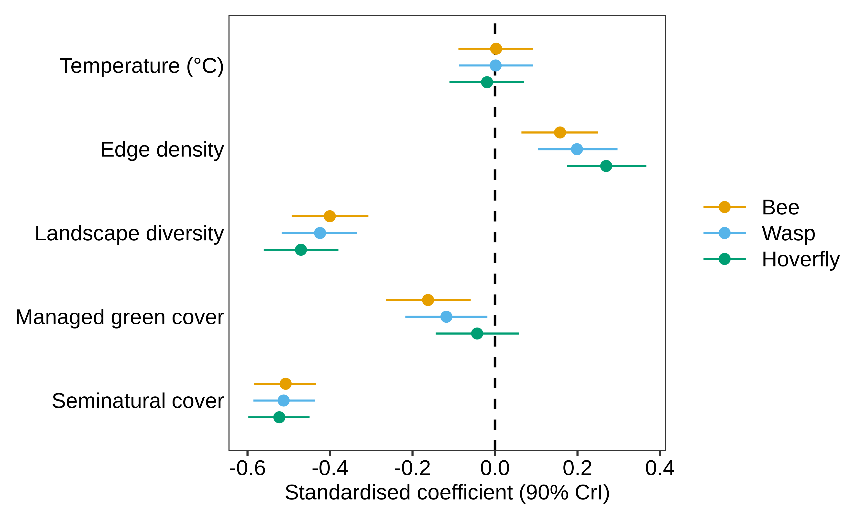

**Fig. S5.** Associations between urban intensity and landscape mediators in the Bayesian structural equation models. Points show posterior median standardised regression coefficients for the mediator (a) paths, with horizontal bars indicating 90% credible intervals. Urban intensity is represented by impervious surface cover. Negative coefficients indicate lower mediator values with increasing impervious cover; positive coefficients indicate higher values. The vertical reference line denotes zero association.

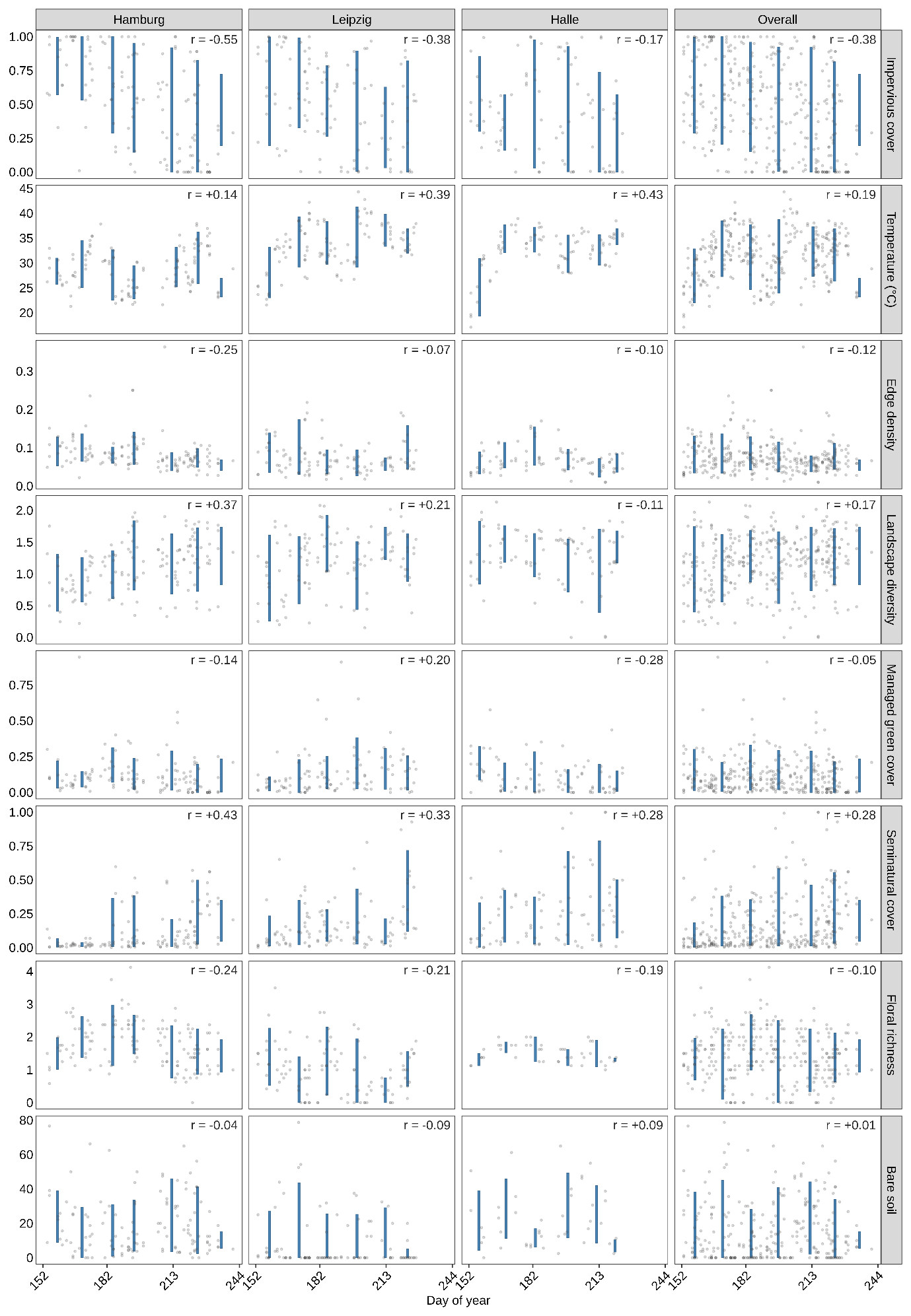

**Fig. S6.** Representation of landscape predictors across sampling dates within each city. Rows show environmental predictors, and columns show Hamburg, Leipzig, Halle and all cities combined (‘Overall’). Grey points represent individual sampling sites. Blue intervals span the 10th–90th percentiles of predictor values within successive two-week day-of-year (DOY) windows and are centred on the corresponding window means. Insets report Pearson's correlation coefficient (r) between DOY and each predictor. Land-cover predictors were fixed for each site, whereas land surface temperature was calculated for the sampling date and preceding four days. Because each site was sampled once, the panels show the range of environmental conditions represented across sampling dates rather than within-site seasonal trajectories. Landscape variables are shown for 500 m buffers.

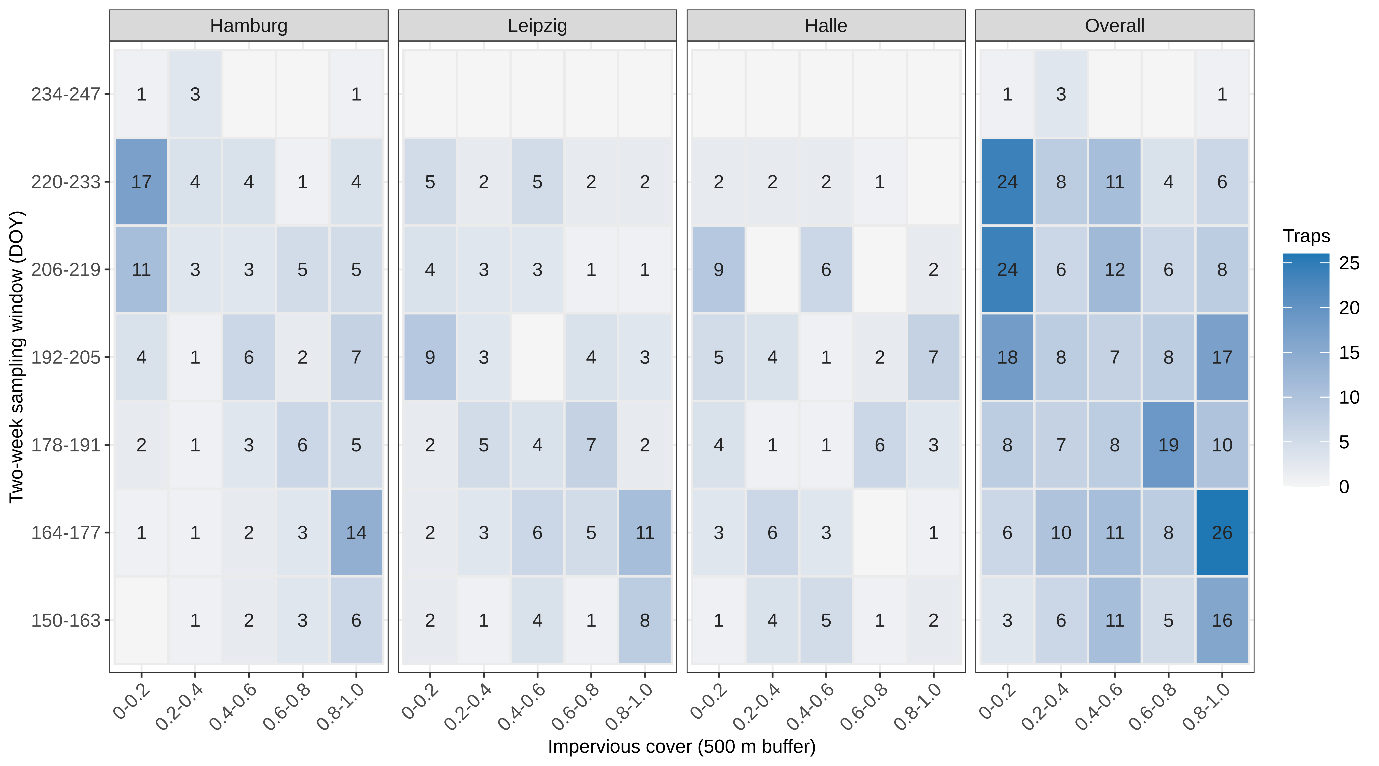

**Fig. S7.** Distribution of sampled sites across urban intensity and sampling date. Heatmaps show the number of sites within each combination of two-week day-of-year (DOY) window (rows) and impervious surface cover class (columns), separately for Hamburg, Leipzig, Halle and all cities combined (‘Overall’). Impervious cover was calculated within a 500 m buffer. Cell colours and annotations indicate site counts; light-grey cells indicate combinations with no sampled sites.

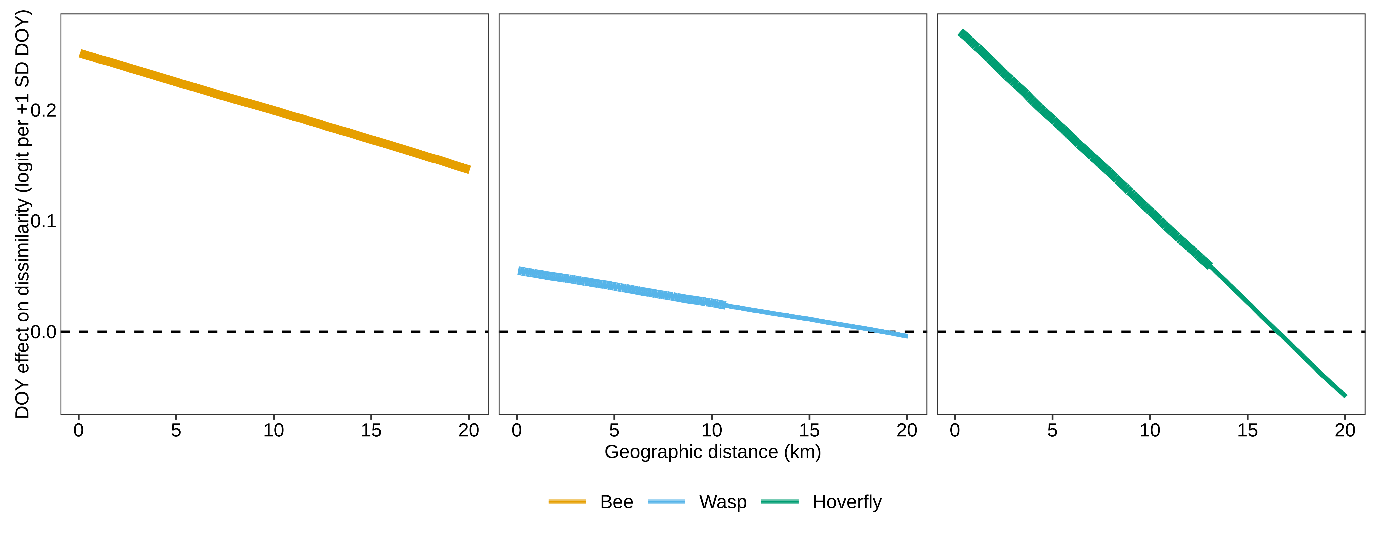

**Fig. S8.** Dependence of the association between temporal separation and community dissimilarity on geographic distance. Lines indicate posterior median conditional slopes of absolute differences in sampling day (|ΔDOY|) across the geographic distances separating pairs of sites, estimated from Bayesian community structural equation models including a geographic distance × temporal separation interaction. Separate panels show bees, wasps and hoverflies. Geographic distance is displayed in kilometres after back-transformation from guild-specific standardised values. The dashed horizontal line denotes zero association. Thicker line segments indicate posterior probability of direction (PD) ≥ 0.89; thinner segments indicate less strongly supported associations.

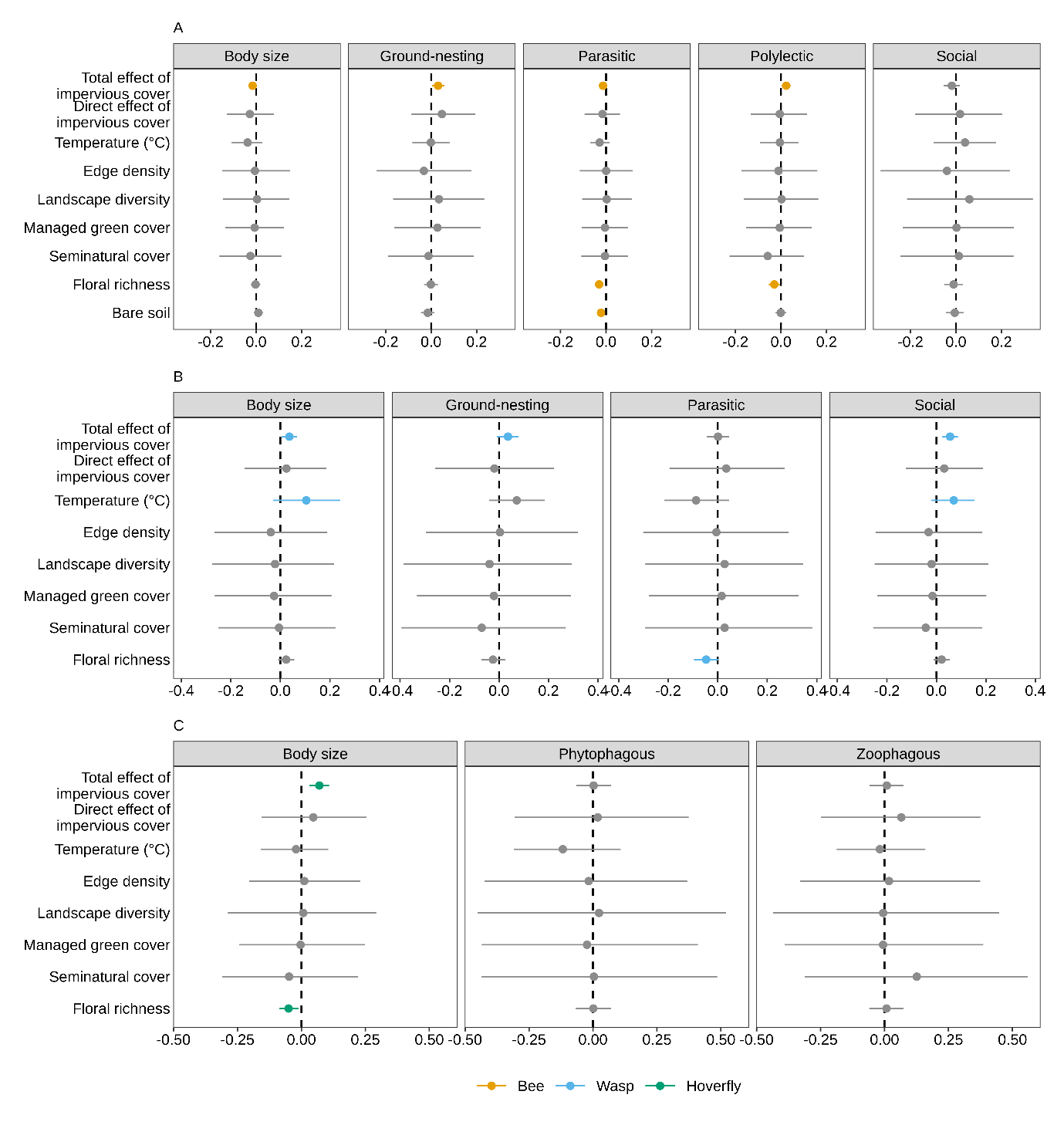
 **Fig. S9.** Environmental associations with community-weighted traits in (A) bees, (B) wasps and (C) hoverflies. Points show posterior medians of standardised coefficients from Bayesian models, and horizontal bars show 90% credible intervals. Colours distinguish the traits represented within each guild. Traits include body size, ground-nesting, polylectic diet, sociality and parasitism in bees; body size, ground-nesting, sociality and parasitism in wasps; and body size and zoophagous and phytophagous larval feeding strategies in hoverflies. Predictors include direct and total associations of impervious surface cover, land surface temperature, edge density, managed green cover, seminatural cover, landscape diversity and flowering plant richness, as well as bare soil cover for bees. Positive and negative coefficients indicate increasing and decreasing community-weighted trait values, respectively, with increasing predictor values. The dashed vertical line denotes zero association.

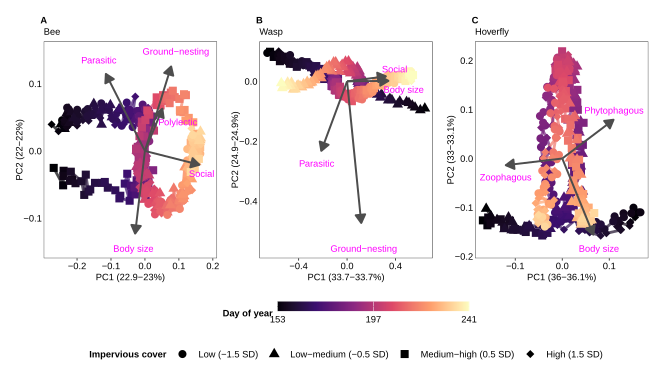

**Fig. S10.** Temporal trajectories of predicted community-weighted trait composition along the urbanisation gradient in (A) bees, (B) wasps and (C) hoverflies. Posterior-predicted community-weighted mean (CWM) trait values were projected onto the first two axes of a separate principal component analysis (PCA) for each guild. Trajectories are shown at four fixed standardised levels of impervious surface cover (−1.5, −0.5, 0.5 and 1.5 SD). Point colour indicates progression from earlier (darker) to later (lighter) sampling dates, and point shape distinguishes urban-intensity levels. Magenta arrows indicate trait loading directions. The plot shows how the positions and temporal trajectories of predicted trait composition vary with urban intensity.

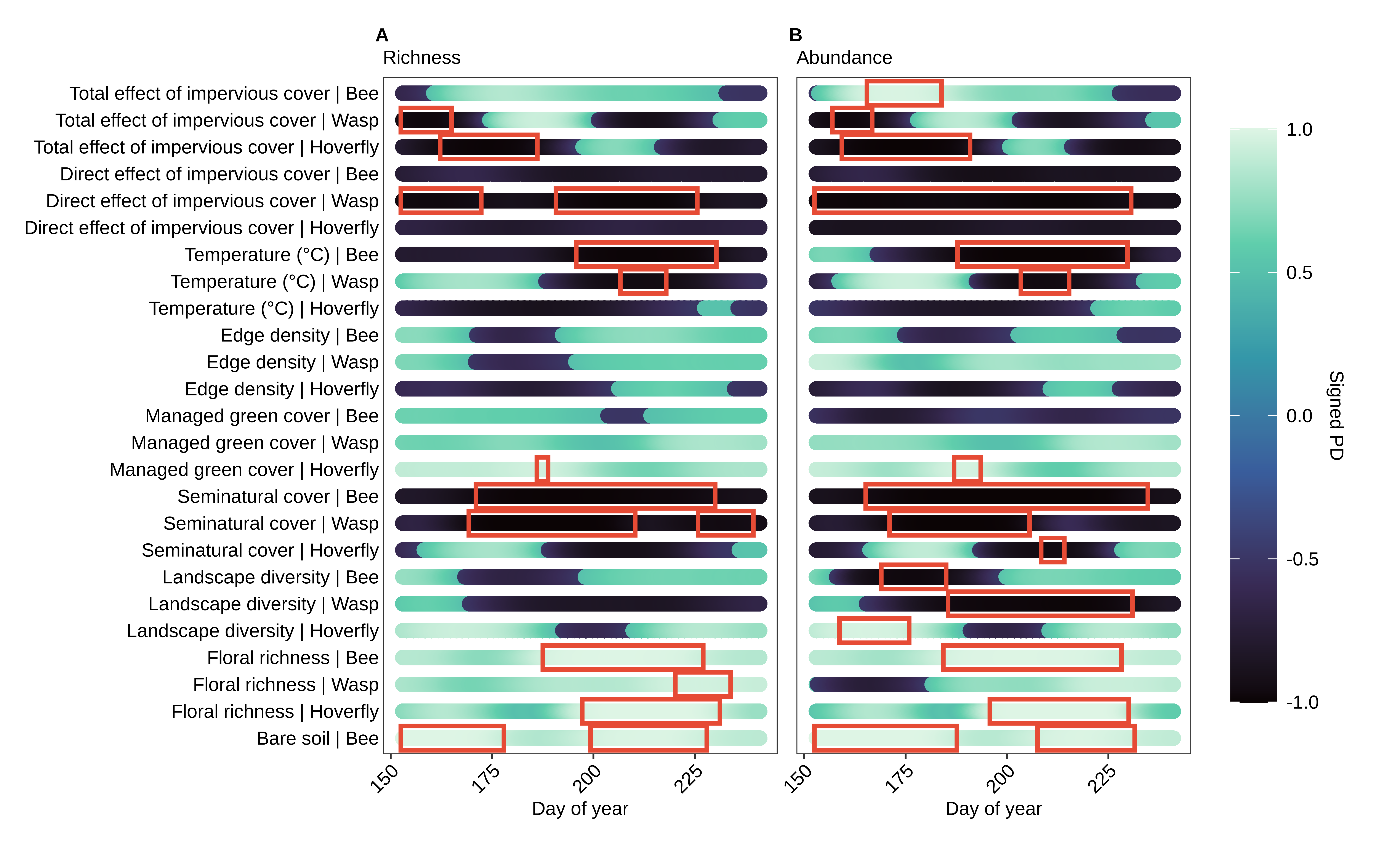

**Fig. S11.** Temporal variation in the direction and posterior support of environmental associations with (A) insect species richness and (B) abundance. Points indicate signed posterior probability of direction (PD), ranging from −1 (support for a negative association) to +1 (support for a positive association). Blue indicates positive associations, and yellow indicates negative associations. Red outlines identify sampling periods for which the absolute PD is at least 0.89. Estimates are derived from the time-varying Bayesian models.

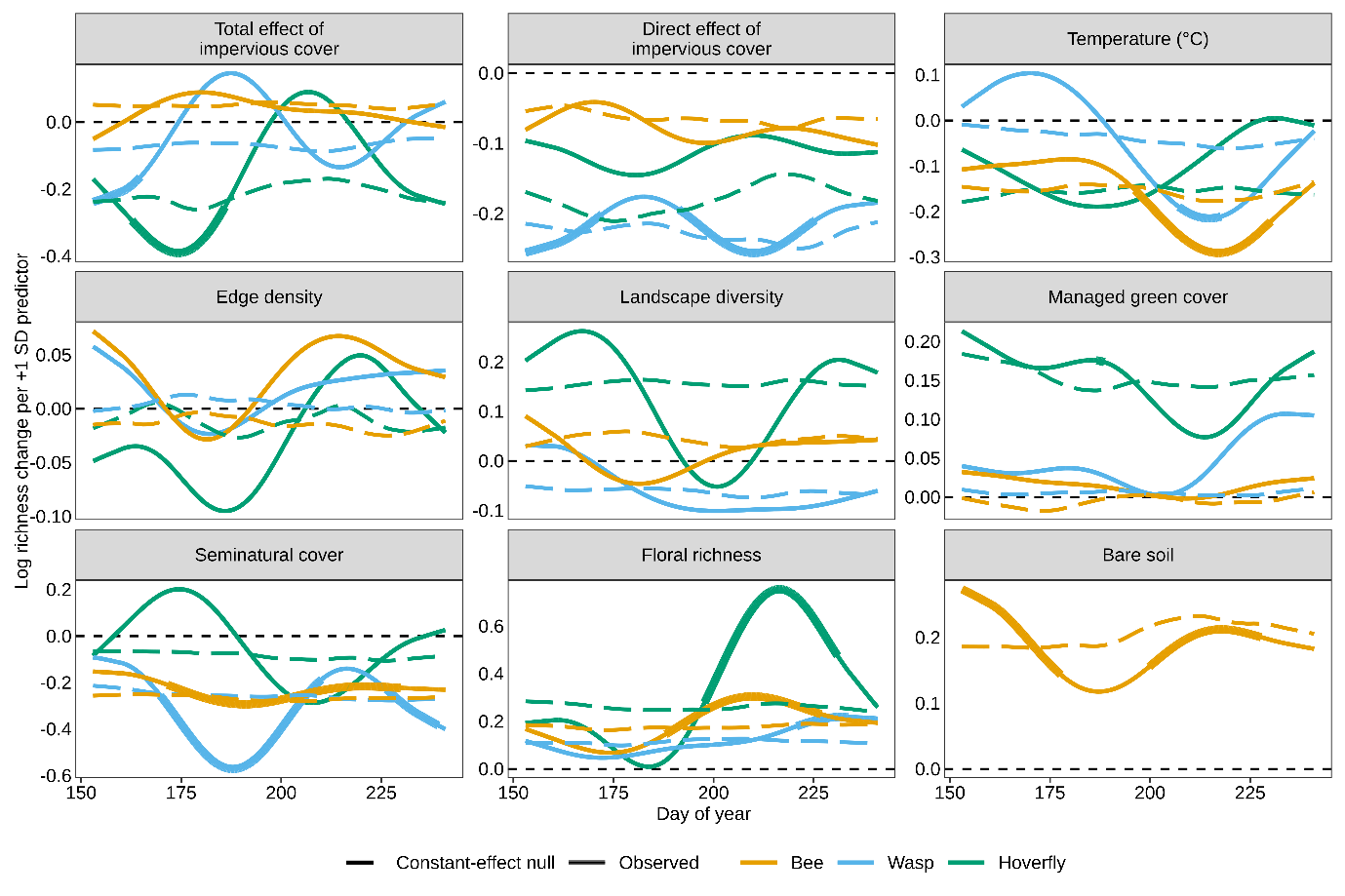

**Fig. S12.** Time-varying associations between environmental predictors and insect species richness. Solid coloured lines show posterior median coefficient trajectories estimated with Bayesian spatiotemporal models; coefficients represent changes in expected log richness per one-standard-deviation increase in a predictor, conditional on sampling day of year (DOY). Bees are shown in orange, wasps in blue and hoverflies in green. Dashed coloured curves show fitted trajectories from constant-effect simulated data refitted using the same time-varying modelling procedure, illustrating temporal variation that can arise even when the underlying predictor association is constant. The horizontal dashed reference line denotes zero association. Panels include direct and total associations of impervious surface cover and associations with landscape and local habitat predictors.

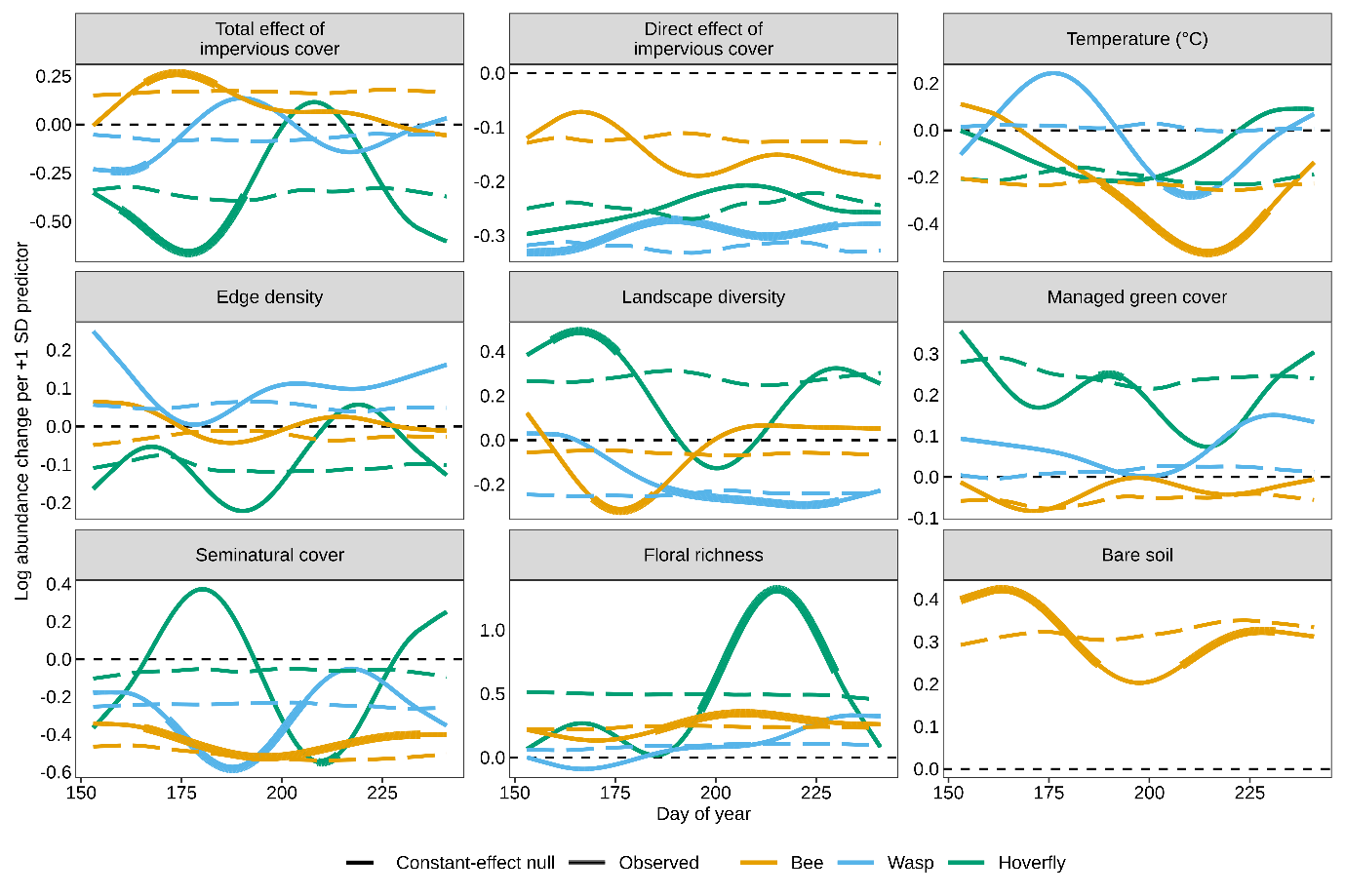

**Fig. S13.** Time-varying associations between environmental predictors and insect abundance. Solid coloured lines show posterior median coefficient trajectories estimated with Bayesian spatiotemporal models; coefficients represent changes in expected log abundance per one-standard-deviation increase in a predictor, conditional on sampling day of year (DOY). Bees are shown in orange, wasps in blue and hoverflies in green. Dashed coloured curves show fitted trajectories from constant-effect simulated data refitted using the same time-varying modelling procedure, illustrating temporal variation that can arise even when the underlying predictor association is constant. The horizontal dashed reference line denotes zero association. Panels include direct and total associations of impervious surface cover and associations with landscape and local habitat predictors.

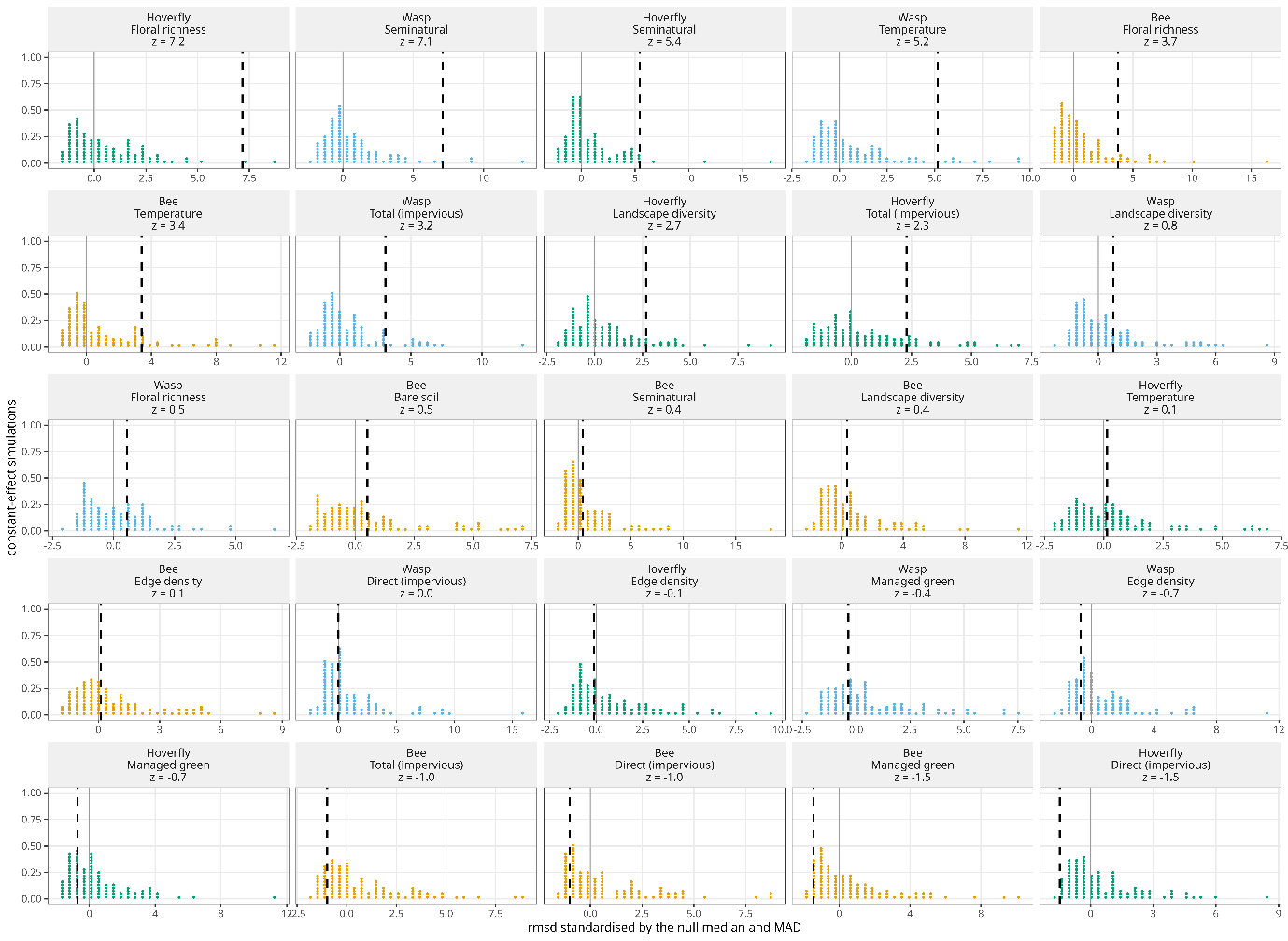

**Fig. S14.** Constant-effect null distributions of temporal coefficient dispersion for insect species richness. Each point represents the posterior-median root-mean-square deviation (RMSD) of a coefficient trajectory from its own temporal mean, calculated after simulating data under constant environmental effects and refitting the time-varying model (100 simulations per relationship). Vertical lines indicate RMSD calculated from the observed data. Colours identify bees (orange), wasps (blue) and hoverflies (green). These distributions provide the reference for evaluating observed temporal fluctuations relative to constant-effect expectations.

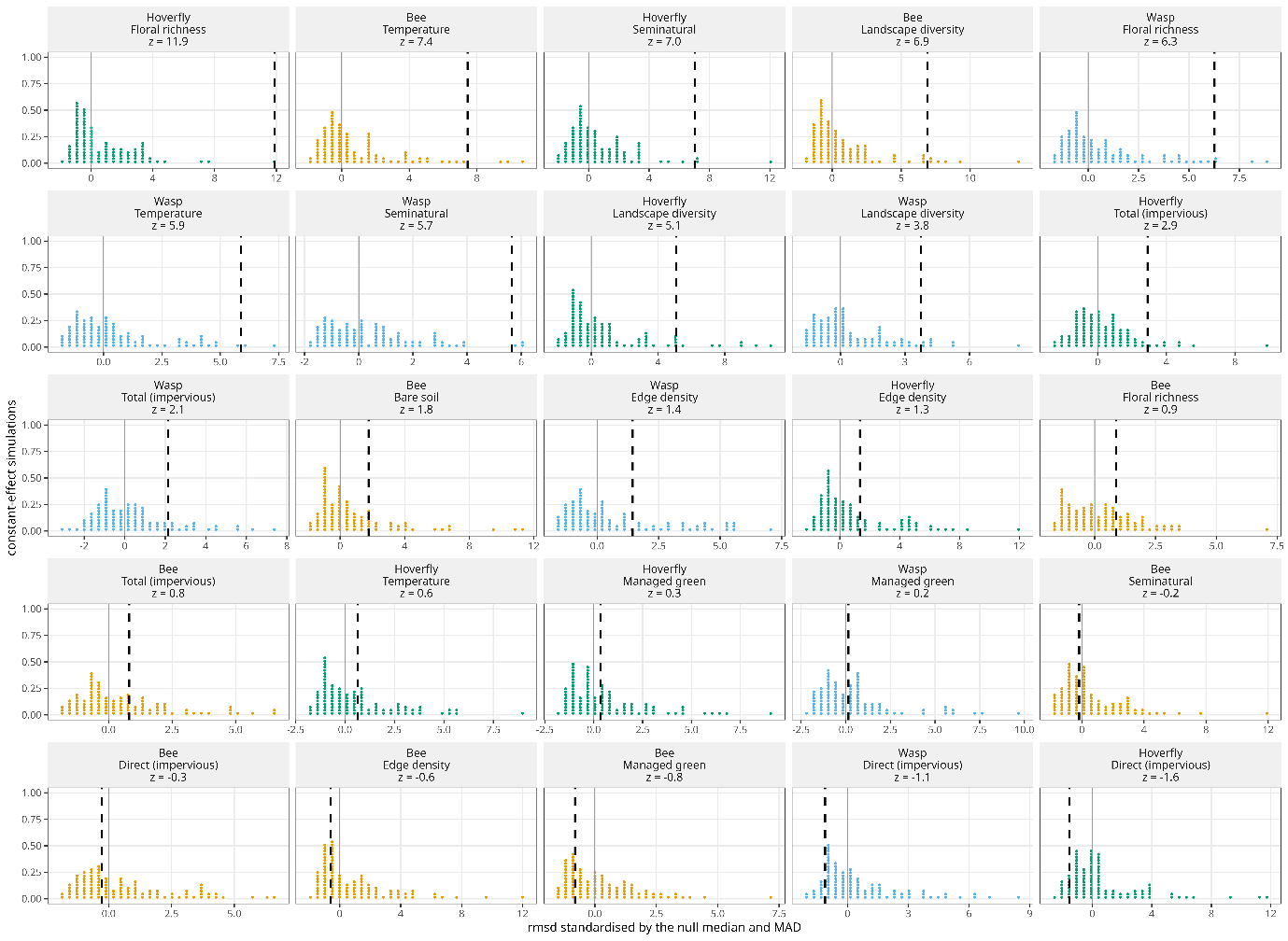

**Fig. S15.** Constant-effect null distributions of temporal coefficient dispersion for insect abundance. Each point represents the posterior-median root-mean-square deviation (RMSD) of a coefficient trajectory from its own temporal mean, calculated after simulating data under constant environmental effects and refitting the time-varying model (100 simulations per relationship). Vertical lines indicate RMSD calculated from the observed data. Colours identify bees (orange), wasps (blue) and hoverflies (green). These distributions provide the reference for evaluating observed temporal fluctuations relative to constant-effect expectations.

**Supplementary Table 1.** Bayesian hierarchical model estimates for bee species richness across urban land-use types. The table reports local resource associations, land-use-specific intercepts, pairwise land-use contrasts, and variation attributable to temporal and spatial Gaussian processes (GPs) and city-level effects, where included. Pairwise contrasts are presented as differences between land-use categories. Estimates are reported as posterior medians, posterior standard deviations (SD), 90% credible intervals (CI90), and probabilities of direction (PD). R-hat and bulk and tail effective sample sizes (ESS) are provided as convergence and sampling diagnostics.

| **Type** | **Parameter** | **Median** | **SD** | **CI90** | **PD** | **Rhat** | **Bulk ESS** | **Tail ESS** |
| --- | --- | --- | --- | --- | --- | --- | --- | --- |
| Main Effect | Intercept | 1.093 | 1.044 | [-0.633, 2.698] | 0.87 | 1.001 | 8,489 | 5,184 |
| Main Effect | Floral richness | 0.188 | 0.068 | [0.075, 0.300] | 1.00 | 1.001 | 16,594 | 6,148 |
| Main Effect | Bare soil | 0.151 | 0.057 | [0.060, 0.246] | 1.00 | 1.000 | 20,159 | 5,852 |
| LU Intercept | Allotment | -0.027 | 0.136 | [-0.315, 0.131] | 0.65 | 1.000 | 9,637 | 6,792 |
| LU Intercept | Cemetery | 0.004 | 0.130 | [-0.185, 0.245] | 0.54 | 1.000 | 14,447 | 6,718 |
| LU Intercept | Forest | -0.021 | 0.141 | [-0.322, 0.144] | 0.62 | 1.001 | 11,671 | 5,901 |
| LU Intercept | Grassland/Meadow | 0.004 | 0.112 | [-0.165, 0.206] | 0.54 | 1.000 | 13,577 | 7,406 |
| LU Intercept | Park/Recreation | 0.023 | 0.094 | [-0.099, 0.206] | 0.65 | 1.000 | 9,267 | 7,657 |
| LU Intercept | Residential garden | -0.034 | 0.128 | [-0.306, 0.108] | 0.68 | 1.001 | 8,866 | 6,856 |
| LU Intercept | Road/rail verges/parking lot | -0.008 | 0.100 | [-0.191, 0.145] | 0.56 | 1.001 | 13,464 | 7,399 |
| LU Intercept | Shrub/Heath | -0.024 | 0.118 | [-0.261, 0.121] | 0.65 | 1.000 | 11,806 | 7,225 |
| LU Intercept | Wasteland | 0.120 | 0.170 | [-0.022, 0.497] | 0.87 | 1.000 | 4,477 | 7,382 |
| LU Intercept | Water verge | 0.002 | 0.133 | [-0.209, 0.234] | 0.52 | 1.000 | 14,114 | 6,706 |
| LU Comparison | Allotment - Cemetery | -0.033 | 0.185 | [-0.425, 0.186] |  |  |  |  |
| LU Comparison | Allotment - Forest | -0.002 | 0.179 | [-0.311, 0.295] |  |  |  |  |
| LU Comparison | Allotment - Grassland/Meadow | -0.034 | 0.169 | [-0.383, 0.169] |  |  |  |  |
| LU Comparison | Allotment - Park/Recreation | -0.058 | 0.160 | [-0.395, 0.120] |  |  |  |  |
| LU Comparison | Allotment - Residential garden | 0.003 | 0.168 | [-0.271, 0.297] |  |  |  |  |
| LU Comparison | Allotment - Road/rail verges/parking lot | -0.014 | 0.157 | [-0.326, 0.197] |  |  |  |  |
| LU Comparison | Allotment - Shrub/Heath | -0.002 | 0.162 | [-0.295, 0.257] |  |  |  |  |
| LU Comparison | Allotment - Wasteland | -0.160 | 0.238 | [-0.676, 0.041] |  |  |  |  |
| LU Comparison | Allotment - Water verge | -0.027 | 0.185 | [-0.420, 0.200] |  |  |  |  |
| LU Comparison | Cemetery - Forest | 0.027 | 0.191 | [-0.198, 0.433] |  |  |  |  |
| LU Comparison | Cemetery - Grassland/Meadow | 0.001 | 0.161 | [-0.261, 0.279] |  |  |  |  |
| LU Comparison | Cemetery - Park/Recreation | -0.011 | 0.143 | [-0.266, 0.210] |  |  |  |  |
| LU Comparison | Cemetery - Residential garden | 0.039 | 0.180 | [-0.160, 0.428] |  |  |  |  |
| LU Comparison | Cemetery - Road/rail verges/parking lot | 0.015 | 0.156 | [-0.207, 0.313] |  |  |  |  |
| LU Comparison | Cemetery - Shrub/Heath | 0.029 | 0.172 | [-0.185, 0.375] |  |  |  |  |
| LU Comparison | Cemetery - Wasteland | -0.096 | 0.196 | [-0.532, 0.088] |  |  |  |  |
| LU Comparison | Cemetery - Water verge | 0.003 | 0.181 | [-0.284, 0.321] |  |  |  |  |
| LU Comparison | Forest - Grassland/Meadow | -0.029 | 0.175 | [-0.386, 0.182] |  |  |  |  |
| LU Comparison | Forest - Park/Recreation | -0.050 | 0.167 | [-0.409, 0.133] |  |  |  |  |
| LU Comparison | Forest - Residential garden | 0.006 | 0.173 | [-0.272, 0.302] |  |  |  |  |
| LU Comparison | Forest - Road/rail verges/parking lot | -0.011 | 0.162 | [-0.326, 0.214] |  |  |  |  |
| LU Comparison | Forest - Shrub/Heath | 0.001 | 0.165 | [-0.282, 0.268] |  |  |  |  |
| LU Comparison | Forest - Wasteland | -0.145 | 0.239 | [-0.690, 0.049] |  |  |  |  |
| LU Comparison | Forest - Water verge | -0.023 | 0.187 | [-0.397, 0.212] |  |  |  |  |
| LU Comparison | Grassland/Meadow - Park/Recreation | -0.013 | 0.128 | [-0.249, 0.180] |  |  |  |  |
| LU Comparison | Grassland/Meadow - Residential garden | 0.041 | 0.162 | [-0.150, 0.382] |  |  |  |  |
| LU Comparison | Grassland/Meadow - Road/rail verges/parking lot | 0.015 | 0.136 | [-0.183, 0.268] |  |  |  |  |
| LU Comparison | Grassland/Meadow - Shrub/Heath | 0.032 | 0.150 | [-0.163, 0.337] |  |  |  |  |
| LU Comparison | Grassland/Meadow - Wasteland | -0.105 | 0.187 | [-0.509, 0.072] |  |  |  |  |
| LU Comparison | Grassland/Meadow - Water verge | 0.002 | 0.165 | [-0.265, 0.286] |  |  |  |  |
| LU Comparison | Park/Recreation - Residential garden | 0.067 | 0.153 | [-0.099, 0.393] |  |  |  |  |
| LU Comparison | Park/Recreation - Road/rail verges/parking lot | 0.038 | 0.110 | [-0.110, 0.257] |  |  |  |  |
| LU Comparison | Park/Recreation - Shrub/Heath | 0.055 | 0.140 | [-0.108, 0.350] |  |  |  |  |
| LU Comparison | Park/Recreation - Wasteland | -0.084 | 0.164 | [-0.441, 0.073] |  |  |  |  |
| LU Comparison | Park/Recreation - Water verge | 0.016 | 0.150 | [-0.205, 0.297] |  |  |  |  |
| LU Comparison | Residential garden - Road/rail verges/parking lot | -0.020 | 0.148 | [-0.319, 0.175] |  |  |  |  |
| LU Comparison | Residential garden - Shrub/Heath | -0.005 | 0.152 | [-0.284, 0.226] |  |  |  |  |
| LU Comparison | Residential garden - Wasteland | -0.170 | 0.235 | [-0.681, 0.037] |  |  |  |  |
| LU Comparison | Residential garden - Water verge | -0.034 | 0.181 | [-0.403, 0.187] |  |  |  |  |
| LU Comparison | Road/rail verges/parking lot - Shrub/Heath | 0.013 | 0.137 | [-0.187, 0.280] |  |  |  |  |
| LU Comparison | Road/rail verges/parking lot - Wasteland | -0.134 | 0.192 | [-0.549, 0.042] |  |  |  |  |
| LU Comparison | Road/rail verges/parking lot - Water verge | -0.011 | 0.156 | [-0.303, 0.224] |  |  |  |  |
| LU Comparison | Shrub/Heath - Wasteland | -0.159 | 0.216 | [-0.621, 0.040] |  |  |  |  |
| LU Comparison | Shrub/Heath - Water verge | -0.024 | 0.172 | [-0.364, 0.198] |  |  |  |  |
| LU Comparison | Wasteland - Water verge | 0.099 | 0.206 | [-0.076, 0.562] |  |  |  |  |
| GP SD | GP (DOY) SD | 1.239 | 0.816 | [0.572, 2.978] |  | 1.000 | 6,193 | 6,409 |
| GP SD | GP (Spatial) SD | 1.307 | 0.709 | [0.624, 2.713] |  | 1.001 | 3,713 | 4,761 |
| Multilevel SD | City SD | 0.702 | 0.968 | [0.068, 2.857] |  | 1.000 | 6,235 | 5,822 |

**Supplementary Table 2.** Bayesian hierarchical model estimates for wasp species richness across urban land-use types. The table reports local resource associations, land-use-specific intercepts, pairwise land-use contrasts, and variation attributable to temporal and spatial Gaussian processes (GPs) and city-level effects, where included. Pairwise contrasts are presented as differences between land-use categories. Estimates are reported as posterior medians, posterior standard deviations (SD), 90% credible intervals (CI90), and probabilities of direction (PD). R-hat and bulk and tail effective sample sizes (ESS) are provided as convergence and sampling diagnostics.

| **Type** | **Parameter** | **Median** | **SD** | **CI90** | **PD** | **Rhat** | **Bulk ESS** | **Tail ESS** |
| --- | --- | --- | --- | --- | --- | --- | --- | --- |
| Main Effect | Intercept | 0.824 | 0.711 | [-0.383, 1.833] | 0.90 | 1.000 | 3,010 | 2,554 |
| Main Effect | Floral richness | 0.098 | 0.065 | [-0.007, 0.206] | 0.94 | 1.002 | 10,486 | 5,795 |
| LU Intercept | Allotment | 0.013 | 0.125 | [-0.158, 0.253] | 0.58 | 1.001 | 10,453 | 7,316 |
| LU Intercept | Cemetery | -0.034 | 0.146 | [-0.338, 0.123] | 0.67 | 1.001 | 7,946 | 6,339 |
| LU Intercept | Forest | 0.000 | 0.131 | [-0.212, 0.211] | 0.50 | 1.001 | 10,440 | 6,474 |
| LU Intercept | Grassland/Meadow | 0.021 | 0.114 | [-0.128, 0.248] | 0.63 | 1.001 | 9,322 | 6,524 |
| LU Intercept | Park/Recreation | 0.054 | 0.099 | [-0.063, 0.255] | 0.77 | 1.001 | 6,314 | 7,036 |
| LU Intercept | Residential garden | -0.026 | 0.117 | [-0.260, 0.123] | 0.65 | 1.000 | 9,202 | 6,159 |
| LU Intercept | Road/rail verges/parking lot | -0.083 | 0.121 | [-0.335, 0.042] | 0.83 | 1.001 | 5,424 | 6,289 |
| LU Intercept | Shrub/Heath | 0.001 | 0.117 | [-0.189, 0.200] | 0.51 | 1.001 | 10,942 | 5,987 |
| LU Intercept | Wasteland | 0.048 | 0.130 | [-0.089, 0.327] | 0.72 | 1.001 | 6,924 | 5,771 |
| LU Intercept | Water verge | -0.003 | 0.137 | [-0.235, 0.206] | 0.53 | 1.001 | 10,199 | 6,374 |
| LU Comparison | Allotment - Cemetery | 0.052 | 0.197 | [-0.164, 0.462] |  |  |  |  |
| LU Comparison | Allotment - Forest | 0.013 | 0.172 | [-0.233, 0.327] |  |  |  |  |
| LU Comparison | Allotment - Grassland/Meadow | -0.004 | 0.156 | [-0.278, 0.242] |  |  |  |  |
| LU Comparison | Allotment - Park/Recreation | -0.028 | 0.138 | [-0.287, 0.180] |  |  |  |  |
| LU Comparison | Allotment - Residential garden | 0.043 | 0.171 | [-0.165, 0.395] |  |  |  |  |
| LU Comparison | Allotment - Road/rail verges/parking lot | 0.100 | 0.173 | [-0.083, 0.462] |  |  |  |  |
| LU Comparison | Allotment - Shrub/Heath | 0.012 | 0.163 | [-0.238, 0.309] |  |  |  |  |
| LU Comparison | Allotment - Wasteland | -0.025 | 0.162 | [-0.342, 0.193] |  |  |  |  |
| LU Comparison | Allotment - Water verge | 0.015 | 0.182 | [-0.236, 0.361] |  |  |  |  |
| LU Comparison | Cemetery - Forest | -0.032 | 0.188 | [-0.410, 0.195] |  |  |  |  |
| LU Comparison | Cemetery - Grassland/Meadow | -0.064 | 0.189 | [-0.465, 0.138] |  |  |  |  |
| LU Comparison | Cemetery - Park/Recreation | -0.099 | 0.180 | [-0.483, 0.084] |  |  |  |  |
| LU Comparison | Cemetery - Residential garden | -0.005 | 0.174 | [-0.328, 0.253] |  |  |  |  |
| LU Comparison | Cemetery - Road/rail verges/parking lot | 0.025 | 0.164 | [-0.220, 0.317] |  |  |  |  |
| LU Comparison | Cemetery - Shrub/Heath | -0.035 | 0.183 | [-0.406, 0.186] |  |  |  |  |
| LU Comparison | Cemetery - Wasteland | -0.090 | 0.209 | [-0.555, 0.105] |  |  |  |  |
| LU Comparison | Cemetery - Water verge | -0.028 | 0.195 | [-0.408, 0.232] |  |  |  |  |
| LU Comparison | Forest - Grassland/Meadow | -0.018 | 0.168 | [-0.337, 0.216] |  |  |  |  |
| LU Comparison | Forest - Park/Recreation | -0.048 | 0.154 | [-0.351, 0.147] |  |  |  |  |
| LU Comparison | Forest - Residential garden | 0.023 | 0.171 | [-0.216, 0.356] |  |  |  |  |
| LU Comparison | Forest - Road/rail verges/parking lot | 0.074 | 0.168 | [-0.118, 0.422] |  |  |  |  |
| LU Comparison | Forest - Shrub/Heath | 0.000 | 0.167 | [-0.284, 0.271] |  |  |  |  |
| LU Comparison | Forest - Wasteland | -0.042 | 0.177 | [-0.407, 0.164] |  |  |  |  |
| LU Comparison | Forest - Water verge | 0.004 | 0.181 | [-0.293, 0.313] |  |  |  |  |
| LU Comparison | Grassland/Meadow - Park/Recreation | -0.020 | 0.127 | [-0.251, 0.171] |  |  |  |  |
| LU Comparison | Grassland/Meadow - Residential garden | 0.056 | 0.159 | [-0.134, 0.388] |  |  |  |  |
| LU Comparison | Grassland/Meadow - Road/rail verges/parking lot | 0.114 | 0.165 | [-0.059, 0.450] |  |  |  |  |
| LU Comparison | Grassland/Meadow - Shrub/Heath | 0.020 | 0.151 | [-0.194, 0.302] |  |  |  |  |
| LU Comparison | Grassland/Meadow - Wasteland | -0.020 | 0.148 | [-0.305, 0.187] |  |  |  |  |
| LU Comparison | Grassland/Meadow - Water verge | 0.023 | 0.173 | [-0.209, 0.369] |  |  |  |  |
| LU Comparison | Park/Recreation - Residential garden | 0.087 | 0.153 | [-0.083, 0.412] |  |  |  |  |
| LU Comparison | Park/Recreation - Road/rail verges/parking lot | 0.159 | 0.154 | [-0.018, 0.455] |  |  |  |  |
| LU Comparison | Park/Recreation - Shrub/Heath | 0.050 | 0.137 | [-0.132, 0.316] |  |  |  |  |
| LU Comparison | Park/Recreation - Wasteland | 0.000 | 0.132 | [-0.235, 0.206] |  |  |  |  |
| LU Comparison | Park/Recreation - Water verge | 0.051 | 0.163 | [-0.143, 0.385] |  |  |  |  |
| LU Comparison | Residential garden - Road/rail verges/parking lot | 0.037 | 0.145 | [-0.158, 0.324] |  |  |  |  |
| LU Comparison | Residential garden - Shrub/Heath | -0.026 | 0.156 | [-0.333, 0.181] |  |  |  |  |
| LU Comparison | Residential garden - Wasteland | -0.084 | 0.181 | [-0.466, 0.107] |  |  |  |  |
| LU Comparison | Residential garden - Water verge | -0.018 | 0.174 | [-0.342, 0.241] |  |  |  |  |
| LU Comparison | Road/rail verges/parking lot - Shrub/Heath | -0.076 | 0.158 | [-0.409, 0.097] |  |  |  |  |
| LU Comparison | Road/rail verges/parking lot - Wasteland | -0.147 | 0.187 | [-0.539, 0.042] |  |  |  |  |
| LU Comparison | Road/rail verges/parking lot - Water verge | -0.064 | 0.171 | [-0.411, 0.140] |  |  |  |  |
| LU Comparison | Shrub/Heath - Wasteland | -0.043 | 0.164 | [-0.375, 0.158] |  |  |  |  |
| LU Comparison | Shrub/Heath - Water verge | 0.003 | 0.175 | [-0.273, 0.317] |  |  |  |  |
| LU Comparison | Wasteland - Water verge | 0.047 | 0.190 | [-0.167, 0.449] |  |  |  |  |
| GP SD | GP (DOY) SD | 0.377 | 0.471 | [0.066, 1.332] |  | 1.001 | 2,292 | 2,621 |
| GP SD | GP (Spatial) SD | 0.435 | 0.559 | [0.040, 1.552] |  | 1.001 | 2,842 | 3,564 |
| Multilevel SD | City SD | 0.548 | 0.763 | [0.070, 2.230] |  | 1.001 | 2,956 | 3,505 |

**Supplementary Table 3.** Bayesian hierarchical model estimates for hoverfly species richness across urban land-use types. The table reports local resource associations, land-use-specific intercepts, pairwise land-use contrasts, and variation attributable to temporal and spatial Gaussian processes (GPs) and city-level effects, where included. Pairwise contrasts are presented as differences between land-use categories. Estimates are reported as posterior medians, posterior standard deviations (SD), 90% credible intervals (CI90), and probabilities of direction (PD). R-hat and bulk and tail effective sample sizes (ESS) are provided as convergence and sampling diagnostics.

| **Type** | **Parameter** | **Median** | **SD** | **CI90** | **PD** | **Rhat** | **Bulk ESS** | **Tail ESS** |
| --- | --- | --- | --- | --- | --- | --- | --- | --- |
| Main Effect | Intercept | -0.710 | 0.934 | [-2.508, 0.462] | 0.86 | 1.000 | 5,786 | 3,867 |
| Main Effect | Floral richness | 0.263 | 0.099 | [0.102, 0.425] | 1.00 | 1.000 | 16,776 | 6,146 |
| LU Intercept | Allotment | -0.001 | 0.136 | [-0.226, 0.219] | 0.52 | 1.001 | 14,427 | 6,890 |
| LU Intercept | Cemetery | -0.001 | 0.143 | [-0.241, 0.212] | 0.51 | 1.000 | 14,354 | 6,108 |
| LU Intercept | Forest | 0.002 | 0.146 | [-0.207, 0.258] | 0.52 | 1.000 | 14,379 | 7,071 |
| LU Intercept | Grassland/Meadow | -0.001 | 0.125 | [-0.210, 0.194] | 0.51 | 1.000 | 13,887 | 6,884 |
| LU Intercept | Park/Recreation | 0.038 | 0.121 | [-0.087, 0.295] | 0.71 | 1.000 | 8,620 | 6,626 |
| LU Intercept | Residential garden | -0.015 | 0.144 | [-0.309, 0.144] | 0.61 | 1.000 | 11,768 | 7,545 |
| LU Intercept | Road/rail verges/parking lot | -0.012 | 0.122 | [-0.252, 0.146] | 0.59 | 1.000 | 13,192 | 6,846 |
| LU Intercept | Shrub/Heath | -0.008 | 0.136 | [-0.266, 0.174] | 0.57 | 1.000 | 13,771 | 6,870 |
| LU Intercept | Wasteland | 0.001 | 0.132 | [-0.204, 0.234] | 0.52 | 1.000 | 14,135 | 6,962 |
| LU Intercept | Water verge | 0.010 | 0.156 | [-0.176, 0.309] | 0.57 | 1.001 | 13,210 | 6,200 |
| LU Comparison | Allotment - Cemetery | 0.000 | 0.190 | [-0.312, 0.310] |  |  |  |  |
| LU Comparison | Allotment - Forest | -0.004 | 0.197 | [-0.348, 0.292] |  |  |  |  |
| LU Comparison | Allotment - Grassland/Meadow | 0.000 | 0.177 | [-0.291, 0.300] |  |  |  |  |
| LU Comparison | Allotment - Park/Recreation | -0.035 | 0.172 | [-0.390, 0.164] |  |  |  |  |
| LU Comparison | Allotment - Residential garden | 0.012 | 0.190 | [-0.230, 0.385] |  |  |  |  |
| LU Comparison | Allotment - Road/rail verges/parking lot | 0.009 | 0.172 | [-0.236, 0.333] |  |  |  |  |
| LU Comparison | Allotment - Shrub/Heath | 0.005 | 0.185 | [-0.261, 0.341] |  |  |  |  |
| LU Comparison | Allotment - Wasteland | -0.003 | 0.182 | [-0.329, 0.283] |  |  |  |  |
| LU Comparison | Allotment - Water verge | -0.011 | 0.204 | [-0.400, 0.256] |  |  |  |  |
| LU Comparison | Cemetery - Forest | -0.004 | 0.203 | [-0.364, 0.287] |  |  |  |  |
| LU Comparison | Cemetery - Grassland/Meadow | 0.000 | 0.186 | [-0.308, 0.291] |  |  |  |  |
| LU Comparison | Cemetery - Park/Recreation | -0.034 | 0.178 | [-0.404, 0.163] |  |  |  |  |
| LU Comparison | Cemetery - Residential garden | 0.012 | 0.197 | [-0.249, 0.396] |  |  |  |  |
| LU Comparison | Cemetery - Road/rail verges/parking lot | 0.007 | 0.183 | [-0.251, 0.342] |  |  |  |  |
| LU Comparison | Cemetery - Shrub/Heath | 0.004 | 0.194 | [-0.277, 0.353] |  |  |  |  |
| LU Comparison | Cemetery - Wasteland | -0.002 | 0.190 | [-0.342, 0.285] |  |  |  |  |
| LU Comparison | Cemetery - Water verge | -0.011 | 0.210 | [-0.412, 0.252] |  |  |  |  |
| LU Comparison | Forest - Grassland/Meadow | 0.004 | 0.190 | [-0.286, 0.336] |  |  |  |  |
| LU Comparison | Forest - Park/Recreation | -0.026 | 0.181 | [-0.372, 0.195] |  |  |  |  |
| LU Comparison | Forest - Residential garden | 0.018 | 0.202 | [-0.213, 0.433] |  |  |  |  |
| LU Comparison | Forest - Road/rail verges/parking lot | 0.014 | 0.184 | [-0.219, 0.373] |  |  |  |  |
| LU Comparison | Forest - Shrub/Heath | 0.009 | 0.199 | [-0.248, 0.391] |  |  |  |  |
| LU Comparison | Forest - Wasteland | 0.000 | 0.191 | [-0.296, 0.318] |  |  |  |  |
| LU Comparison | Forest - Water verge | -0.005 | 0.205 | [-0.373, 0.285] |  |  |  |  |
| LU Comparison | Grassland/Meadow - Park/Recreation | -0.038 | 0.159 | [-0.370, 0.141] |  |  |  |  |
| LU Comparison | Grassland/Meadow - Residential garden | 0.012 | 0.178 | [-0.217, 0.368] |  |  |  |  |
| LU Comparison | Grassland/Meadow - Road/rail verges/parking lot | 0.008 | 0.159 | [-0.223, 0.309] |  |  |  |  |
| LU Comparison | Grassland/Meadow - Shrub/Heath | 0.005 | 0.175 | [-0.255, 0.321] |  |  |  |  |
| LU Comparison | Grassland/Meadow - Wasteland | -0.003 | 0.169 | [-0.311, 0.257] |  |  |  |  |
| LU Comparison | Grassland/Meadow - Water verge | -0.011 | 0.198 | [-0.394, 0.244] |  |  |  |  |
| LU Comparison | Park/Recreation - Residential garden | 0.060 | 0.191 | [-0.113, 0.491] |  |  |  |  |
| LU Comparison | Park/Recreation - Road/rail verges/parking lot | 0.056 | 0.159 | [-0.103, 0.403] |  |  |  |  |
| LU Comparison | Park/Recreation - Shrub/Heath | 0.047 | 0.178 | [-0.138, 0.439] |  |  |  |  |
| LU Comparison | Park/Recreation - Wasteland | 0.029 | 0.163 | [-0.177, 0.364] |  |  |  |  |
| LU Comparison | Park/Recreation - Water verge | 0.015 | 0.180 | [-0.248, 0.332] |  |  |  |  |
| LU Comparison | Residential garden - Road/rail verges/parking lot | -0.003 | 0.169 | [-0.305, 0.249] |  |  |  |  |
| LU Comparison | Residential garden - Shrub/Heath | -0.006 | 0.186 | [-0.349, 0.265] |  |  |  |  |
| LU Comparison | Residential garden - Wasteland | -0.019 | 0.187 | [-0.417, 0.207] |  |  |  |  |
| LU Comparison | Residential garden - Water verge | -0.029 | 0.217 | [-0.490, 0.186] |  |  |  |  |
| LU Comparison | Road/rail verges/parking lot - Shrub/Heath | -0.003 | 0.169 | [-0.293, 0.266] |  |  |  |  |
| LU Comparison | Road/rail verges/parking lot - Wasteland | -0.014 | 0.168 | [-0.348, 0.211] |  |  |  |  |
| LU Comparison | Road/rail verges/parking lot - Water verge | -0.023 | 0.198 | [-0.435, 0.198] |  |  |  |  |
| LU Comparison | Shrub/Heath - Wasteland | -0.009 | 0.180 | [-0.355, 0.230] |  |  |  |  |
| LU Comparison | Shrub/Heath - Water verge | -0.019 | 0.209 | [-0.432, 0.219] |  |  |  |  |
| LU Comparison | Wasteland - Water verge | -0.006 | 0.197 | [-0.370, 0.273] |  |  |  |  |
| GP SD | GP (DOY) SD | 0.261 | 0.472 | [0.024, 1.159] |  | 1.001 | 4,029 | 4,957 |
| GP SD | GP (Spatial) SD | 1.214 | 0.762 | [0.447, 2.815] |  | 1.001 | 2,919 | 3,404 |
| Multilevel SD | City SD | 0.591 | 0.911 | [0.047, 2.656] |  | 1.001 | 4,265 | 4,727 |

**Supplementary Table 4.** Bayesian hierarchical model estimates for bee abundance across urban land-use types. The table reports local resource associations, land-use-specific intercepts, pairwise land-use contrasts, and variation attributable to temporal and spatial Gaussian processes (GPs) and city-level effects, where included. Pairwise contrasts are presented as differences between land-use categories. Estimates are reported as posterior medians, posterior standard deviations (SD), 90% credible intervals (CI90), and probabilities of direction (PD). R-hat and bulk and tail effective sample sizes (ESS) are provided as convergence and sampling diagnostics.

| **Type** | **Parameter** | **Median** | **SD** | **CI90** | **PD** | **Rhat** | **Bulk ESS** | **Tail ESS** |
| --- | --- | --- | --- | --- | --- | --- | --- | --- |
| Main Effect | Intercept | 1.546 | 1.198 | [-0.561, 3.382] | 0.90 | 1.000 | 5,667 | 5,085 |
| Main Effect | Floral richness | 0.246 | 0.095 | [0.090, 0.403] | 1.00 | 1.001 | 11,249 | 6,126 |
| Main Effect | Bare soil | 0.268 | 0.080 | [0.136, 0.399] | 1.00 | 1.000 | 12,794 | 6,703 |
| LU Intercept | Allotment | -0.231 | 0.283 | [-0.773, 0.151] | 0.83 | 1.000 | 5,624 | 6,341 |
| LU Intercept | Cemetery | 0.055 | 0.271 | [-0.329, 0.557] | 0.60 | 1.000 | 10,651 | 7,300 |
| LU Intercept | Forest | -0.201 | 0.318 | [-0.817, 0.201] | 0.79 | 1.000 | 6,928 | 6,492 |
| LU Intercept | Grassland/Meadow | -0.019 | 0.222 | [-0.388, 0.342] | 0.54 | 1.000 | 9,718 | 6,722 |
| LU Intercept | Park/Recreation | 0.128 | 0.189 | [-0.138, 0.471] | 0.79 | 1.000 | 7,465 | 6,529 |
| LU Intercept | Residential garden | -0.117 | 0.238 | [-0.549, 0.230] | 0.72 | 1.000 | 9,244 | 7,202 |
| LU Intercept | Road/rail verges/parking lot | 0.032 | 0.200 | [-0.270, 0.380] | 0.58 | 1.001 | 8,806 | 6,906 |
| LU Intercept | Shrub/Heath | -0.106 | 0.241 | [-0.527, 0.263] | 0.70 | 1.000 | 9,571 | 6,652 |
| LU Intercept | Wasteland | 0.492 | 0.311 | [0.033, 1.054] | 0.97 | 1.000 | 2,836 | 1,828 |
| LU Intercept | Water verge | -0.013 | 0.278 | [-0.470, 0.453] | 0.53 | 1.001 | 12,925 | 6,420 |
| LU Comparison | Allotment - Cemetery | -0.297 | 0.381 | [-1.018, 0.196] |  |  |  |  |
| LU Comparison | Allotment - Forest | -0.010 | 0.368 | [-0.634, 0.588] |  |  |  |  |
| LU Comparison | Allotment - Grassland/Meadow | -0.209 | 0.330 | [-0.820, 0.249] |  |  |  |  |
| LU Comparison | Allotment - Park/Recreation | -0.384 | 0.320 | [-0.969, 0.063] |  |  |  |  |
| LU Comparison | Allotment - Residential garden | -0.105 | 0.319 | [-0.666, 0.376] |  |  |  |  |
| LU Comparison | Allotment - Road/rail verges/parking lot | -0.278 | 0.315 | [-0.862, 0.159] |  |  |  |  |
| LU Comparison | Allotment - Shrub/Heath | -0.113 | 0.328 | [-0.707, 0.370] |  |  |  |  |
| LU Comparison | Allotment - Wasteland | -0.756 | 0.453 | [-1.553, -0.044] |  |  |  |  |
| LU Comparison | Allotment - Water verge | -0.203 | 0.378 | [-0.928, 0.315] |  |  |  |  |
| LU Comparison | Cemetery - Forest | 0.273 | 0.426 | [-0.267, 1.095] |  |  |  |  |
| LU Comparison | Cemetery - Grassland/Meadow | 0.081 | 0.315 | [-0.388, 0.642] |  |  |  |  |
| LU Comparison | Cemetery - Park/Recreation | -0.062 | 0.269 | [-0.500, 0.391] |  |  |  |  |
| LU Comparison | Cemetery - Residential garden | 0.174 | 0.338 | [-0.300, 0.810] |  |  |  |  |
| LU Comparison | Cemetery - Road/rail verges/parking lot | 0.026 | 0.287 | [-0.416, 0.526] |  |  |  |  |
| LU Comparison | Cemetery - Shrub/Heath | 0.165 | 0.342 | [-0.317, 0.798] |  |  |  |  |
| LU Comparison | Cemetery - Wasteland | -0.409 | 0.343 | [-1.024, 0.065] |  |  |  |  |
| LU Comparison | Cemetery - Water verge | 0.067 | 0.371 | [-0.490, 0.735] |  |  |  |  |
| LU Comparison | Forest - Grassland/Meadow | -0.182 | 0.361 | [-0.866, 0.309] |  |  |  |  |
| LU Comparison | Forest - Park/Recreation | -0.344 | 0.363 | [-1.035, 0.124] |  |  |  |  |
| LU Comparison | Forest - Residential garden | -0.080 | 0.355 | [-0.732, 0.433] |  |  |  |  |
| LU Comparison | Forest - Road/rail verges/parking lot | -0.241 | 0.360 | [-0.937, 0.227] |  |  |  |  |
| LU Comparison | Forest - Shrub/Heath | -0.091 | 0.363 | [-0.765, 0.428] |  |  |  |  |
| LU Comparison | Forest - Wasteland | -0.720 | 0.487 | [-1.622, -0.028] |  |  |  |  |
| LU Comparison | Forest - Water verge | -0.174 | 0.405 | [-0.974, 0.352] |  |  |  |  |
| LU Comparison | Grassland/Meadow - Park/Recreation | -0.155 | 0.233 | [-0.559, 0.198] |  |  |  |  |
| LU Comparison | Grassland/Meadow - Residential garden | 0.099 | 0.279 | [-0.331, 0.583] |  |  |  |  |
| LU Comparison | Grassland/Meadow - Road/rail verges/parking lot | -0.058 | 0.246 | [-0.478, 0.328] |  |  |  |  |
| LU Comparison | Grassland/Meadow - Shrub/Heath | 0.080 | 0.281 | [-0.349, 0.577] |  |  |  |  |
| LU Comparison | Grassland/Meadow - Wasteland | -0.521 | 0.338 | [-1.122, -0.012] |  |  |  |  |
| LU Comparison | Grassland/Meadow - Water verge | -0.009 | 0.329 | [-0.548, 0.545] |  |  |  |  |
| LU Comparison | Park/Recreation - Residential garden | 0.265 | 0.258 | [-0.115, 0.717] |  |  |  |  |
| LU Comparison | Park/Recreation - Road/rail verges/parking lot | 0.094 | 0.183 | [-0.194, 0.398] |  |  |  |  |
| LU Comparison | Park/Recreation - Shrub/Heath | 0.248 | 0.256 | [-0.126, 0.702] |  |  |  |  |
| LU Comparison | Park/Recreation - Wasteland | -0.355 | 0.278 | [-0.856, 0.035] |  |  |  |  |
| LU Comparison | Park/Recreation - Water verge | 0.142 | 0.298 | [-0.310, 0.670] |  |  |  |  |
| LU Comparison | Residential garden - Road/rail verges/parking lot | -0.161 | 0.263 | [-0.633, 0.230] |  |  |  |  |
| LU Comparison | Residential garden - Shrub/Heath | -0.008 | 0.292 | [-0.507, 0.462] |  |  |  |  |
| LU Comparison | Residential garden - Wasteland | -0.634 | 0.385 | [-1.308, -0.030] |  |  |  |  |
| LU Comparison | Residential garden - Water verge | -0.097 | 0.335 | [-0.693, 0.405] |  |  |  |  |
| LU Comparison | Road/rail verges/parking lot - Shrub/Heath | 0.143 | 0.266 | [-0.253, 0.625] |  |  |  |  |
| LU Comparison | Road/rail verges/parking lot - Wasteland | -0.455 | 0.310 | [-1.004, 0.002] |  |  |  |  |
| LU Comparison | Road/rail verges/parking lot - Water verge | 0.046 | 0.307 | [-0.441, 0.568] |  |  |  |  |
| LU Comparison | Shrub/Heath - Wasteland | -0.620 | 0.379 | [-1.277, -0.028] |  |  |  |  |
| LU Comparison | Shrub/Heath - Water verge | -0.086 | 0.342 | [-0.697, 0.438] |  |  |  |  |
| LU Comparison | Wasteland - Water verge | 0.494 | 0.391 | [-0.026, 1.229] |  |  |  |  |
| GP SD | GP (DOY) SD | 1.427 | 0.864 | [0.693, 3.231] |  | 1.001 | 5,567 | 6,086 |
| GP SD | GP (Spatial) SD | 1.426 | 0.832 | [0.513, 3.058] |  | 1.000 | 2,802 | 2,728 |
| Multilevel SD | City SD | 0.772 | 0.988 | [0.070, 2.922] |  | 1.000 | 4,983 | 4,544 |

**Supplementary Table 5.** Bayesian hierarchical model estimates for wasp abundance across urban land-use types. The table reports local resource associations, land-use-specific intercepts, pairwise land-use contrasts, and variation attributable to temporal and spatial Gaussian processes (GPs) and city-level effects, where included. Pairwise contrasts are presented as differences between land-use categories. Estimates are reported as posterior medians, posterior standard deviations (SD), 90% credible intervals (CI90), and probabilities of direction (PD). R-hat and bulk and tail effective sample sizes (ESS) are provided as convergence and sampling diagnostics.

| **Type** | **Parameter** | **Median** | **SD** | **CI90** | **PD** | **Rhat** | **Bulk ESS** | **Tail ESS** |
| --- | --- | --- | --- | --- | --- | --- | --- | --- |
| Main Effect | Intercept | 1.497 | 0.772 | [0.206, 2.622] | 0.96 | 1.000 | 6,536 | 4,979 |
| Main Effect | Floral richness | 0.056 | 0.084 | [-0.082, 0.192] | 0.74 | 1.000 | 13,897 | 5,746 |
| LU Intercept | Allotment | -0.001 | 0.196 | [-0.326, 0.320] | 0.51 | 1.000 | 13,908 | 7,103 |
| LU Intercept | Cemetery | -0.155 | 0.260 | [-0.701, 0.124] | 0.80 | 1.000 | 6,482 | 6,000 |
| LU Intercept | Forest | 0.136 | 0.251 | [-0.146, 0.661] | 0.78 | 1.000 | 7,529 | 6,860 |
| LU Intercept | Grassland/Meadow | 0.009 | 0.179 | [-0.272, 0.312] | 0.53 | 1.001 | 12,763 | 6,882 |
| LU Intercept | Park/Recreation | 0.132 | 0.152 | [-0.074, 0.410] | 0.84 | 1.000 | 7,493 | 6,691 |
| LU Intercept | Residential garden | -0.082 | 0.198 | [-0.466, 0.178] | 0.71 | 1.001 | 8,396 | 7,164 |
| LU Intercept | Road/rail verges/parking lot | -0.183 | 0.179 | [-0.518, 0.045] | 0.89 | 1.000 | 5,972 | 7,317 |
| LU Intercept | Shrub/Heath | -0.057 | 0.196 | [-0.427, 0.212] | 0.65 | 1.000 | 10,483 | 6,924 |
| LU Intercept | Wasteland | 0.124 | 0.204 | [-0.130, 0.523] | 0.78 | 1.000 | 7,151 | 6,083 |
| LU Intercept | Water verge | 0.067 | 0.226 | [-0.225, 0.509] | 0.66 | 1.000 | 10,814 | 6,660 |
| LU Comparison | Allotment - Cemetery | 0.150 | 0.306 | [-0.217, 0.766] |  |  |  |  |
| LU Comparison | Allotment - Forest | -0.134 | 0.308 | [-0.757, 0.233] |  |  |  |  |
| LU Comparison | Allotment - Grassland/Meadow | -0.012 | 0.239 | [-0.424, 0.377] |  |  |  |  |
| LU Comparison | Allotment - Park/Recreation | -0.131 | 0.211 | [-0.506, 0.177] |  |  |  |  |
| LU Comparison | Allotment - Residential garden | 0.078 | 0.257 | [-0.286, 0.565] |  |  |  |  |
| LU Comparison | Allotment - Road/rail verges/parking lot | 0.176 | 0.236 | [-0.150, 0.612] |  |  |  |  |
| LU Comparison | Allotment - Shrub/Heath | 0.054 | 0.257 | [-0.328, 0.516] |  |  |  |  |
| LU Comparison | Allotment - Wasteland | -0.123 | 0.263 | [-0.626, 0.234] |  |  |  |  |
| LU Comparison | Allotment - Water verge | -0.065 | 0.283 | [-0.612, 0.325] |  |  |  |  |
| LU Comparison | Cemetery - Forest | -0.309 | 0.402 | [-1.167, 0.103] |  |  |  |  |
| LU Comparison | Cemetery - Grassland/Meadow | -0.169 | 0.304 | [-0.776, 0.194] |  |  |  |  |
| LU Comparison | Cemetery - Park/Recreation | -0.309 | 0.296 | [-0.898, 0.045] |  |  |  |  |
| LU Comparison | Cemetery - Residential garden | -0.061 | 0.283 | [-0.604, 0.330] |  |  |  |  |
| LU Comparison | Cemetery - Road/rail verges/parking lot | 0.009 | 0.259 | [-0.461, 0.393] |  |  |  |  |
| LU Comparison | Cemetery - Shrub/Heath | -0.088 | 0.295 | [-0.656, 0.304] |  |  |  |  |
| LU Comparison | Cemetery - Wasteland | -0.295 | 0.350 | [-1.011, 0.084] |  |  |  |  |
| LU Comparison | Cemetery - Water verge | -0.233 | 0.362 | [-1.002, 0.162] |  |  |  |  |
| LU Comparison | Forest - Grassland/Meadow | 0.124 | 0.287 | [-0.224, 0.703] |  |  |  |  |
| LU Comparison | Forest - Park/Recreation | 0.011 | 0.260 | [-0.349, 0.515] |  |  |  |  |
| LU Comparison | Forest - Residential garden | 0.238 | 0.329 | [-0.128, 0.904] |  |  |  |  |
| LU Comparison | Forest - Road/rail verges/parking lot | 0.339 | 0.322 | [-0.031, 0.982] |  |  |  |  |
| LU Comparison | Forest - Shrub/Heath | 0.205 | 0.320 | [-0.155, 0.862] |  |  |  |  |
| LU Comparison | Forest - Wasteland | 0.015 | 0.274 | [-0.405, 0.510] |  |  |  |  |
| LU Comparison | Forest - Water verge | 0.055 | 0.305 | [-0.383, 0.623] |  |  |  |  |
| LU Comparison | Grassland/Meadow - Park/Recreation | -0.112 | 0.198 | [-0.475, 0.174] |  |  |  |  |
| LU Comparison | Grassland/Meadow - Residential garden | 0.098 | 0.240 | [-0.234, 0.545] |  |  |  |  |
| LU Comparison | Grassland/Meadow - Road/rail verges/parking lot | 0.194 | 0.224 | [-0.113, 0.612] |  |  |  |  |
| LU Comparison | Grassland/Meadow - Shrub/Heath | 0.067 | 0.240 | [-0.274, 0.516] |  |  |  |  |
| LU Comparison | Grassland/Meadow - Wasteland | -0.109 | 0.243 | [-0.574, 0.218] |  |  |  |  |
| LU Comparison | Grassland/Meadow - Water verge | -0.055 | 0.272 | [-0.568, 0.334] |  |  |  |  |
| LU Comparison | Park/Recreation - Residential garden | 0.234 | 0.229 | [-0.065, 0.663] |  |  |  |  |
| LU Comparison | Park/Recreation - Road/rail verges/parking lot | 0.341 | 0.207 | [0.006, 0.693] |  |  |  |  |
| LU Comparison | Park/Recreation - Shrub/Heath | 0.202 | 0.223 | [-0.092, 0.612] |  |  |  |  |
| LU Comparison | Park/Recreation - Wasteland | 0.002 | 0.202 | [-0.365, 0.306] |  |  |  |  |
| LU Comparison | Park/Recreation - Water verge | 0.046 | 0.238 | [-0.371, 0.429] |  |  |  |  |
| LU Comparison | Residential garden - Road/rail verges/parking lot | 0.079 | 0.217 | [-0.257, 0.463] |  |  |  |  |
| LU Comparison | Residential garden - Shrub/Heath | -0.021 | 0.249 | [-0.458, 0.376] |  |  |  |  |
| LU Comparison | Residential garden - Wasteland | -0.222 | 0.281 | [-0.775, 0.120] |  |  |  |  |
| LU Comparison | Residential garden - Water verge | -0.160 | 0.302 | [-0.769, 0.206] |  |  |  |  |
| LU Comparison | Road/rail verges/parking lot - Shrub/Heath | -0.099 | 0.221 | [-0.500, 0.223] |  |  |  |  |
| LU Comparison | Road/rail verges/parking lot - Wasteland | -0.324 | 0.271 | [-0.842, 0.020] |  |  |  |  |
| LU Comparison | Road/rail verges/parking lot - Water verge | -0.259 | 0.286 | [-0.827, 0.088] |  |  |  |  |
| LU Comparison | Shrub/Heath - Wasteland | -0.192 | 0.277 | [-0.742, 0.152] |  |  |  |  |
| LU Comparison | Shrub/Heath - Water verge | -0.132 | 0.290 | [-0.710, 0.230] |  |  |  |  |
| LU Comparison | Wasteland - Water verge | 0.037 | 0.268 | [-0.374, 0.511] |  |  |  |  |
| GP SD | GP (DOY) SD | 0.746 | 0.687 | [0.271, 2.247] |  | 1.002 | 3,891 | 5,173 |
| GP SD | GP (Spatial) SD | 0.362 | 0.552 | [0.035, 1.541] |  | 1.001 | 4,773 | 5,044 |
| Multilevel SD | City SD | 0.513 | 0.753 | [0.068, 2.179] |  | 1.000 | 4,785 | 4,222 |

**Supplementary Table 6.** Bayesian hierarchical model estimates for hoverfly abundance across urban land-use types. The table reports local resource associations, land-use-specific intercepts, pairwise land-use contrasts, and variation attributable to temporal and spatial Gaussian processes (GPs) and city-level effects, where included. Pairwise contrasts are presented as differences between land-use categories. Estimates are reported as posterior medians, posterior standard deviations (SD), 90% credible intervals (CI90), and probabilities of direction (PD). R-hat and bulk and tail effective sample sizes (ESS) are provided as convergence and sampling diagnostics.

| **Type** | **Parameter** | **Median** | **SD** | **CI90** | **PD** | **Rhat** | **Bulk ESS** | **Tail ESS** |
| --- | --- | --- | --- | --- | --- | --- | --- | --- |
| Main Effect | Intercept | -0.014 | 1.067 | [-2.202, 1.265] | 0.51 | 1.001 | 3,030 | 2,484 |
| Main Effect | Floral richness | 0.313 | 0.151 | [0.072, 0.565] | 0.98 | 1.000 | 8,607 | 5,726 |
| LU Intercept | Allotment | -0.021 | 0.237 | [-0.502, 0.283] | 0.60 | 1.001 | 9,394 | 7,165 |
| LU Intercept | Cemetery | 0.021 | 0.242 | [-0.264, 0.522] | 0.59 | 1.001 | 9,164 | 6,910 |
| LU Intercept | Forest | 0.000 | 0.247 | [-0.413, 0.393] | 0.50 | 1.001 | 11,584 | 6,571 |
| LU Intercept | Grassland/Meadow | 0.049 | 0.222 | [-0.190, 0.539] | 0.67 | 1.001 | 8,255 | 6,972 |
| LU Intercept | Park/Recreation | 0.022 | 0.175 | [-0.220, 0.359] | 0.60 | 1.000 | 8,848 | 7,581 |
| LU Intercept | Residential garden | -0.072 | 0.276 | [-0.703, 0.161] | 0.71 | 1.001 | 6,320 | 6,686 |
| LU Intercept | Road/rail verges/parking lot | -0.045 | 0.205 | [-0.475, 0.191] | 0.66 | 1.000 | 8,677 | 7,286 |
| LU Intercept | Shrub/Heath | -0.030 | 0.243 | [-0.533, 0.246] | 0.62 | 1.001 | 8,970 | 6,656 |
| LU Intercept | Wasteland | 0.061 | 0.240 | [-0.180, 0.588] | 0.68 | 1.000 | 7,487 | 6,840 |
| LU Intercept | Water verge | 0.030 | 0.250 | [-0.259, 0.546] | 0.61 | 1.000 | 10,331 | 6,884 |
| LU Comparison | Allotment - Cemetery | -0.050 | 0.339 | [-0.775, 0.318] |  |  |  |  |
| LU Comparison | Allotment - Forest | -0.020 | 0.335 | [-0.668, 0.447] |  |  |  |  |
| LU Comparison | Allotment - Grassland/Meadow | -0.083 | 0.325 | [-0.801, 0.247] |  |  |  |  |
| LU Comparison | Allotment - Park/Recreation | -0.053 | 0.279 | [-0.622, 0.299] |  |  |  |  |
| LU Comparison | Allotment - Residential garden | 0.034 | 0.328 | [-0.372, 0.712] |  |  |  |  |
| LU Comparison | Allotment - Road/rail verges/parking lot | 0.009 | 0.278 | [-0.425, 0.499] |  |  |  |  |
| LU Comparison | Allotment - Shrub/Heath | 0.004 | 0.313 | [-0.478, 0.555] |  |  |  |  |
| LU Comparison | Allotment - Wasteland | -0.094 | 0.339 | [-0.849, 0.231] |  |  |  |  |
| LU Comparison | Allotment - Water verge | -0.058 | 0.350 | [-0.824, 0.311] |  |  |  |  |
| LU Comparison | Cemetery - Forest | 0.019 | 0.348 | [-0.446, 0.706] |  |  |  |  |
| LU Comparison | Cemetery - Grassland/Meadow | -0.016 | 0.287 | [-0.540, 0.411] |  |  |  |  |
| LU Comparison | Cemetery - Park/Recreation | 0.003 | 0.268 | [-0.389, 0.496] |  |  |  |  |
| LU Comparison | Cemetery - Residential garden | 0.104 | 0.389 | [-0.216, 1.001] |  |  |  |  |
| LU Comparison | Cemetery - Road/rail verges/parking lot | 0.076 | 0.322 | [-0.261, 0.779] |  |  |  |  |
| LU Comparison | Cemetery - Shrub/Heath | 0.058 | 0.344 | [-0.298, 0.813] |  |  |  |  |
| LU Comparison | Cemetery - Wasteland | -0.023 | 0.301 | [-0.579, 0.416] |  |  |  |  |
| LU Comparison | Cemetery - Water verge | -0.004 | 0.325 | [-0.544, 0.520] |  |  |  |  |
| LU Comparison | Forest - Grassland/Meadow | -0.047 | 0.323 | [-0.705, 0.354] |  |  |  |  |
| LU Comparison | Forest - Park/Recreation | -0.019 | 0.290 | [-0.551, 0.408] |  |  |  |  |
| LU Comparison | Forest - Residential garden | 0.060 | 0.363 | [-0.321, 0.846] |  |  |  |  |
| LU Comparison | Forest - Road/rail verges/parking lot | 0.033 | 0.311 | [-0.363, 0.647] |  |  |  |  |
| LU Comparison | Forest - Shrub/Heath | 0.026 | 0.336 | [-0.417, 0.691] |  |  |  |  |
| LU Comparison | Forest - Wasteland | -0.050 | 0.337 | [-0.764, 0.336] |  |  |  |  |
| LU Comparison | Forest - Water verge | -0.026 | 0.350 | [-0.721, 0.424] |  |  |  |  |
| LU Comparison | Grassland/Meadow - Park/Recreation | 0.024 | 0.240 | [-0.291, 0.503] |  |  |  |  |
| LU Comparison | Grassland/Meadow - Residential garden | 0.148 | 0.376 | [-0.160, 1.006] |  |  |  |  |
| LU Comparison | Grassland/Meadow - Road/rail verges/parking lot | 0.112 | 0.298 | [-0.168, 0.785] |  |  |  |  |
| LU Comparison | Grassland/Meadow - Shrub/Heath | 0.091 | 0.335 | [-0.222, 0.834] |  |  |  |  |
| LU Comparison | Grassland/Meadow - Wasteland | -0.005 | 0.276 | [-0.480, 0.426] |  |  |  |  |
| LU Comparison | Grassland/Meadow - Water verge | 0.008 | 0.300 | [-0.449, 0.535] |  |  |  |  |
| LU Comparison | Park/Recreation - Residential garden | 0.111 | 0.319 | [-0.186, 0.826] |  |  |  |  |
| LU Comparison | Park/Recreation - Road/rail verges/parking lot | 0.078 | 0.242 | [-0.196, 0.594] |  |  |  |  |
| LU Comparison | Park/Recreation - Shrub/Heath | 0.060 | 0.285 | [-0.271, 0.658] |  |  |  |  |
| LU Comparison | Park/Recreation - Wasteland | -0.033 | 0.259 | [-0.565, 0.302] |  |  |  |  |
| LU Comparison | Park/Recreation - Water verge | -0.010 | 0.284 | [-0.535, 0.400] |  |  |  |  |
| LU Comparison | Residential garden - Road/rail verges/parking lot | -0.022 | 0.294 | [-0.614, 0.363] |  |  |  |  |
| LU Comparison | Residential garden - Shrub/Heath | -0.025 | 0.320 | [-0.663, 0.401] |  |  |  |  |
| LU Comparison | Residential garden - Wasteland | -0.155 | 0.399 | [-1.089, 0.159] |  |  |  |  |
| LU Comparison | Residential garden - Water verge | -0.114 | 0.393 | [-1.029, 0.212] |  |  |  |  |
| LU Comparison | Road/rail verges/parking lot - Shrub/Heath | -0.003 | 0.282 | [-0.484, 0.454] |  |  |  |  |
| LU Comparison | Road/rail verges/parking lot - Wasteland | -0.122 | 0.323 | [-0.842, 0.172] |  |  |  |  |
| LU Comparison | Road/rail verges/parking lot - Water verge | -0.082 | 0.324 | [-0.789, 0.244] |  |  |  |  |
| LU Comparison | Shrub/Heath - Wasteland | -0.104 | 0.351 | [-0.906, 0.224] |  |  |  |  |
| LU Comparison | Shrub/Heath - Water verge | -0.066 | 0.354 | [-0.843, 0.285] |  |  |  |  |
| LU Comparison | Wasteland - Water verge | 0.016 | 0.310 | [-0.442, 0.576] |  |  |  |  |
| GP SD | GP (DOY) SD | 0.447 | 0.603 | [0.051, 1.678] |  | 1.001 | 3,465 | 3,945 |
| GP SD | GP (Spatial) SD | 1.263 | 1.009 | [0.176, 3.304] |  | 1.002 | 1,641 | 2,117 |
| Multilevel SD | City SD | 0.681 | 0.984 | [0.056, 2.916] |  | 1.000 | 3,016 | 3,884 |

**Supplementary Table 7.** Bayesian structural equation model (SEM) estimates for bee community dissimilarity between sampling sites. The model includes the direct and total associations of differences in impervious surface cover (urban intensity), indirect pathways through differences in landscape attributes, and covariates representing temporal separation (absolute difference in day of year), geographic distance and local habitat differences. A-paths link urban intensity to mediating variables; B-paths link mediators to community dissimilarity. Additional rows report intercepts, cutpoints and random-effect standard deviations where applicable. Estimates are reported as posterior medians, posterior standard deviations (SD), 90% credible intervals (CI90), and probabilities of direction (PD). R-hat and bulk and tail effective sample sizes (ESS) are provided as convergence and sampling diagnostics.

| **Type** | **Parameter** | **Median** | **SD** | **CI90** | **PD** | **Rhat** | **Bulk ESS** | **Tail ESS** |
| --- | --- | --- | --- | --- | --- | --- | --- | --- |
| Total effect | \|Δ Impervious cover\| | 0.044 | 0.011 | [0.026, 0.064] | 1.00 | 1.000 | 1,737 | 1,340 |
| Direct effect | \|Δ Impervious cover\| | 0.022 | 0.012 | [0.003, 0.042] | 0.97 | 1.000 | 1,546 | 1,219 |
| A-path | Urban intensity → \|Δ Temperature\| | -0.017 | 0.008 | [-0.030, -0.003] | 0.98 | 1.003 | 1,900 | 1,261 |
| A-path | Urban intensity → \|Δ Edge density\| | 0.028 | 0.006 | [0.018, 0.037] | 1.00 | 1.000 | 2,271 | 1,680 |
| A-path | Urban intensity → \|Δ Landscape diversity\| | 0.159 | 0.008 | [0.146, 0.173] | 1.00 | 1.000 | 1,851 | 1,461 |
| A-path | Urban intensity → \|Δ Managed green cover\| | 0.046 | 0.006 | [0.037, 0.055] | 1.00 | 1.000 | 2,929 | 1,370 |
| A-path | Urban intensity → \|Δ Seminatural cover\| | 0.155 | 0.006 | [0.145, 0.164] | 1.00 | 1.001 | 2,064 | 1,268 |
| B-path | \|Δ Temperature\| → Dissimilarity | -0.006 | 0.013 | [-0.028, 0.014] | 0.67 | 1.001 | 1,212 | 1,089 |
| B-path | \|Δ Edge density\| → Dissimilarity | 0.016 | 0.019 | [-0.016, 0.047] | 0.80 | 1.002 | 829 | 1,143 |
| B-path | \|Δ Landscape diversity\| → Dissimilarity | 0.047 | 0.014 | [0.024, 0.069] | 1.00 | 1.000 | 1,418 | 1,257 |
| B-path | \|Δ Managed green cover\| → Dissimilarity | -0.019 | 0.021 | [-0.054, 0.014] | 0.83 | 1.000 | 613 | 998 |
| B-path | \|Δ Seminatural cover\| → Dissimilarity | 0.098 | 0.023 | [0.059, 0.138] | 1.00 | 1.000 | 633 | 981 |
| Control | D Geographical | 0.014 | 0.012 | [-0.006, 0.034] | 0.88 | 1.000 | 1,698 | 1,387 |
| Control | \|Δ DOY\| | 0.219 | 0.013 | [0.198, 0.242] | 1.00 | 1.000 | 1,214 | 1,418 |
| Control | \|Δ Floral richness\| | 0.013 | 0.013 | [-0.007, 0.034] | 0.86 | 1.000 | 1,272 | 1,452 |
| Control | \|Δ Bare soil\| | -0.016 | 0.015 | [-0.041, 0.009] | 0.86 | 1.001 | 995 | 1,247 |
| Main Effect | Intercept | 1.890 | 0.125 | [1.680, 2.083] | 1.00 | 1.007 | 110 | 474 |
| Cutpoint | Cutpoint 1 | -4.565 | 0.218 | [-4.940, -4.236] |  | 1.002 | 658 | 832 |
| Cutpoint | Cutpoint 2 | 2.024 | 0.029 | [1.978, 2.074] |  | 1.001 | 2,133 | 1,902 |
| Multilevel SD | City SD | 0.133 | 0.070 | [0.029, 0.258] |  | 1.011 | 161 | 414 |
| Multilevel SD | Site SD (Halle) | 0.878 | 0.136 | [0.685, 1.128] |  | 1.001 | 309 | 688 |
| Multilevel SD | Site SD (Hamburg) | 2.386 | 0.212 | [2.083, 2.769] |  | 1.010 | 99 | 262 |
| Multilevel SD | Site SD (Leipzig) | 1.591 | 0.132 | [1.385, 1.817] |  | 1.013 | 173 | 356 |

**Supplementary Table 8.** Bayesian structural equation model (SEM) estimates for wasp community dissimilarity between sampling sites. The model includes the direct and total associations of differences in impervious surface cover (urban intensity), indirect pathways through differences in landscape attributes, and covariates representing temporal separation (absolute difference in day of year), geographic distance and local habitat differences. A-paths link urban intensity to mediating variables; B-paths link mediators to community dissimilarity. Additional rows report intercepts, cutpoints and random-effect standard deviations where applicable. Estimates are reported as posterior medians, posterior standard deviations (SD), 90% credible intervals (CI90), and probabilities of direction (PD). R-hat and bulk and tail effective sample sizes (ESS) are provided as convergence and sampling diagnostics.

| **Type** | **Parameter** | **Median** | **SD** | **CI90** | **PD** | **Rhat** | **Bulk ESS** | **Tail ESS** |
| --- | --- | --- | --- | --- | --- | --- | --- | --- |
| Total effect | \|Δ Impervious cover\| | -0.005 | 0.012 | [-0.025, 0.014] | 0.67 | 1.000 | 2,303 | 1,531 |
| Direct effect | \|Δ Impervious cover\| | -0.012 | 0.013 | [-0.033, 0.009] | 0.82 | 1.001 | 2,067 | 1,611 |
| A-path | Urban intensity → \|Δ Temperature\| | -0.024 | 0.010 | [-0.040, -0.008] | 0.99 | 1.000 | 2,354 | 1,632 |
| A-path | Urban intensity → \|Δ Edge density\| | 0.045 | 0.008 | [0.033, 0.057] | 1.00 | 1.000 | 2,063 | 1,585 |
| A-path | Urban intensity → \|Δ Landscape diversity\| | 0.197 | 0.009 | [0.182, 0.212] | 1.00 | 1.001 | 2,243 | 1,556 |
| A-path | Urban intensity → \|Δ Managed green cover\| | 0.025 | 0.006 | [0.016, 0.035] | 1.00 | 1.000 | 3,911 | 1,419 |
| A-path | Urban intensity → \|Δ Seminatural cover\| | 0.149 | 0.006 | [0.139, 0.158] | 1.00 | 1.002 | 2,630 | 1,408 |
| B-path | \|Δ Temperature\| → Dissimilarity | -0.011 | 0.014 | [-0.034, 0.012] | 0.80 | 1.000 | 1,348 | 1,472 |
| B-path | \|Δ Edge density\| → Dissimilarity | 0.028 | 0.017 | [0.001, 0.056] | 0.95 | 1.000 | 1,304 | 1,637 |
| B-path | \|Δ Landscape diversity\| → Dissimilarity | -0.003 | 0.015 | [-0.028, 0.021] | 0.58 | 1.001 | 1,355 | 1,575 |
| B-path | \|Δ Managed green cover\| → Dissimilarity | -0.005 | 0.020 | [-0.036, 0.028] | 0.59 | 1.000 | 970 | 1,178 |
| B-path | \|Δ Seminatural cover\| → Dissimilarity | 0.039 | 0.021 | [0.005, 0.074] | 0.97 | 1.004 | 693 | 1,267 |
| Control | D Geographical | 0.013 | 0.013 | [-0.008, 0.035] | 0.84 | 1.000 | 2,130 | 1,743 |
| Control | \|Δ DOY\| | 0.038 | 0.013 | [0.018, 0.059] | 1.00 | 1.000 | 2,150 | 1,523 |
| Control | \|Δ Floral richness\| | 0.025 | 0.015 | [0.001, 0.049] | 0.96 | 1.001 | 1,693 | 1,057 |
| Main Effect | Intercept | 1.298 | 0.096 | [1.140, 1.446] | 1.00 | 1.004 | 280 | 340 |
| Cutpoint | Cutpoint 1 | -4.445 | 0.175 | [-4.750, -4.171] |  | 1.000 | 942 | 967 |
| Cutpoint | Cutpoint 2 | 0.739 | 0.029 | [0.689, 0.785] |  | 1.000 | 1,497 | 1,631 |
| Multilevel SD | City SD | 0.072 | 0.058 | [0.008, 0.195] |  | 1.002 | 302 | 834 |
| Multilevel SD | Site SD (Halle) | 0.944 | 0.150 | [0.739, 1.222] |  | 1.000 | 380 | 746 |
| Multilevel SD | Site SD (Hamburg) | 1.041 | 0.104 | [0.885, 1.223] |  | 1.002 | 281 | 609 |
| Multilevel SD | Site SD (Leipzig) | 1.003 | 0.105 | [0.854, 1.201] |  | 1.013 | 274 | 484 |

**Supplementary Table 9.** Bayesian structural equation model (SEM) estimates for hoverfly community dissimilarity between sampling sites. The model includes the direct and total associations of differences in impervious surface cover (urban intensity), indirect pathways through differences in landscape attributes, and covariates representing temporal separation (absolute difference in day of year), geographic distance and local habitat differences. A-paths link urban intensity to mediating variables; B-paths link mediators to community dissimilarity. Additional rows report intercepts, cutpoints and random-effect standard deviations where applicable. Estimates are reported as posterior medians, posterior standard deviations (SD), 90% credible intervals (CI90), and probabilities of direction (PD). R-hat and bulk and tail effective sample sizes (ESS) are provided as convergence and sampling diagnostics.

| **Type** | **Parameter** | **Median** | **SD** | **CI90** | **PD** | **Rhat** | **Bulk ESS** | **Tail ESS** |
| --- | --- | --- | --- | --- | --- | --- | --- | --- |
| Total effect | \|Δ Impervious cover\| | 0.018 | 0.026 | [-0.025, 0.060] | 0.77 | 1.000 | 2,059 | 1,542 |
| Direct effect | \|Δ Impervious cover\| | 0.019 | 0.027 | [-0.025, 0.064] | 0.74 | 1.001 | 1,662 | 1,528 |
| A-path | Urban intensity → \|Δ Temperature\| | 0.018 | 0.018 | [-0.011, 0.047] | 0.85 | 1.002 | 1,544 | 1,337 |
| A-path | Urban intensity → \|Δ Edge density\| | 0.042 | 0.012 | [0.021, 0.062] | 1.00 | 1.000 | 2,147 | 1,486 |
| A-path | Urban intensity → \|Δ Landscape diversity\| | 0.266 | 0.018 | [0.236, 0.295] | 1.00 | 1.000 | 1,993 | 1,092 |
| A-path | Urban intensity → \|Δ Managed green cover\| | 0.026 | 0.009 | [0.010, 0.041] | 1.00 | 1.000 | 2,662 | 1,306 |
| A-path | Urban intensity → \|Δ Seminatural cover\| | 0.255 | 0.015 | [0.231, 0.278] | 1.00 | 1.000 | 2,102 | 1,753 |
| B-path | \|Δ Temperature\| → Dissimilarity | 0.011 | 0.028 | [-0.033, 0.059] | 0.65 | 1.000 | 1,800 | 1,443 |
| B-path | \|Δ Edge density\| → Dissimilarity | 0.007 | 0.044 | [-0.062, 0.083] | 0.57 | 1.008 | 1,004 | 1,486 |
| B-path | \|Δ Landscape diversity\| → Dissimilarity | -0.032 | 0.029 | [-0.078, 0.015] | 0.86 | 1.001 | 1,611 | 1,165 |
| B-path | \|Δ Managed green cover\| → Dissimilarity | -0.042 | 0.047 | [-0.122, 0.032] | 0.83 | 1.005 | 862 | 1,056 |
| B-path | \|Δ Seminatural cover\| → Dissimilarity | 0.036 | 0.032 | [-0.017, 0.087] | 0.86 | 1.001 | 1,192 | 1,412 |
| Control | D Geographical | 0.022 | 0.026 | [-0.019, 0.064] | 0.80 | 1.000 | 1,836 | 1,399 |
| Control | \|Δ DOY\| | 0.149 | 0.031 | [0.096, 0.199] | 1.00 | 1.001 | 1,443 | 1,378 |
| Control | \|Δ Floral richness\| | -0.013 | 0.029 | [-0.061, 0.033] | 0.68 | 1.000 | 1,414 | 1,450 |
| Main Effect | Intercept | 1.044 | 0.132 | [0.828, 1.262] | 1.00 | 1.005 | 231 | 449 |
| Cutpoint | Cutpoint 1 | -3.008 | 0.126 | [-3.230, -2.815] |  | 1.002 | 1,445 | 1,452 |
| Cutpoint | Cutpoint 2 | 0.188 | 0.060 | [0.086, 0.285] |  | 1.000 | 1,942 | 1,642 |
| Multilevel SD | City SD | 0.061 | 0.055 | [0.006, 0.179] |  | 1.000 | 813 | 719 |
| Multilevel SD | Site SD (Halle) | 0.325 | 0.325 | [0.036, 1.031] |  | 1.003 | 524 | 795 |
| Multilevel SD | Site SD (Hamburg) | 1.532 | 0.192 | [1.251, 1.876] |  | 1.000 | 329 | 414 |
| Multilevel SD | Site SD (Leipzig) | 1.529 | 0.231 | [1.219, 1.955] |  | 1.003 | 389 | 698 |

**Supplementary Table 10.** Sensitivity analysis of the Bayesian SEM for bee community dissimilarity, including an interaction between geographic distance and temporal separation (absolute difference in day of year, |ΔDOY|). In addition to direct, total and mediated associations of urban intensity and environmental differences, the table reports the interaction coefficient and conditional simple slopes at the mean and at ±1 standard deviation (SD) of the interacting predictor. Conditional slopes describe fitted associations rather than repeated observations at individual sites. Estimates are reported as posterior medians, posterior standard deviations (SD), 90% credible intervals (CI90), and probabilities of direction (PD). R-hat and bulk and tail effective sample sizes (ESS) are provided as convergence and sampling diagnostics.

| **Type** | **Parameter** | **Median** | **SD** | **CI90** | **PD** | **Rhat** | **Bulk ESS** | **Tail ESS** |
| --- | --- | --- | --- | --- | --- | --- | --- | --- |
| Total effect | \|Δ Impervious cover\| | 0.044 | 0.011 | [0.025, 0.063] | 1.00 | 1.002 | 1,520 | 1,295 |
| Direct effect | \|Δ Impervious cover\| | 0.022 | 0.012 | [0.002, 0.041] | 0.97 | 1.002 | 1,510 | 1,312 |
| A-path | Urban intensity → \|Δ Temperature\| | -0.016 | 0.008 | [-0.030, -0.002] | 0.97 | 1.001 | 1,578 | 869 |
| A-path | Urban intensity → \|Δ Edge density\| | 0.028 | 0.006 | [0.017, 0.038] | 1.00 | 1.001 | 2,115 | 812 |
| A-path | Urban intensity → \|Δ Landscape diversity\| | 0.159 | 0.008 | [0.146, 0.173] | 1.00 | 1.001 | 1,818 | 1,237 |
| A-path | Urban intensity → \|Δ Managed green cover\| | 0.046 | 0.006 | [0.036, 0.055] | 1.00 | 1.000 | 1,819 | 1,255 |
| A-path | Urban intensity → \|Δ Seminatural cover\| | 0.155 | 0.006 | [0.145, 0.164] | 1.00 | 1.001 | 1,745 | 1,324 |
| B-path | \|Δ Temperature\| → Dissimilarity | -0.007 | 0.013 | [-0.029, 0.014] | 0.72 | 1.001 | 1,258 | 1,076 |
| B-path | \|Δ Edge density\| → Dissimilarity | 0.014 | 0.018 | [-0.015, 0.043] | 0.78 | 1.000 | 795 | 1,144 |
| B-path | \|Δ Landscape diversity\| → Dissimilarity | 0.046 | 0.013 | [0.024, 0.069] | 1.00 | 1.001 | 1,234 | 1,337 |
| B-path | \|Δ Managed green cover\| → Dissimilarity | -0.021 | 0.021 | [-0.055, 0.015] | 0.83 | 1.001 | 490 | 854 |
| B-path | \|Δ Seminatural cover\| → Dissimilarity | 0.099 | 0.023 | [0.062, 0.137] | 1.00 | 1.002 | 668 | 1,140 |
| Control | D Geographical | 0.008 | 0.012 | [-0.012, 0.028] | 0.74 | 1.000 | 1,203 | 1,367 |
| Control | \|Δ DOY\| | 0.218 | 0.014 | [0.196, 0.241] | 1.00 | 1.000 | 1,387 | 888 |
| Control | \|Δ Floral richness\| | 0.012 | 0.012 | [-0.008, 0.033] | 0.84 | 1.000 | 1,157 | 1,072 |
| Control | \|Δ Bare soil\| | -0.016 | 0.016 | [-0.042, 0.009] | 0.85 | 1.000 | 586 | 1,020 |
| Interaction | D Geographical x \|Δ DOY\| | -0.018 | 0.012 | [-0.036, 0.003] | 0.93 | 1.001 | 1,228 | 1,132 |
| Simple slope | D Geographical at mean DOY | 0.008 | 0.012 | [-0.012, 0.028] | 0.74 | 1.000 | 1,203 | 1,367 |
| Simple slope | D Geographical at low DOY (-1 SD) | 0.026 | 0.014 | [0.002, 0.048] | 0.96 | 1.001 | 1,626 | 1,478 |
| Simple slope | D Geographical at high DOY (+1 SD) | -0.009 | 0.019 | [-0.039, 0.022] | 0.68 | 1.000 | 1,064 | 1,409 |
| Simple slope | \|Δ DOY\| at mean geographical distance | 0.218 | 0.014 | [0.196, 0.241] | 1.00 | 1.001 | 1,407 | 910 |
| Simple slope | \|Δ DOY\| at low geographical distance (-1 SD) | 0.235 | 0.018 | [0.205, 0.264] | 1.00 | 1.004 | 1,490 | 780 |
| Simple slope | \|Δ DOY\| at high geographical distance (+1 SD) | 0.201 | 0.018 | [0.171, 0.230] | 1.00 | 1.001 | 1,250 | 1,097 |
| Main Effect | Intercept | 1.876 | 0.127 | [1.657, 2.079] | 1.00 | 1.002 | 114 | 290 |
| Cutpoint | Cutpoint 1 | -4.564 | 0.226 | [-4.971, -4.231] |  | 1.004 | 902 | 1,029 |
| Cutpoint | Cutpoint 2 | 2.025 | 0.030 | [1.976, 2.077] |  | 1.000 | 1,714 | 1,566 |
| Multilevel SD | City SD | 0.125 | 0.068 | [0.020, 0.242] |  | 1.010 | 87 | 341 |
| Multilevel SD | Site SD (Halle) | 0.874 | 0.135 | [0.693, 1.135] |  | 1.003 | 232 | 447 |
| Multilevel SD | Site SD (Hamburg) | 2.471 | 0.215 | [2.145, 2.854] |  | 1.009 | 133 | 460 |
| Multilevel SD | Site SD (Leipzig) | 1.584 | 0.127 | [1.395, 1.807] |  | 1.000 | 158 | 312 |

**Supplementary Table 11.** Sensitivity analysis of the Bayesian SEM for wasp community dissimilarity, including an interaction between geographic distance and temporal separation (absolute difference in day of year, |ΔDOY|). In addition to direct, total and mediated associations of urban intensity and environmental differences, the table reports the interaction coefficient and conditional simple slopes at the mean and at ±1 standard deviation (SD) of the interacting predictor. Conditional slopes describe fitted associations rather than repeated observations at individual sites. Estimates are reported as posterior medians, posterior standard deviations (SD), 90% credible intervals (CI90), and probabilities of direction (PD). R-hat and bulk and tail effective sample sizes (ESS) are provided as convergence and sampling diagnostics.

| **Type** | **Parameter** | **Median** | **SD** | **CI90** | **PD** | **Rhat** | **Bulk ESS** | **Tail ESS** |
| --- | --- | --- | --- | --- | --- | --- | --- | --- |
| Total effect | \|Δ Impervious cover\| | -0.005 | 0.012 | [-0.024, 0.015] | 0.66 | 1.001 | 1,715 | 1,526 |
| Direct effect | \|Δ Impervious cover\| | -0.011 | 0.012 | [-0.033, 0.009] | 0.82 | 1.002 | 1,464 | 1,471 |
| A-path | Urban intensity → \|Δ Temperature\| | -0.024 | 0.009 | [-0.040, -0.009] | 1.00 | 1.000 | 2,105 | 1,300 |
| A-path | Urban intensity → \|Δ Edge density\| | 0.045 | 0.007 | [0.033, 0.057] | 1.00 | 1.000 | 2,347 | 1,763 |
| A-path | Urban intensity → \|Δ Landscape diversity\| | 0.198 | 0.009 | [0.184, 0.212] | 1.00 | 1.000 | 2,228 | 1,438 |
| A-path | Urban intensity → \|Δ Managed green cover\| | 0.025 | 0.006 | [0.015, 0.034] | 1.00 | 1.000 | 2,668 | 1,521 |
| A-path | Urban intensity → \|Δ Seminatural cover\| | 0.149 | 0.006 | [0.138, 0.159] | 1.00 | 1.000 | 2,503 | 1,695 |
| B-path | \|Δ Temperature\| → Dissimilarity | -0.013 | 0.015 | [-0.036, 0.012] | 0.81 | 1.003 | 1,303 | 1,585 |
| B-path | \|Δ Edge density\| → Dissimilarity | 0.027 | 0.018 | [-0.001, 0.057] | 0.94 | 1.000 | 901 | 1,030 |
| B-path | \|Δ Landscape diversity\| → Dissimilarity | -0.003 | 0.015 | [-0.027, 0.020] | 0.58 | 1.003 | 1,003 | 1,425 |
| B-path | \|Δ Managed green cover\| → Dissimilarity | -0.005 | 0.020 | [-0.038, 0.028] | 0.59 | 1.004 | 705 | 925 |
| B-path | \|Δ Seminatural cover\| → Dissimilarity | 0.039 | 0.021 | [0.004, 0.073] | 0.97 | 1.000 | 958 | 1,502 |
| Control | D Geographical | 0.011 | 0.014 | [-0.012, 0.033] | 0.78 | 1.000 | 1,739 | 1,345 |
| Control | \|Δ DOY\| | 0.036 | 0.013 | [0.015, 0.059] | 1.00 | 1.003 | 1,657 | 1,237 |
| Control | \|Δ Floral richness\| | 0.025 | 0.014 | [0.001, 0.048] | 0.96 | 1.000 | 1,524 | 1,497 |
| Interaction | D Geographical x \|Δ DOY\| | -0.010 | 0.012 | [-0.029, 0.009] | 0.81 | 1.000 | 2,215 | 1,598 |
| Simple slope | D Geographical at mean DOY | 0.011 | 0.014 | [-0.012, 0.033] | 0.78 | 1.000 | 1,739 | 1,345 |
| Simple slope | D Geographical at low DOY (-1 SD) | 0.020 | 0.016 | [-0.006, 0.047] | 0.89 | 1.000 | 2,109 | 1,575 |
| Simple slope | D Geographical at high DOY (+1 SD) | 0.001 | 0.019 | [-0.032, 0.033] | 0.52 | 1.000 | 1,872 | 1,719 |
| Simple slope | \|Δ DOY\| at mean geographical distance | 0.036 | 0.013 | [0.015, 0.059] | 1.00 | 1.002 | 1,688 | 1,280 |
| Simple slope | \|Δ DOY\| at low geographical distance (-1 SD) | 0.047 | 0.017 | [0.020, 0.075] | 1.00 | 1.002 | 2,045 | 1,676 |
| Simple slope | \|Δ DOY\| at high geographical distance (+1 SD) | 0.027 | 0.018 | [-0.002, 0.056] | 0.94 | 1.001 | 1,902 | 1,583 |
| Main Effect | Intercept | 1.282 | 0.088 | [1.135, 1.417] | 1.00 | 1.003 | 246 | 693 |
| Cutpoint | Cutpoint 1 | -4.449 | 0.173 | [-4.746, -4.175] |  | 1.000 | 1,136 | 1,113 |
| Cutpoint | Cutpoint 2 | 0.737 | 0.029 | [0.691, 0.785] |  | 1.001 | 1,689 | 1,538 |
| Multilevel SD | City SD | 0.075 | 0.056 | [0.007, 0.189] |  | 1.006 | 252 | 665 |
| Multilevel SD | Site SD (Halle) | 0.958 | 0.153 | [0.748, 1.243] |  | 1.001 | 304 | 585 |
| Multilevel SD | Site SD (Hamburg) | 1.032 | 0.106 | [0.890, 1.232] |  | 1.000 | 264 | 545 |
| Multilevel SD | Site SD (Leipzig) | 1.003 | 0.102 | [0.863, 1.189] |  | 1.000 | 287 | 559 |

**Supplementary Table 12.** Sensitivity analysis of the Bayesian SEM for hoverfly community dissimilarity, including an interaction between geographic distance and temporal separation (absolute difference in day of year, |ΔDOY|). In addition to direct, total and mediated associations of urban intensity and environmental differences, the table reports the interaction coefficient and conditional simple slopes at the mean and at ±1 standard deviation (SD) of the interacting predictor. Conditional slopes describe fitted associations rather than repeated observations at individual sites. Estimates are reported as posterior medians, posterior standard deviations (SD), 90% credible intervals (CI90), and probabilities of direction (PD). R-hat and bulk and tail effective sample sizes (ESS) are provided as convergence and sampling diagnostics.

| **Type** | **Parameter** | **Median** | **SD** | **CI90** | **PD** | **Rhat** | **Bulk ESS** | **Tail ESS** |
| --- | --- | --- | --- | --- | --- | --- | --- | --- |
| Total effect | \|Δ Impervious cover\| | 0.022 | 0.025 | [-0.018, 0.064] | 0.82 | 1.000 | 1,294 | 510 |
| Direct effect | \|Δ Impervious cover\| | 0.021 | 0.026 | [-0.020, 0.064] | 0.80 | 1.000 | 1,159 | 613 |
| A-path | Urban intensity → \|Δ Temperature\| | 0.017 | 0.017 | [-0.010, 0.046] | 0.84 | 1.000 | 1,095 | 570 |
| A-path | Urban intensity → \|Δ Edge density\| | 0.042 | 0.012 | [0.022, 0.061] | 1.00 | 1.001 | 1,963 | 1,456 |
| A-path | Urban intensity → \|Δ Landscape diversity\| | 0.266 | 0.016 | [0.240, 0.293] | 1.00 | 1.000 | 1,755 | 1,305 |
| A-path | Urban intensity → \|Δ Managed green cover\| | 0.026 | 0.009 | [0.010, 0.041] | 1.00 | 1.001 | 2,391 | 1,431 |
| A-path | Urban intensity → \|Δ Seminatural cover\| | 0.254 | 0.015 | [0.231, 0.279] | 1.00 | 1.000 | 1,483 | 1,273 |
| B-path | \|Δ Temperature\| → Dissimilarity | 0.010 | 0.028 | [-0.036, 0.054] | 0.65 | 1.001 | 1,596 | 1,312 |
| B-path | \|Δ Edge density\| → Dissimilarity | 0.012 | 0.045 | [-0.064, 0.084] | 0.60 | 1.000 | 1,048 | 1,352 |
| B-path | \|Δ Landscape diversity\| → Dissimilarity | -0.036 | 0.029 | [-0.083, 0.011] | 0.90 | 1.000 | 1,362 | 1,353 |
| B-path | \|Δ Managed green cover\| → Dissimilarity | -0.046 | 0.047 | [-0.126, 0.031] | 0.85 | 1.000 | 726 | 963 |
| B-path | \|Δ Seminatural cover\| → Dissimilarity | 0.039 | 0.032 | [-0.015, 0.092] | 0.89 | 1.001 | 1,069 | 1,016 |
| Control | D Geographical | 0.001 | 0.027 | [-0.043, 0.046] | 0.52 | 1.001 | 1,115 | 1,207 |
| Control | \|Δ DOY\| | 0.159 | 0.031 | [0.109, 0.210] | 1.00 | 1.001 | 1,065 | 1,093 |
| Control | \|Δ Floral richness\| | -0.014 | 0.030 | [-0.063, 0.036] | 0.67 | 1.003 | 967 | 924 |
| Interaction | D Geographical x \|Δ DOY\| | -0.059 | 0.025 | [-0.099, -0.018] | 0.99 | 1.002 | 1,414 | 1,278 |
| Simple slope | D Geographical at mean DOY | 0.001 | 0.027 | [-0.043, 0.046] | 0.52 | 1.001 | 1,115 | 1,207 |
| Simple slope | D Geographical at low DOY (-1 SD) | 0.060 | 0.029 | [0.013, 0.109] | 0.98 | 1.000 | 1,970 | 1,213 |
| Simple slope | D Geographical at high DOY (+1 SD) | -0.057 | 0.043 | [-0.127, 0.017] | 0.90 | 1.002 | 1,076 | 1,025 |
| Simple slope | \|Δ DOY\| at mean geographical distance | 0.159 | 0.031 | [0.109, 0.210] | 1.00 | 1.003 | 1,076 | 1,108 |
| Simple slope | \|Δ DOY\| at low geographical distance (-1 SD) | 0.218 | 0.043 | [0.144, 0.286] | 1.00 | 1.005 | 1,040 | 1,009 |
| Simple slope | \|Δ DOY\| at high geographical distance (+1 SD) | 0.100 | 0.036 | [0.041, 0.161] | 1.00 | 1.001 | 1,566 | 1,272 |
| Main Effect | Intercept | 1.051 | 0.136 | [0.843, 1.288] | 1.00 | 1.013 | 189 | 653 |
| Cutpoint | Cutpoint 1 | -3.007 | 0.125 | [-3.218, -2.808] |  | 1.000 | 1,207 | 1,297 |
| Cutpoint | Cutpoint 2 | 0.191 | 0.060 | [0.095, 0.293] |  | 1.000 | 1,736 | 1,799 |
| Multilevel SD | City SD | 0.059 | 0.054 | [0.005, 0.170] |  | 1.001 | 713 | 676 |
| Multilevel SD | Site SD (Halle) | 0.297 | 0.324 | [0.028, 0.941] |  | 1.002 | 592 | 755 |
| Multilevel SD | Site SD (Hamburg) | 1.520 | 0.195 | [1.243, 1.885] |  | 1.002 | 242 | 341 |
| Multilevel SD | Site SD (Leipzig) | 1.521 | 0.229 | [1.199, 1.938] |  | 1.001 | 268 | 721 |

**Supplementary Table 13.** Bayesian SEM estimates for community-weighted mean (CWM) trait composition in bee communities. A-paths describe associations between urban intensity (impervious surface cover) and landscape mediators; B-paths describe associations of those mediators with individual CWM traits. Direct and total urban-intensity associations, local habitat covariates, intercepts, Gaussian-process (GP) standard deviations, city-level variation and residual correlations are reported where included in the fitted model. Estimates are reported as posterior medians, posterior standard deviations (SD), 90% credible intervals (CI90), and probabilities of direction (PD). R-hat and bulk and tail effective sample sizes (ESS) are provided as convergence and sampling diagnostics.

| **Type** | **Parameter** | **Median** | **SD** | **CI90** | **PD** | **Rhat** | **Bulk ESS** | **Tail ESS** |
| --- | --- | --- | --- | --- | --- | --- | --- | --- |
| A-path | Urban intensity → Temperature | 0.005 | 0.057 | [-0.090, 0.098] | 0.54 | 1.001 | 13,650 | 5,986 |
| A-path | Urban intensity → Edge density | 0.188 | 0.061 | [0.089, 0.290] | 1.00 | 1.000 | 11,587 | 6,720 |
| A-path | Urban intensity → Landscape diversity | -0.354 | 0.061 | [-0.454, -0.252] | 1.00 | 1.000 | 12,796 | 5,880 |
| A-path | Urban intensity → Managed green cover | -0.160 | 0.066 | [-0.269, -0.053] | 0.99 | 1.001 | 14,347 | 6,230 |
| A-path | Urban intensity → Seminatural cover | -0.516 | 0.055 | [-0.608, -0.429] | 1.00 | 1.000 | 12,200 | 6,564 |
| B-path | Temperature → Body size | -0.038 | 0.042 | [-0.109, 0.027] | 0.84 | 1.000 | 6,020 | 5,061 |
| B-path | Edge density → Body size | -0.005 | 0.093 | [-0.150, 0.148] | 0.53 | 1.000 | 4,577 | 3,305 |
| B-path | Landscape diversity → Body size | 0.004 | 0.094 | [-0.147, 0.146] | 0.52 | 1.000 | 3,895 | 2,460 |
| B-path | Managed green cover → Body size | -0.006 | 0.084 | [-0.136, 0.122] | 0.54 | 1.000 | 3,867 | 2,030 |
| B-path | Seminatural cover → Body size | -0.025 | 0.084 | [-0.161, 0.111] | 0.63 | 1.000 | 4,625 | 4,070 |
| Direct effect | Urban intensity → Body size | -0.028 | 0.065 | [-0.128, 0.077] | 0.69 | 1.000 | 3,039 | 2,185 |
| Total effect | Urban intensity → Body size | -0.015 | 0.011 | [-0.034, 0.003] | 0.92 |  |  |  |
| Control | Floral richness → Body size | -0.003 | 0.013 | [-0.025, 0.019] | 0.58 | 1.000 | 12,953 | 6,339 |
| Control | Bare soil → Body size | 0.010 | 0.013 | [-0.011, 0.031] | 0.79 | 1.000 | 12,845 | 6,331 |
| B-path | Temperature → Ground-nesting | -0.001 | 0.052 | [-0.082, 0.083] | 0.51 | 1.000 | 7,170 | 5,450 |
| B-path | Edge density → Ground-nesting | -0.032 | 0.129 | [-0.239, 0.177] | 0.61 | 1.000 | 5,517 | 4,623 |
| B-path | Landscape diversity → Ground-nesting | 0.034 | 0.123 | [-0.167, 0.233] | 0.62 | 1.000 | 5,254 | 3,709 |
| B-path | Managed green cover → Ground-nesting | 0.028 | 0.116 | [-0.161, 0.217] | 0.60 | 1.001 | 5,130 | 3,447 |
| B-path | Seminatural cover → Ground-nesting | -0.011 | 0.118 | [-0.190, 0.188] | 0.54 | 1.000 | 4,047 | 3,488 |
| Direct effect | Urban intensity → Ground-nesting | 0.047 | 0.088 | [-0.086, 0.195] | 0.73 | 1.000 | 4,106 | 4,133 |
| Total effect | Urban intensity → Ground-nesting | 0.030 | 0.016 | [0.004, 0.057] | 0.97 |  |  |  |
| Control | Floral richness → Ground-nesting | -0.001 | 0.019 | [-0.031, 0.030] | 0.52 | 1.000 | 11,611 | 6,911 |
| Control | Bare soil → Ground-nesting | -0.015 | 0.018 | [-0.045, 0.014] | 0.80 | 1.001 | 12,294 | 6,837 |
| B-path | Temperature → Polylectic | -0.005 | 0.053 | [-0.092, 0.078] | 0.54 | 1.000 | 6,295 | 5,086 |
| B-path | Edge density → Polylectic | -0.011 | 0.106 | [-0.173, 0.160] | 0.55 | 1.000 | 5,024 | 3,438 |
| B-path | Landscape diversity → Polylectic | 0.002 | 0.103 | [-0.163, 0.164] | 0.51 | 1.000 | 4,776 | 3,631 |
| B-path | Managed green cover → Polylectic | -0.006 | 0.091 | [-0.153, 0.136] | 0.53 | 1.000 | 4,716 | 3,145 |
| B-path | Seminatural cover → Polylectic | -0.058 | 0.105 | [-0.226, 0.100] | 0.74 | 1.000 | 3,367 | 2,801 |
| Direct effect | Urban intensity → Polylectic | -0.005 | 0.077 | [-0.134, 0.115] | 0.53 | 1.001 | 3,820 | 3,895 |
| Total effect | Urban intensity → Polylectic | 0.022 | 0.013 | [0.003, 0.043] | 0.97 |  |  |  |
| Control | Floral richness → Polylectic | -0.029 | 0.015 | [-0.054, -0.004] | 0.97 | 1.000 | 11,220 | 6,341 |
| Control | Bare soil → Polylectic | -0.001 | 0.014 | [-0.024, 0.022] | 0.53 | 1.000 | 13,548 | 6,341 |
| B-path | Temperature → Social | 0.040 | 0.086 | [-0.099, 0.176] | 0.69 | 1.001 | 5,156 | 4,961 |
| B-path | Edge density → Social | -0.040 | 0.176 | [-0.331, 0.238] | 0.60 | 1.000 | 5,607 | 3,946 |
| B-path | Landscape diversity → Social | 0.059 | 0.171 | [-0.215, 0.338] | 0.66 | 1.000 | 4,001 | 3,201 |
| B-path | Managed green cover → Social | 0.002 | 0.156 | [-0.233, 0.253] | 0.51 | 1.000 | 5,473 | 4,514 |
| B-path | Seminatural cover → Social | 0.013 | 0.156 | [-0.244, 0.253] | 0.54 | 1.000 | 3,347 | 3,621 |
| Direct effect | Urban intensity → Social | 0.018 | 0.119 | [-0.180, 0.202] | 0.57 | 1.000 | 2,873 | 2,728 |
| Total effect | Urban intensity → Social | -0.018 | 0.022 | [-0.055, 0.016] | 0.80 |  |  |  |
| Control | Floral richness → Social | -0.010 | 0.025 | [-0.052, 0.030] | 0.66 | 1.000 | 10,698 | 6,641 |
| Control | Bare soil → Social | -0.005 | 0.024 | [-0.044, 0.034] | 0.58 | 1.000 | 11,441 | 6,018 |
| B-path | Temperature → Parasitic | -0.028 | 0.027 | [-0.070, 0.016] | 0.87 | 1.000 | 6,772 | 4,730 |
| B-path | Edge density → Parasitic | 0.000 | 0.071 | [-0.115, 0.118] | 0.50 | 1.000 | 5,063 | 4,126 |
| B-path | Landscape diversity → Parasitic | 0.003 | 0.067 | [-0.105, 0.113] | 0.52 | 1.000 | 4,758 | 4,206 |
| B-path | Managed green cover → Parasitic | -0.004 | 0.064 | [-0.107, 0.095] | 0.53 | 1.000 | 5,207 | 4,340 |
| B-path | Seminatural cover → Parasitic | -0.004 | 0.064 | [-0.109, 0.096] | 0.54 | 1.000 | 3,640 | 3,229 |
| Direct effect | Urban intensity → Parasitic | -0.016 | 0.048 | [-0.095, 0.061] | 0.66 | 1.000 | 3,403 | 3,504 |
| Total effect | Urban intensity → Parasitic | -0.013 | 0.009 | [-0.028, 0.001] | 0.94 |  |  |  |
| Control | Floral richness → Parasitic | -0.030 | 0.010 | [-0.047, -0.014] | 1.00 | 1.000 | 13,252 | 6,072 |
| Control | Bare soil → Parasitic | -0.022 | 0.010 | [-0.038, -0.006] | 0.99 | 1.000 | 11,727 | 6,549 |
| Intercept | Intercept (Temperature) | -0.151 | 0.840 | [-1.508, 1.177] |  | 1.001 | 5,301 | 4,832 |
| Intercept | Intercept (Edge density) | 0.041 | 0.369 | [-0.482, 0.530] |  | 1.000 | 4,591 | 3,988 |
| Intercept | Intercept (Landscape diversity) | -0.069 | 0.381 | [-0.542, 0.520] |  | 1.001 | 3,828 | 3,178 |
| Intercept | Intercept (Managed green cover) | 0.022 | 0.259 | [-0.336, 0.332] |  | 1.001 | 4,818 | 3,235 |
| Intercept | Intercept (Seminatural cover) | 0.191 | 0.710 | [-0.899, 1.291] |  | 1.001 | 3,993 | 4,293 |
| Intercept | Intercept (Body size) | 0.792 | 0.289 | [0.381, 1.152] |  | 1.001 | 3,618 | 2,506 |
| Intercept | Intercept (Ground-nesting) | 0.863 | 0.316 | [0.428, 1.262] |  | 1.001 | 4,598 | 3,207 |
| Intercept | Intercept (Polylectic) | 0.876 | 0.376 | [0.325, 1.408] |  | 1.001 | 4,608 | 2,962 |
| Intercept | Intercept (Social) | 0.729 | 0.436 | [0.177, 1.414] |  | 1.001 | 4,126 | 2,699 |
| Intercept | Intercept (Parasitic) | 0.029 | 0.196 | [-0.191, 0.272] |  | 1.001 | 3,966 | 2,475 |
| GP SD | GP (DOY) SD – Temperature | 1.491 | 0.832 | [0.730, 3.287] |  | 1.000 | 5,689 | 5,549 |
| GP SD | GP (DOY) SD – Body size | 0.077 | 0.305 | [0.015, 0.345] |  | 1.001 | 2,783 | 2,517 |
| GP SD | GP (Spatial) SD – Body size | 0.178 | 0.448 | [0.017, 0.919] |  | 1.001 | 5,608 | 5,922 |
| GP SD | GP (DOY) SD – Ground-nesting | 0.071 | 0.267 | [0.008, 0.306] |  | 1.001 | 3,839 | 4,030 |
| GP SD | GP (Spatial) SD – Ground-nesting | 0.228 | 0.530 | [0.018, 1.246] |  | 1.000 | 4,688 | 4,933 |
| GP SD | GP (DOY) SD – Polylectic | 0.113 | 0.295 | [0.032, 0.410] |  | 1.001 | 2,982 | 2,941 |
| GP SD | GP (Spatial) SD – Polylectic | 0.589 | 0.583 | [0.145, 1.823] |  | 1.002 | 5,057 | 4,251 |
| GP SD | GP (DOY) SD – Social | 0.186 | 0.491 | [0.058, 0.900] |  | 1.000 | 3,544 | 2,751 |
| GP SD | GP (Spatial) SD – Social | 0.330 | 0.635 | [0.027, 1.691] |  | 1.001 | 5,112 | 5,145 |
| GP SD | GP (DOY) SD – Parasitic | 0.024 | 0.231 | [0.002, 0.144] |  | 1.000 | 4,152 | 3,299 |
| GP SD | GP (Spatial) SD – Parasitic | 0.129 | 0.481 | [0.010, 0.846] |  | 1.002 | 3,817 | 3,364 |
| Multilevel SD | City SD – Temperature | 0.852 | 0.807 | [0.358, 2.673] |  | 1.000 | 6,483 | 5,912 |
| Multilevel SD | City SD – Edge density | 0.287 | 0.551 | [0.041, 1.465] |  | 1.001 | 2,846 | 4,019 |
| Multilevel SD | City SD – Landscape diversity | 0.305 | 0.560 | [0.051, 1.505] |  | 1.001 | 3,236 | 4,025 |
| Multilevel SD | City SD – Managed green cover | 0.157 | 0.438 | [0.014, 1.036] |  | 1.000 | 3,200 | 4,549 |
| Multilevel SD | City SD – Seminatural cover | 0.894 | 0.851 | [0.387, 2.754] |  | 1.000 | 6,557 | 5,376 |
| Multilevel SD | City SD – Body size | 0.111 | 0.404 | [0.009, 0.949] |  | 1.000 | 3,942 | 3,439 |
| Multilevel SD | City SD – Ground-nesting | 0.124 | 0.435 | [0.009, 1.067] |  | 1.001 | 4,214 | 4,161 |
| Multilevel SD | City SD – Polylectic | 0.188 | 0.480 | [0.015, 1.274] |  | 1.001 | 3,998 | 4,699 |
| Multilevel SD | City SD – Social | 0.178 | 0.534 | [0.013, 1.371] |  | 1.001 | 4,246 | 4,869 |
| Multilevel SD | City SD – Parasitic | 0.064 | 0.293 | [0.004, 0.602] |  | 1.000 | 3,352 | 3,139 |
| Residual correlation | Temperature ↔ Edge density | 0.009 | 0.067 | [-0.101, 0.120] |  | 1.000 | 12,813 | 6,040 |
| Residual correlation | Temperature ↔ Landscape diversity | 0.091 | 0.066 | [-0.021, 0.197] |  | 1.001 | 13,192 | 6,683 |
| Residual correlation | Edge density ↔ Landscape diversity | 0.423 | 0.055 | [0.328, 0.509] |  | 1.002 | 12,349 | 6,450 |
| Residual correlation | Temperature ↔ Managed green cover | 0.039 | 0.066 | [-0.069, 0.145] |  | 1.000 | 12,133 | 6,281 |
| Residual correlation | Edge density ↔ Managed green cover | -0.078 | 0.066 | [-0.184, 0.032] |  | 1.001 | 13,130 | 6,469 |
| Residual correlation | Landscape diversity ↔ Managed green cover | 0.035 | 0.065 | [-0.073, 0.140] |  | 1.000 | 12,957 | 6,326 |
| Residual correlation | Temperature ↔ Seminatural cover | -0.189 | 0.065 | [-0.294, -0.080] |  | 1.000 | 11,922 | 6,616 |
| Residual correlation | Edge density ↔ Seminatural cover | -0.121 | 0.064 | [-0.227, -0.014] |  | 1.000 | 11,918 | 5,988 |
| Residual correlation | Landscape diversity ↔ Seminatural cover | -0.173 | 0.063 | [-0.277, -0.067] |  | 1.000 | 13,046 | 6,938 |
| Residual correlation | Managed green cover ↔ Seminatural cover | -0.303 | 0.060 | [-0.395, -0.201] |  | 1.000 | 11,593 | 6,204 |
| Residual correlation | Temperature ↔ Body size | 0.127 | 0.168 | [-0.150, 0.400] |  | 1.001 | 6,028 | 4,825 |
| Residual correlation | Edge density ↔ Body size | -0.020 | 0.315 | [-0.545, 0.497] |  | 1.000 | 8,193 | 4,797 |
| Residual correlation | Landscape diversity ↔ Body size | 0.014 | 0.320 | [-0.516, 0.539] |  | 1.000 | 6,376 | 4,264 |
| Residual correlation | Managed green cover ↔ Body size | 0.003 | 0.309 | [-0.506, 0.511] |  | 1.002 | 5,798 | 3,257 |
| Residual correlation | Seminatural cover ↔ Body size | 0.047 | 0.278 | [-0.423, 0.502] |  | 1.000 | 6,103 | 5,261 |
| Residual correlation | Temperature ↔ Ground-nesting | -0.010 | 0.152 | [-0.258, 0.245] |  | 1.000 | 6,462 | 5,766 |
| Residual correlation | Edge density ↔ Ground-nesting | -0.014 | 0.310 | [-0.527, 0.507] |  | 1.000 | 7,067 | 5,038 |
| Residual correlation | Landscape diversity ↔ Ground-nesting | 0.006 | 0.307 | [-0.502, 0.510] |  | 1.000 | 6,536 | 4,786 |
| Residual correlation | Managed green cover ↔ Ground-nesting | -0.005 | 0.316 | [-0.523, 0.525] |  | 1.001 | 6,424 | 4,793 |
| Residual correlation | Seminatural cover ↔ Ground-nesting | 0.036 | 0.274 | [-0.441, 0.462] |  | 1.001 | 4,817 | 4,746 |
| Residual correlation | Body size ↔ Ground-nesting | -0.169 | 0.195 | [-0.453, 0.192] |  | 1.001 | 4,528 | 5,163 |
| Residual correlation | Temperature ↔ Polylectic | -0.043 | 0.187 | [-0.342, 0.272] |  | 1.001 | 6,744 | 5,350 |
| Residual correlation | Edge density ↔ Polylectic | 0.001 | 0.314 | [-0.527, 0.509] |  | 1.001 | 7,284 | 4,957 |
| Residual correlation | Landscape diversity ↔ Polylectic | 0.013 | 0.315 | [-0.507, 0.536] |  | 1.002 | 7,343 | 5,454 |
| Residual correlation | Managed green cover ↔ Polylectic | 0.001 | 0.308 | [-0.510, 0.509] |  | 1.000 | 6,750 | 4,713 |
| Residual correlation | Seminatural cover ↔ Polylectic | 0.036 | 0.294 | [-0.450, 0.515] |  | 1.001 | 4,991 | 4,256 |
| Residual correlation | Body size ↔ Polylectic | -0.094 | 0.198 | [-0.396, 0.255] |  | 1.000 | 4,404 | 5,236 |
| Residual correlation | Ground-nesting ↔ Polylectic | 0.100 | 0.196 | [-0.242, 0.401] |  | 1.000 | 4,790 | 5,605 |
| Residual correlation | Temperature ↔ Social | -0.123 | 0.175 | [-0.401, 0.169] |  | 1.001 | 5,337 | 5,267 |
| Residual correlation | Edge density ↔ Social | 0.016 | 0.311 | [-0.493, 0.533] |  | 1.000 | 6,918 | 4,707 |
| Residual correlation | Landscape diversity ↔ Social | -0.011 | 0.311 | [-0.522, 0.496] |  | 1.001 | 5,587 | 4,595 |
| Residual correlation | Managed green cover ↔ Social | -0.002 | 0.308 | [-0.514, 0.504] |  | 1.000 | 7,080 | 5,036 |
| Residual correlation | Seminatural cover ↔ Social | -0.072 | 0.267 | [-0.488, 0.395] |  | 1.000 | 4,652 | 4,130 |
| Residual correlation | Body size ↔ Social | -0.010 | 0.196 | [-0.338, 0.318] |  | 1.001 | 4,507 | 5,348 |
| Residual correlation | Ground-nesting ↔ Social | 0.201 | 0.192 | [-0.156, 0.470] |  | 1.000 | 4,022 | 5,180 |
| Residual correlation | Polylectic ↔ Social | 0.092 | 0.194 | [-0.255, 0.389] |  | 1.000 | 4,516 | 4,691 |
| Residual correlation | Temperature ↔ Parasitic | 0.179 | 0.147 | [-0.074, 0.400] |  | 1.000 | 6,129 | 5,164 |
| Residual correlation | Edge density ↔ Parasitic | 0.004 | 0.312 | [-0.514, 0.514] |  | 1.001 | 6,673 | 4,786 |
| Residual correlation | Landscape diversity ↔ Parasitic | 0.000 | 0.308 | [-0.510, 0.504] |  | 1.000 | 6,492 | 4,811 |
| Residual correlation | Managed green cover ↔ Parasitic | -0.003 | 0.308 | [-0.498, 0.519] |  | 1.000 | 6,532 | 4,782 |
| Residual correlation | Seminatural cover ↔ Parasitic | -0.027 | 0.268 | [-0.458, 0.433] |  | 1.001 | 4,875 | 4,889 |
| Residual correlation | Body size ↔ Parasitic | -0.040 | 0.191 | [-0.348, 0.287] |  | 1.000 | 4,533 | 5,395 |
| Residual correlation | Ground-nesting ↔ Parasitic | 0.065 | 0.188 | [-0.259, 0.361] |  | 1.001 | 4,686 | 5,681 |
| Residual correlation | Polylectic ↔ Parasitic | 0.020 | 0.193 | [-0.300, 0.341] |  | 1.001 | 4,627 | 5,795 |
| Residual correlation | Social ↔ Parasitic | -0.277 | 0.195 | [-0.544, 0.092] |  | 1.001 | 4,395 | 5,832 |

**Supplementary Table 14.** Bayesian SEM estimates for community-weighted mean (CWM) trait composition in wasp communities. A-paths describe associations between urban intensity (impervious surface cover) and landscape mediators; B-paths describe associations of those mediators with individual CWM traits. Direct and total urban-intensity associations, local habitat covariates, intercepts, Gaussian-process (GP) standard deviations, city-level variation and residual correlations are reported where included in the fitted model. Estimates are reported as posterior medians, posterior standard deviations (SD), 90% credible intervals (CI90), and probabilities of direction (PD). R-hat and bulk and tail effective sample sizes (ESS) are provided as convergence and sampling diagnostics.

| **Type** | **Parameter** | **Median** | **SD** | **CI90** | **PD** | **Rhat** | **Bulk ESS** | **Tail ESS** |
| --- | --- | --- | --- | --- | --- | --- | --- | --- |
| A-path | Urban intensity → Temperature | 0.062 | 0.060 | [-0.035, 0.160] | 0.85 | 1.000 | 14,511 | 6,395 |
| A-path | Urban intensity → Edge density | 0.247 | 0.072 | [0.128, 0.364] | 1.00 | 1.000 | 13,988 | 6,749 |
| A-path | Urban intensity → Landscape diversity | -0.378 | 0.065 | [-0.486, -0.272] | 1.00 | 1.000 | 12,677 | 6,662 |
| A-path | Urban intensity → Managed green cover | -0.117 | 0.070 | [-0.231, -0.002] | 0.95 | 1.000 | 14,126 | 5,853 |
| A-path | Urban intensity → Seminatural cover | -0.453 | 0.050 | [-0.535, -0.370] | 1.00 | 1.000 | 12,060 | 7,059 |
| B-path | Temperature → Body size | 0.105 | 0.083 | [-0.029, 0.242] | 0.91 | 1.000 | 3,363 | 4,025 |
| B-path | Edge density → Body size | -0.039 | 0.140 | [-0.266, 0.190] | 0.62 | 1.000 | 4,560 | 4,277 |
| B-path | Landscape diversity → Body size | -0.021 | 0.154 | [-0.275, 0.217] | 0.56 | 1.000 | 4,370 | 3,876 |
| B-path | Managed green cover → Body size | -0.025 | 0.146 | [-0.265, 0.207] | 0.58 | 1.000 | 4,412 | 3,690 |
| B-path | Seminatural cover → Body size | -0.005 | 0.151 | [-0.250, 0.224] | 0.52 | 1.000 | 3,430 | 3,113 |
| Direct effect | Urban intensity → Body size | 0.025 | 0.104 | [-0.145, 0.186] | 0.60 | 1.000 | 3,229 | 2,768 |
| Total effect | Urban intensity → Body size | 0.037 | 0.019 | [0.005, 0.068] | 0.97 |  |  |  |
| Control | Floral richness → Body size | 0.023 | 0.020 | [-0.009, 0.057] | 0.88 | 1.000 | 8,816 | 6,781 |
| B-path | Temperature → Ground-nesting | 0.072 | 0.070 | [-0.041, 0.184] | 0.87 | 1.000 | 6,961 | 4,903 |
| B-path | Edge density → Ground-nesting | 0.004 | 0.192 | [-0.296, 0.318] | 0.51 | 1.000 | 5,230 | 4,107 |
| B-path | Landscape diversity → Ground-nesting | -0.038 | 0.212 | [-0.386, 0.294] | 0.58 | 1.001 | 4,272 | 3,807 |
| B-path | Managed green cover → Ground-nesting | -0.021 | 0.192 | [-0.332, 0.291] | 0.54 | 1.000 | 5,626 | 4,874 |
| B-path | Seminatural cover → Ground-nesting | -0.070 | 0.206 | [-0.394, 0.270] | 0.65 | 1.000 | 3,948 | 4,043 |
| Direct effect | Urban intensity → Ground-nesting | -0.019 | 0.147 | [-0.258, 0.222] | 0.56 | 1.000 | 3,456 | 4,165 |
| Total effect | Urban intensity → Ground-nesting | 0.036 | 0.027 | [-0.009, 0.080] | 0.91 |  |  |  |
| Control | Floral richness → Ground-nesting | -0.025 | 0.029 | [-0.072, 0.024] | 0.80 | 1.001 | 14,899 | 5,996 |
| B-path | Temperature → Social | 0.070 | 0.054 | [-0.022, 0.155] | 0.90 | 1.000 | 5,492 | 5,703 |
| B-path | Edge density → Social | -0.032 | 0.136 | [-0.246, 0.186] | 0.61 | 1.000 | 5,202 | 3,619 |
| B-path | Landscape diversity → Social | -0.019 | 0.143 | [-0.250, 0.210] | 0.56 | 1.000 | 4,807 | 4,737 |
| B-path | Managed green cover → Social | -0.016 | 0.136 | [-0.239, 0.202] | 0.56 | 1.000 | 5,296 | 4,329 |
| B-path | Seminatural cover → Social | -0.043 | 0.137 | [-0.256, 0.186] | 0.63 | 1.000 | 4,220 | 4,388 |
| Direct effect | Urban intensity → Social | 0.031 | 0.096 | [-0.123, 0.188] | 0.65 | 1.000 | 3,937 | 3,870 |
| Total effect | Urban intensity → Social | 0.055 | 0.019 | [0.023, 0.087] | 1.00 |  |  |  |
| Control | Floral richness → Social | 0.021 | 0.020 | [-0.012, 0.054] | 0.86 | 1.001 | 8,375 | 6,624 |
| B-path | Temperature → Parasitic | -0.088 | 0.081 | [-0.215, 0.045] | 0.88 | 1.000 | 6,008 | 4,735 |
| B-path | Edge density → Parasitic | -0.005 | 0.183 | [-0.301, 0.287] | 0.51 | 1.000 | 5,419 | 4,747 |
| B-path | Landscape diversity → Parasitic | 0.028 | 0.199 | [-0.293, 0.345] | 0.57 | 1.000 | 4,791 | 4,287 |
| B-path | Managed green cover → Parasitic | 0.016 | 0.189 | [-0.279, 0.327] | 0.54 | 1.001 | 4,850 | 4,267 |
| B-path | Seminatural cover → Parasitic | 0.028 | 0.213 | [-0.294, 0.382] | 0.56 | 1.001 | 3,799 | 3,668 |
| Direct effect | Urban intensity → Parasitic | 0.034 | 0.144 | [-0.195, 0.269] | 0.61 | 1.000 | 3,686 | 4,258 |
| Total effect | Urban intensity → Parasitic | 0.001 | 0.027 | [-0.043, 0.045] | 0.52 |  |  |  |
| Control | Floral richness → Parasitic | -0.047 | 0.030 | [-0.096, 0.003] | 0.94 | 1.000 | 11,912 | 6,370 |
| Intercept | Intercept (Temperature) | -0.260 | 0.999 | [-1.880, 1.302] |  | 1.001 | 6,295 | 5,475 |
| Intercept | Intercept (Edge density) | 0.077 | 0.489 | [-0.562, 0.634] |  | 1.001 | 3,323 | 2,073 |
| Intercept | Intercept (Landscape diversity) | 0.029 | 0.405 | [-0.503, 0.581] |  | 1.001 | 3,445 | 2,589 |
| Intercept | Intercept (Managed green cover) | -0.020 | 0.320 | [-0.426, 0.381] |  | 1.000 | 3,914 | 2,591 |
| Intercept | Intercept (Seminatural cover) | 0.175 | 0.678 | [-0.951, 1.171] |  | 1.000 | 4,098 | 4,432 |
| Intercept | Intercept (Body size) | 0.752 | 0.351 | [0.252, 1.241] |  | 1.003 | 4,429 | 2,274 |
| Intercept | Intercept (Ground-nesting) | 0.500 | 0.421 | [-0.063, 1.121] |  | 1.001 | 4,395 | 3,594 |
| Intercept | Intercept (Social) | 0.150 | 0.330 | [-0.287, 0.571] |  | 1.000 | 3,940 | 2,881 |
| Intercept | Intercept (Parasitic) | 0.354 | 0.448 | [-0.369, 0.999] |  | 1.001 | 5,114 | 4,166 |
| GP SD | GP (DOY) SD – Temperature | 2.135 | 1.090 | [1.100, 4.433] |  | 1.000 | 6,018 | 5,715 |
| GP SD | GP (DOY) SD – Body size | 0.302 | 0.437 | [0.068, 1.079] |  | 1.002 | 2,643 | 2,981 |
| GP SD | GP (Spatial) SD – Body size | 0.175 | 0.556 | [0.016, 0.946] |  | 1.001 | 5,314 | 3,928 |
| GP SD | GP (DOY) SD – Ground-nesting | 0.103 | 0.387 | [0.009, 0.598] |  | 1.001 | 3,207 | 3,473 |
| GP SD | GP (Spatial) SD – Ground-nesting | 0.345 | 0.638 | [0.030, 1.656] |  | 1.000 | 6,228 | 5,452 |
| GP SD | GP (DOY) SD – Social | 0.132 | 0.384 | [0.027, 0.614] |  | 1.001 | 3,613 | 3,436 |
| GP SD | GP (Spatial) SD – Social | 0.160 | 0.433 | [0.013, 0.904] |  | 1.000 | 5,676 | 5,484 |
| GP SD | GP (DOY) SD – Parasitic | 0.163 | 0.393 | [0.017, 0.756] |  | 1.002 | 2,933 | 4,155 |
| GP SD | GP (Spatial) SD – Parasitic | 0.615 | 0.754 | [0.062, 2.271] |  | 1.000 | 4,223 | 4,324 |
| Multilevel SD | City SD – Temperature | 0.886 | 0.841 | [0.378, 2.755] |  | 1.000 | 5,526 | 6,490 |
| Multilevel SD | City SD – Edge density | 0.363 | 0.644 | [0.074, 1.748] |  | 1.001 | 2,729 | 2,757 |
| Multilevel SD | City SD – Landscape diversity | 0.313 | 0.608 | [0.054, 1.608] |  | 1.002 | 2,943 | 2,668 |
| Multilevel SD | City SD – Managed green cover | 0.206 | 0.488 | [0.019, 1.271] |  | 1.000 | 2,764 | 2,421 |
| Multilevel SD | City SD – Seminatural cover | 0.886 | 0.847 | [0.372, 2.762] |  | 1.000 | 6,144 | 4,875 |
| Multilevel SD | City SD – Body size | 0.128 | 0.419 | [0.010, 1.002] |  | 1.002 | 4,009 | 3,933 |
| Multilevel SD | City SD – Ground-nesting | 0.220 | 0.554 | [0.018, 1.401] |  | 1.001 | 3,880 | 4,913 |
| Multilevel SD | City SD – Social | 0.123 | 0.421 | [0.009, 1.039] |  | 1.000 | 4,142 | 3,467 |
| Multilevel SD | City SD – Parasitic | 0.231 | 0.534 | [0.018, 1.398] |  | 1.000 | 4,562 | 5,442 |
| Residual correlation | Temperature ↔ Edge density | -0.036 | 0.068 | [-0.150, 0.075] |  | 1.000 | 12,890 | 6,408 |
| Residual correlation | Temperature ↔ Landscape diversity | 0.030 | 0.069 | [-0.083, 0.141] |  | 1.001 | 13,131 | 6,953 |
| Residual correlation | Edge density ↔ Landscape diversity | 0.419 | 0.057 | [0.322, 0.509] |  | 1.000 | 11,137 | 5,858 |
| Residual correlation | Temperature ↔ Managed green cover | 0.080 | 0.068 | [-0.032, 0.194] |  | 1.000 | 13,775 | 6,245 |
| Residual correlation | Edge density ↔ Managed green cover | -0.115 | 0.065 | [-0.221, -0.004] |  | 1.000 | 13,767 | 5,829 |
| Residual correlation | Landscape diversity ↔ Managed green cover | 0.016 | 0.068 | [-0.093, 0.127] |  | 1.000 | 14,381 | 5,899 |
| Residual correlation | Temperature ↔ Seminatural cover | -0.222 | 0.065 | [-0.326, -0.112] |  | 1.000 | 13,226 | 6,515 |
| Residual correlation | Edge density ↔ Seminatural cover | -0.104 | 0.066 | [-0.210, 0.006] |  | 1.000 | 12,510 | 5,875 |
| Residual correlation | Landscape diversity ↔ Seminatural cover | -0.182 | 0.064 | [-0.284, -0.074] |  | 1.000 | 12,769 | 6,043 |
| Residual correlation | Managed green cover ↔ Seminatural cover | -0.315 | 0.060 | [-0.409, -0.214] |  | 1.000 | 13,944 | 6,651 |
| Residual correlation | Temperature ↔ Body size | -0.211 | 0.187 | [-0.501, 0.118] |  | 1.001 | 3,810 | 4,238 |
| Residual correlation | Edge density ↔ Body size | -0.001 | 0.323 | [-0.533, 0.527] |  | 1.000 | 6,834 | 5,665 |
| Residual correlation | Landscape diversity ↔ Body size | 0.000 | 0.323 | [-0.537, 0.537] |  | 1.000 | 6,411 | 5,077 |
| Residual correlation | Managed green cover ↔ Body size | 0.017 | 0.329 | [-0.540, 0.551] |  | 1.000 | 6,056 | 4,891 |
| Residual correlation | Seminatural cover ↔ Body size | -0.045 | 0.267 | [-0.465, 0.423] |  | 1.001 | 4,690 | 3,953 |
| Residual correlation | Temperature ↔ Ground-nesting | -0.116 | 0.138 | [-0.332, 0.123] |  | 1.000 | 5,831 | 4,845 |
| Residual correlation | Edge density ↔ Ground-nesting | -0.037 | 0.324 | [-0.563, 0.498] |  | 1.001 | 6,984 | 4,788 |
| Residual correlation | Landscape diversity ↔ Ground-nesting | 0.015 | 0.327 | [-0.522, 0.560] |  | 1.001 | 5,732 | 4,375 |
| Residual correlation | Managed green cover ↔ Ground-nesting | -0.003 | 0.324 | [-0.533, 0.537] |  | 1.000 | 7,103 | 4,837 |
| Residual correlation | Seminatural cover ↔ Ground-nesting | 0.086 | 0.271 | [-0.385, 0.518] |  | 1.000 | 4,977 | 5,093 |
| Residual correlation | Body size ↔ Ground-nesting | 0.125 | 0.202 | [-0.234, 0.432] |  | 1.000 | 4,973 | 5,884 |
| Residual correlation | Temperature ↔ Social | -0.097 | 0.150 | [-0.330, 0.162] |  | 1.000 | 4,878 | 5,701 |
| Residual correlation | Edge density ↔ Social | -0.013 | 0.324 | [-0.547, 0.517] |  | 1.000 | 6,969 | 4,735 |
| Residual correlation | Landscape diversity ↔ Social | 0.002 | 0.323 | [-0.534, 0.527] |  | 1.001 | 6,305 | 4,833 |
| Residual correlation | Managed green cover ↔ Social | -0.017 | 0.328 | [-0.561, 0.527] |  | 1.002 | 6,392 | 4,643 |
| Residual correlation | Seminatural cover ↔ Social | 0.080 | 0.264 | [-0.386, 0.482] |  | 1.000 | 5,133 | 5,168 |
| Residual correlation | Body size ↔ Social | 0.472 | 0.225 | [0.012, 0.745] |  | 1.000 | 4,173 | 5,216 |
| Residual correlation | Ground-nesting ↔ Social | 0.063 | 0.202 | [-0.289, 0.385] |  | 1.000 | 5,273 | 6,174 |
| Residual correlation | Temperature ↔ Parasitic | 0.078 | 0.154 | [-0.175, 0.328] |  | 1.001 | 5,777 | 5,083 |
| Residual correlation | Edge density ↔ Parasitic | -0.019 | 0.322 | [-0.538, 0.513] |  | 1.000 | 6,933 | 5,376 |
| Residual correlation | Landscape diversity ↔ Parasitic | 0.004 | 0.319 | [-0.512, 0.538] |  | 1.002 | 6,469 | 5,158 |
| Residual correlation | Managed green cover ↔ Parasitic | 0.001 | 0.324 | [-0.545, 0.523] |  | 1.001 | 5,656 | 4,588 |
| Residual correlation | Seminatural cover ↔ Parasitic | 0.057 | 0.279 | [-0.414, 0.496] |  | 1.001 | 4,616 | 4,761 |
| Residual correlation | Body size ↔ Parasitic | -0.219 | 0.205 | [-0.513, 0.159] |  | 1.000 | 4,606 | 5,613 |
| Residual correlation | Ground-nesting ↔ Parasitic | 0.005 | 0.199 | [-0.327, 0.338] |  | 1.000 | 4,957 | 6,003 |
| Residual correlation | Social ↔ Parasitic | -0.213 | 0.203 | [-0.499, 0.171] |  | 1.000 | 4,761 | 5,636 |

**Supplementary Table 15.** Bayesian SEM estimates for community-weighted mean (CWM) trait composition in hoverfly communities. A-paths describe associations between urban intensity (impervious surface cover) and landscape mediators; B-paths describe associations of those mediators with individual CWM traits. Direct and total urban-intensity associations, local habitat covariates, intercepts, Gaussian-process (GP) standard deviations, city-level variation and residual correlations are reported where included in the fitted model. Estimates are reported as posterior medians, posterior standard deviations (SD), 90% credible intervals (CI90), and probabilities of direction (PD). R-hat and bulk and tail effective sample sizes (ESS) are provided as convergence and sampling diagnostics.

| **Type** | **Parameter** | **Median** | **SD** | **CI90** | **PD** | **Rhat** | **Bulk ESS** | **Tail ESS** |
| --- | --- | --- | --- | --- | --- | --- | --- | --- |
| A-path | Urban intensity → Temperature | -0.036 | 0.090 | [-0.185, 0.111] | 0.66 | 1.000 | 7,579 | 5,798 |
| A-path | Urban intensity → Edge density | 0.207 | 0.100 | [0.047, 0.372] | 0.98 | 1.001 | 9,002 | 6,341 |
| A-path | Urban intensity → Landscape diversity | -0.513 | 0.075 | [-0.636, -0.389] | 1.00 | 1.000 | 7,778 | 6,167 |
| A-path | Urban intensity → Managed green cover | -0.045 | 0.084 | [-0.182, 0.093] | 0.70 | 1.000 | 9,546 | 5,743 |
| A-path | Urban intensity → Seminatural cover | -0.495 | 0.076 | [-0.620, -0.372] | 1.00 | 1.000 | 9,005 | 5,821 |
| B-path | Temperature → Body size | -0.021 | 0.082 | [-0.159, 0.105] | 0.61 | 1.001 | 3,254 | 3,754 |
| B-path | Edge density → Body size | 0.011 | 0.136 | [-0.203, 0.231] | 0.54 | 1.000 | 4,396 | 3,798 |
| B-path | Landscape diversity → Body size | 0.008 | 0.179 | [-0.287, 0.292] | 0.52 | 1.000 | 3,755 | 3,407 |
| B-path | Managed green cover → Body size | -0.003 | 0.154 | [-0.243, 0.249] | 0.51 | 1.000 | 3,899 | 3,269 |
| B-path | Seminatural cover → Body size | -0.048 | 0.169 | [-0.309, 0.222] | 0.64 | 1.000 | 3,299 | 2,638 |
| Direct effect | Urban intensity → Body size | 0.047 | 0.126 | [-0.156, 0.254] | 0.66 | 1.000 | 3,317 | 3,173 |
| Total effect | Urban intensity → Body size | 0.070 | 0.023 | [0.032, 0.108] | 1.00 |  |  |  |
| Control | Floral richness → Body size | -0.050 | 0.023 | [-0.087, -0.012] | 0.98 | 1.000 | 10,395 | 6,137 |
| B-path | Temperature → Zoophagous | -0.018 | 0.107 | [-0.187, 0.160] | 0.58 | 1.000 | 4,724 | 4,271 |
| B-path | Edge density → Zoophagous | 0.018 | 0.223 | [-0.330, 0.374] | 0.54 | 1.001 | 3,685 | 3,056 |
| B-path | Landscape diversity → Zoophagous | -0.005 | 0.272 | [-0.436, 0.449] | 0.51 | 1.000 | 3,489 | 3,608 |
| B-path | Managed green cover → Zoophagous | -0.006 | 0.248 | [-0.390, 0.386] | 0.51 | 1.000 | 3,658 | 3,205 |
| B-path | Seminatural cover → Zoophagous | 0.126 | 0.268 | [-0.311, 0.559] | 0.71 | 1.000 | 2,940 | 1,994 |
| Direct effect | Urban intensity → Zoophagous | 0.065 | 0.190 | [-0.248, 0.374] | 0.64 | 1.000 | 3,064 | 3,073 |
| Total effect | Urban intensity → Zoophagous | 0.009 | 0.041 | [-0.059, 0.074] | 0.59 |  |  |  |
| Control | Floral richness → Zoophagous | 0.008 | 0.041 | [-0.060, 0.074] | 0.58 | 1.000 | 8,095 | 6,109 |
| B-path | Temperature → Phytophagous | -0.118 | 0.129 | [-0.309, 0.108] | 0.84 | 1.000 | 3,804 | 3,722 |
| B-path | Edge density → Phytophagous | -0.017 | 0.244 | [-0.424, 0.368] | 0.53 | 1.000 | 3,655 | 2,890 |
| B-path | Landscape diversity → Phytophagous | 0.024 | 0.298 | [-0.450, 0.520] | 0.53 | 1.000 | 3,455 | 3,762 |
| B-path | Managed green cover → Phytophagous | -0.023 | 0.261 | [-0.435, 0.410] | 0.54 | 1.000 | 4,152 | 3,844 |
| B-path | Seminatural cover → Phytophagous | 0.004 | 0.282 | [-0.435, 0.486] | 0.51 | 1.000 | 3,557 | 3,470 |
| Direct effect | Urban intensity → Phytophagous | 0.019 | 0.210 | [-0.306, 0.374] | 0.54 | 1.000 | 3,331 | 3,939 |
| Total effect | Urban intensity → Phytophagous | 0.003 | 0.042 | [-0.066, 0.071] | 0.52 |  |  |  |
| Control | Floral richness → Phytophagous | 0.001 | 0.042 | [-0.067, 0.070] | 0.51 | 1.000 | 9,929 | 5,962 |
| Intercept | Intercept (Temperature) | -0.047 | 0.978 | [-1.604, 1.469] |  | 1.001 | 4,476 | 4,223 |
| Intercept | Intercept (Edge density) | -0.060 | 0.410 | [-0.702, 0.400] |  | 1.000 | 2,748 | 2,221 |
| Intercept | Intercept (Landscape diversity) | 0.042 | 0.516 | [-0.705, 0.815] |  | 1.001 | 4,186 | 4,042 |
| Intercept | Intercept (Managed green cover) | 0.015 | 0.405 | [-0.492, 0.545] |  | 1.001 | 2,717 | 2,077 |
| Intercept | Intercept (Seminatural cover) | 0.126 | 0.596 | [-0.835, 1.040] |  | 1.001 | 3,181 | 3,314 |
| Intercept | Intercept (Body size) | 1.006 | 0.433 | [0.405, 1.648] |  | 1.001 | 3,428 | 2,820 |
| Intercept | Intercept (Zoophagous) | 0.264 | 0.571 | [-0.465, 1.035] |  | 1.000 | 2,624 | 1,757 |
| Intercept | Intercept (Phytophagous) | 0.320 | 0.594 | [-0.524, 1.292] |  | 1.001 | 4,253 | 3,844 |
| GP SD | GP (DOY) SD – Temperature | 1.535 | 0.917 | [0.725, 3.467] |  | 1.000 | 4,420 | 5,343 |
| GP SD | GP (DOY) SD – Body size | 0.212 | 0.383 | [0.080, 0.680] |  | 1.000 | 4,083 | 3,276 |
| GP SD | GP (Spatial) SD – Body size | 0.338 | 0.555 | [0.029, 1.527] |  | 1.000 | 5,543 | 4,546 |
| GP SD | GP (DOY) SD – Zoophagous | 0.166 | 0.358 | [0.017, 0.770] |  | 1.001 | 3,104 | 3,574 |
| GP SD | GP (Spatial) SD – Zoophagous | 0.501 | 0.782 | [0.040, 2.274] |  | 1.000 | 4,146 | 4,179 |
| GP SD | GP (DOY) SD – Phytophagous | 0.175 | 0.394 | [0.016, 0.814] |  | 1.000 | 3,029 | 4,364 |
| GP SD | GP (Spatial) SD – Phytophagous | 0.842 | 0.988 | [0.079, 2.994] |  | 1.000 | 3,723 | 4,095 |
| Multilevel SD | City SD – Temperature | 1.008 | 0.909 | [0.427, 2.978] |  | 1.001 | 4,928 | 5,300 |
| Multilevel SD | City SD – Edge density | 0.268 | 0.600 | [0.024, 1.601] |  | 1.001 | 2,836 | 3,426 |
| Multilevel SD | City SD – Landscape diversity | 0.537 | 0.711 | [0.177, 2.136] |  | 1.000 | 4,405 | 5,407 |
| Multilevel SD | City SD – Managed green cover | 0.265 | 0.565 | [0.028, 1.518] |  | 1.003 | 2,501 | 2,521 |
| Multilevel SD | City SD – Seminatural cover | 0.686 | 0.779 | [0.239, 2.374] |  | 1.002 | 3,142 | 3,613 |
| Multilevel SD | City SD – Body size | 0.257 | 0.576 | [0.031, 1.474] |  | 1.000 | 3,830 | 3,810 |
| Multilevel SD | City SD – Zoophagous | 0.281 | 0.684 | [0.021, 1.713] |  | 1.001 | 2,662 | 2,750 |
| Multilevel SD | City SD – Phytophagous | 0.336 | 0.664 | [0.027, 1.809] |  | 1.001 | 3,710 | 4,454 |
| Residual correlation | Temperature ↔ Edge density | 0.006 | 0.093 | [-0.145, 0.158] |  | 1.000 | 8,906 | 6,320 |
| Residual correlation | Temperature ↔ Landscape diversity | -0.003 | 0.093 | [-0.156, 0.149] |  | 1.000 | 8,589 | 6,115 |
| Residual correlation | Edge density ↔ Landscape diversity | 0.413 | 0.077 | [0.278, 0.531] |  | 1.001 | 9,414 | 6,177 |
| Residual correlation | Temperature ↔ Managed green cover | 0.000 | 0.097 | [-0.158, 0.163] |  | 1.001 | 8,727 | 5,944 |
| Residual correlation | Edge density ↔ Managed green cover | -0.103 | 0.092 | [-0.252, 0.052] |  | 1.001 | 10,512 | 5,752 |
| Residual correlation | Landscape diversity ↔ Managed green cover | -0.115 | 0.090 | [-0.262, 0.035] |  | 1.001 | 9,553 | 5,646 |
| Residual correlation | Temperature ↔ Seminatural cover | -0.142 | 0.097 | [-0.296, 0.027] |  | 1.000 | 7,793 | 5,404 |
| Residual correlation | Edge density ↔ Seminatural cover | -0.039 | 0.092 | [-0.192, 0.115] |  | 1.001 | 9,491 | 6,291 |
| Residual correlation | Landscape diversity ↔ Seminatural cover | 0.124 | 0.090 | [-0.026, 0.269] |  | 1.000 | 9,769 | 6,062 |
| Residual correlation | Managed green cover ↔ Seminatural cover | -0.249 | 0.089 | [-0.388, -0.097] |  | 1.002 | 8,804 | 6,236 |
| Residual correlation | Temperature ↔ Body size | -0.034 | 0.222 | [-0.393, 0.344] |  | 1.001 | 4,002 | 4,788 |
| Residual correlation | Edge density ↔ Body size | 0.009 | 0.346 | [-0.563, 0.563] |  | 1.001 | 6,037 | 5,295 |
| Residual correlation | Landscape diversity ↔ Body size | 0.012 | 0.343 | [-0.549, 0.578] |  | 1.001 | 4,852 | 4,639 |
| Residual correlation | Managed green cover ↔ Body size | 0.007 | 0.351 | [-0.586, 0.574] |  | 1.000 | 4,834 | 4,432 |
| Residual correlation | Seminatural cover ↔ Body size | -0.048 | 0.336 | [-0.577, 0.532] |  | 1.001 | 4,067 | 3,980 |
| Residual correlation | Temperature ↔ Zoophagous | -0.056 | 0.190 | [-0.369, 0.246] |  | 1.002 | 4,572 | 4,866 |
| Residual correlation | Edge density ↔ Zoophagous | 0.016 | 0.343 | [-0.563, 0.569] |  | 1.002 | 4,733 | 4,389 |
| Residual correlation | Landscape diversity ↔ Zoophagous | -0.028 | 0.329 | [-0.569, 0.515] |  | 1.000 | 4,303 | 4,035 |
| Residual correlation | Managed green cover ↔ Zoophagous | -0.002 | 0.342 | [-0.569, 0.563] |  | 1.001 | 4,615 | 4,604 |
| Residual correlation | Seminatural cover ↔ Zoophagous | -0.092 | 0.325 | [-0.588, 0.481] |  | 1.001 | 3,376 | 3,074 |
| Residual correlation | Body size ↔ Zoophagous | -0.162 | 0.243 | [-0.524, 0.274] |  | 1.000 | 4,365 | 5,019 |
| Residual correlation | Temperature ↔ Phytophagous | 0.298 | 0.190 | [-0.062, 0.563] |  | 1.001 | 4,392 | 4,312 |
| Residual correlation | Edge density ↔ Phytophagous | 0.009 | 0.347 | [-0.555, 0.580] |  | 1.000 | 4,950 | 4,381 |
| Residual correlation | Landscape diversity ↔ Phytophagous | -0.051 | 0.330 | [-0.576, 0.513] |  | 1.001 | 4,312 | 4,345 |
| Residual correlation | Managed green cover ↔ Phytophagous | -0.018 | 0.334 | [-0.568, 0.537] |  | 1.001 | 4,964 | 4,680 |
| Residual correlation | Seminatural cover ↔ Phytophagous | -0.039 | 0.317 | [-0.561, 0.485] |  | 1.001 | 4,085 | 4,352 |
| Residual correlation | Body size ↔ Phytophagous | 0.043 | 0.243 | [-0.366, 0.438] |  | 1.001 | 4,341 | 5,152 |
| Residual correlation | Zoophagous ↔ Phytophagous | -0.176 | 0.238 | [-0.528, 0.249] |  | 1.001 | 4,523 | 4,876 |

**Supplementary Table 16.** Bayesian spatiotemporal SEM estimates relating urban intensity, landscape characteristics and local habitat conditions to bee species richness. A-paths describe urban-intensity associations with landscape mediators; B-paths link those mediators to species richness. Direct and total urban-intensity associations and local habitat covariates are also reported. Gaussian-process (GP) standard deviations describe fitted temporal variation, time-varying predictor associations and spatial variation where included; city-level standard deviations quantify among-city variation. Estimates are reported as posterior medians, posterior standard deviations (SD), 90% credible intervals (CI90), and probabilities of direction (PD). R-hat and bulk and tail effective sample sizes (ESS) are provided as convergence and sampling diagnostics.

| **Type** | **Parameter** | **Median** | **SD** | **CI90** | **PD** | **Rhat** | **Bulk ESS** | **Tail ESS** |
| --- | --- | --- | --- | --- | --- | --- | --- | --- |
| A-path | Urban intensity → Temperature | 0.003 | 0.055 | [-0.089, 0.092] | 0.52 | 1.000 | 13,195 | 5,538 |
| A-path | Urban intensity → Edge density | 0.158 | 0.057 | [0.064, 0.249] | 1.00 | 1.000 | 13,591 | 4,951 |
| A-path | Urban intensity → Landscape diversity | -0.401 | 0.057 | [-0.493, -0.307] | 1.00 | 1.000 | 12,162 | 5,428 |
| A-path | Urban intensity → Managed green cover | -0.162 | 0.062 | [-0.264, -0.059] | 1.00 | 1.000 | 11,942 | 6,201 |
| A-path | Urban intensity → Seminatural cover | -0.508 | 0.046 | [-0.584, -0.433] | 1.00 | 1.000 | 13,008 | 5,826 |
| B-path | Temperature → Richness | -0.156 | 0.197 | [-0.420, 0.130] | 0.87 | 1.003 | 3,600 | 2,101 |
| B-path | Edge density → Richness | 0.035 | 0.142 | [-0.148, 0.274] | 0.63 | 1.001 | 4,973 | 3,738 |
| B-path | Landscape diversity → Richness | 0.027 | 0.166 | [-0.168, 0.277] | 0.61 | 1.000 | 3,093 | 1,490 |
| B-path | Managed green cover → Richness | 0.019 | 0.160 | [-0.162, 0.216] | 0.59 | 1.000 | 3,127 | 1,743 |
| B-path | Seminatural cover → Richness | -0.220 | 0.170 | [-0.428, 0.038] | 0.93 | 1.000 | 3,813 | 2,112 |
| Direct effect | Urban intensity → Richness | -0.082 | 0.164 | [-0.305, 0.111] | 0.78 | 1.000 | 4,058 | 3,054 |
| Total effect | Urban intensity → Richness | 0.017 | 0.188 | [-0.270, 0.253] | 0.56 |  |  |  |
| Control | Floral richness | 0.186 | 0.199 | [-0.100, 0.468] | 0.90 | 1.001 | 2,998 | 2,267 |
| Control | Bare soil | 0.195 | 0.162 | [0.000, 0.431] | 0.95 | 1.001 | 3,316 | 2,119 |
| Intercept | Intercept (Temperature) | -0.190 | 0.855 | [-1.573, 1.180] |  | 1.001 | 3,906 | 4,315 |
| Intercept | Intercept (Edge density) | -0.015 | 0.327 | [-0.488, 0.367] |  | 1.002 | 2,834 | 2,206 |
| Intercept | Intercept (Landscape diversity) | -0.011 | 0.326 | [-0.439, 0.410] |  | 1.003 | 2,831 | 2,524 |
| Intercept | Intercept (Managed green cover) | 0.025 | 0.273 | [-0.284, 0.342] |  | 1.002 | 2,558 | 2,075 |
| Intercept | Intercept (Seminatural cover) | 0.164 | 0.672 | [-0.997, 1.118] |  | 1.001 | 2,408 | 2,398 |
| Intercept | Intercept (Richness) | 1.201 | 1.021 | [-0.543, 2.728] |  | 1.000 | 4,375 | 3,919 |
| GP SD | GP (DOY) SD – Temperature | 1.624 | 0.841 | [0.829, 3.426] |  | 1.000 | 4,084 | 5,581 |
| GP SD | GP (DOY × Impervious cover) SD – Bee richness | 0.162 | 0.331 | [0.013, 0.797] |  | 1.001 | 3,515 | 4,205 |
| GP SD | GP (DOY × Temperature) SD – Bee richness | 0.285 | 0.455 | [0.036, 1.144] |  | 1.002 | 2,655 | 3,964 |
| GP SD | GP (DOY × Edge density) SD – Bee richness | 0.201 | 0.351 | [0.021, 0.819] |  | 1.001 | 3,546 | 4,283 |
| GP SD | GP (DOY × Landscape diversity) SD – Bee richness | 0.206 | 0.410 | [0.018, 0.890] |  | 1.001 | 2,512 | 3,479 |
| GP SD | GP (DOY × Managed green cover) SD – Bee richness | 0.137 | 0.363 | [0.013, 0.749] |  | 1.001 | 3,027 | 2,827 |
| GP SD | GP (DOY × Seminatural cover) SD – Bee richness | 0.206 | 0.367 | [0.019, 0.894] |  | 1.000 | 2,873 | 3,190 |
| GP SD | GP (DOY × Floral richness) SD – Bee richness | 0.299 | 0.420 | [0.048, 1.109] |  | 1.001 | 2,964 | 4,027 |
| GP SD | GP (DOY × Bare soil) SD – Bee richness | 0.211 | 0.347 | [0.022, 0.885] |  | 1.000 | 2,989 | 4,011 |
| GP SD | GP (DOY) SD – Bee richness | 0.944 | 0.691 | [0.413, 2.424] |  | 1.001 | 4,382 | 4,796 |
| GP SD | GP (Spatial) SD – Bee richness | 1.007 | 0.721 | [0.226, 2.441] |  | 1.001 | 2,280 | 2,226 |
| Multilevel SD | City SD – Temperature | 0.832 | 0.821 | [0.355, 2.651] |  | 1.001 | 3,555 | 5,091 |
| Multilevel SD | City SD – Edge density | 0.217 | 0.490 | [0.024, 1.260] |  | 1.001 | 1,659 | 2,676 |
| Multilevel SD | City SD – Landscape diversity | 0.233 | 0.483 | [0.026, 1.329] |  | 1.001 | 1,626 | 2,808 |
| Multilevel SD | City SD – Managed green cover | 0.146 | 0.450 | [0.012, 1.057] |  | 1.002 | 1,835 | 1,895 |
| Multilevel SD | City SD – Seminatural cover | 0.846 | 0.809 | [0.353, 2.619] |  | 1.000 | 2,696 | 4,628 |
| Multilevel SD | City SD – Bee richness | 0.839 | 0.949 | [0.102, 2.887] |  | 1.000 | 4,275 | 4,272 |

**Supplementary Table 17.** Bayesian spatiotemporal SEM estimates relating urban intensity, landscape characteristics and local habitat conditions to wasp species richness. A-paths describe urban-intensity associations with landscape mediators; B-paths link those mediators to species richness. Direct and total urban-intensity associations and local habitat covariates are also reported. Gaussian-process (GP) standard deviations describe fitted temporal variation, time-varying predictor associations and spatial variation where included; city-level standard deviations quantify among-city variation. Estimates are reported as posterior medians, posterior standard deviations (SD), 90% credible intervals (CI90), and probabilities of direction (PD). R-hat and bulk and tail effective sample sizes (ESS) are provided as convergence and sampling diagnostics.

| **Type** | **Parameter** | **Median** | **SD** | **CI90** | **PD** | **Rhat** | **Bulk ESS** | **Tail ESS** |
| --- | --- | --- | --- | --- | --- | --- | --- | --- |
| A-path | Urban intensity → Temperature | 0.002 | 0.055 | [-0.087, 0.092] | 0.51 | 1.000 | 12,694 | 5,415 |
| A-path | Urban intensity → Edge density | 0.199 | 0.058 | [0.104, 0.297] | 1.00 | 1.000 | 13,544 | 5,470 |
| A-path | Urban intensity → Landscape diversity | -0.424 | 0.056 | [-0.517, -0.335] | 1.00 | 1.000 | 14,177 | 6,435 |
| A-path | Urban intensity → Managed green cover | -0.118 | 0.061 | [-0.217, -0.018] | 0.97 | 1.000 | 13,155 | 5,455 |
| A-path | Urban intensity → Seminatural cover | -0.512 | 0.045 | [-0.586, -0.436] | 1.00 | 1.000 | 17,409 | 5,638 |
| B-path | Temperature → Richness | -0.041 | 0.207 | [-0.357, 0.254] | 0.62 | 1.000 | 4,093 | 3,130 |
| B-path | Edge density → Richness | 0.022 | 0.155 | [-0.160, 0.276] | 0.59 | 1.000 | 5,264 | 2,738 |
| B-path | Landscape diversity → Richness | -0.053 | 0.183 | [-0.274, 0.182] | 0.69 | 1.000 | 4,050 | 2,733 |
| B-path | Managed green cover → Richness | 0.051 | 0.163 | [-0.135, 0.341] | 0.71 | 1.000 | 3,893 | 3,195 |
| B-path | Seminatural cover → Richness | -0.286 | 0.230 | [-0.636, 0.081] | 0.92 | 1.000 | 5,755 | 4,252 |
| Direct effect | Urban intensity → Richness | -0.217 | 0.158 | [-0.446, 0.024] | 0.94 | 1.000 | 5,230 | 3,680 |
| Total effect | Urban intensity → Richness | -0.051 | 0.199 | [-0.362, 0.252] | 0.63 |  |  |  |
| Control | Floral richness | 0.127 | 0.208 | [-0.111, 0.493] | 0.86 | 1.000 | 3,667 | 2,475 |
| Intercept | Intercept (Temperature) | -0.186 | 0.852 | [-1.584, 1.154] |  | 1.001 | 4,156 | 4,178 |
| Intercept | Intercept (Edge density) | -0.003 | 0.429 | [-0.563, 0.507] |  | 1.002 | 2,605 | 1,681 |
| Intercept | Intercept (Landscape diversity) | 0.005 | 0.379 | [-0.477, 0.539] |  | 1.003 | 2,933 | 2,372 |
| Intercept | Intercept (Managed green cover) | 0.014 | 0.268 | [-0.338, 0.331] |  | 1.001 | 3,383 | 2,790 |
| Intercept | Intercept (Seminatural cover) | 0.185 | 0.666 | [-0.886, 1.189] |  | 1.001 | 3,612 | 3,615 |
| Intercept | Intercept (Richness) | 0.880 | 0.777 | [-0.414, 2.046] |  | 1.001 | 4,141 | 3,839 |
| GP SD | GP (DOY) SD – Temperature | 1.725 | 0.908 | [0.875, 3.602] |  | 1.000 | 4,426 | 5,221 |
| GP SD | GP (DOY × Impervious cover) SD – Wasp richness | 0.200 | 0.399 | [0.017, 0.913] |  | 1.001 | 3,478 | 4,297 |
| GP SD | GP (DOY × Temperature) SD – Wasp richness | 0.357 | 0.427 | [0.072, 1.213] |  | 1.001 | 3,205 | 3,103 |
| GP SD | GP (DOY × Edge density) SD – Wasp richness | 0.187 | 0.393 | [0.016, 0.942] |  | 1.000 | 3,674 | 4,331 |
| GP SD | GP (DOY × Landscape diversity) SD – Wasp richness | 0.221 | 0.418 | [0.024, 0.921] |  | 1.000 | 2,974 | 3,476 |
| GP SD | GP (DOY × Managed green cover) SD – Wasp richness | 0.186 | 0.391 | [0.015, 1.033] |  | 1.000 | 2,727 | 4,435 |
| GP SD | GP (DOY × Seminatural cover) SD – Wasp richness | 0.505 | 0.452 | [0.131, 1.433] |  | 1.001 | 3,154 | 2,130 |
| GP SD | GP (DOY × Floral richness) SD – Wasp richness | 0.259 | 0.514 | [0.022, 1.225] |  | 1.000 | 2,771 | 4,586 |
| GP SD | GP (DOY) SD – Wasp richness | 0.283 | 0.480 | [0.033, 1.135] |  | 1.002 | 4,047 | 4,074 |
| GP SD | GP (Spatial) SD – Wasp richness | 0.406 | 0.588 | [0.032, 1.630] |  | 1.001 | 3,850 | 4,368 |
| Multilevel SD | City SD – Temperature | 0.847 | 0.790 | [0.359, 2.565] |  | 1.001 | 3,698 | 5,486 |
| Multilevel SD | City SD – Edge density | 0.298 | 0.594 | [0.061, 1.580] |  | 1.000 | 1,845 | 1,869 |
| Multilevel SD | City SD – Landscape diversity | 0.281 | 0.585 | [0.049, 1.461] |  | 1.000 | 1,931 | 3,065 |
| Multilevel SD | City SD – Managed green cover | 0.160 | 0.424 | [0.014, 1.082] |  | 1.000 | 1,781 | 2,442 |
| Multilevel SD | City SD – Seminatural cover | 0.858 | 0.795 | [0.360, 2.627] |  | 1.001 | 3,102 | 4,749 |
| Multilevel SD | City SD – Wasp richness | 0.752 | 0.849 | [0.144, 2.566] |  | 1.000 | 4,613 | 4,429 |

**Supplementary Table 18.** Bayesian spatiotemporal SEM estimates relating urban intensity, landscape characteristics and local habitat conditions to hoverfly species richness. A-paths describe urban-intensity associations with landscape mediators; B-paths link those mediators to species richness. Direct and total urban-intensity associations and local habitat covariates are also reported. Gaussian-process (GP) standard deviations describe fitted temporal variation, time-varying predictor associations and spatial variation where included; city-level standard deviations quantify among-city variation. Estimates are reported as posterior medians, posterior standard deviations (SD), 90% credible intervals (CI90), and probabilities of direction (PD). R-hat and bulk and tail effective sample sizes (ESS) are provided as convergence and sampling diagnostics.

| **Type** | **Parameter** | **Median** | **SD** | **CI90** | **PD** | **Rhat** | **Bulk ESS** | **Tail ESS** |
| --- | --- | --- | --- | --- | --- | --- | --- | --- |
| A-path | Urban intensity → Temperature | -0.019 | 0.055 | [-0.110, 0.070] | 0.64 | 1.000 | 14,298 | 5,772 |
| A-path | Urban intensity → Edge density | 0.270 | 0.058 | [0.175, 0.367] | 1.00 | 1.000 | 14,625 | 5,372 |
| A-path | Urban intensity → Landscape diversity | -0.470 | 0.055 | [-0.561, -0.380] | 1.00 | 1.000 | 13,889 | 5,308 |
| A-path | Urban intensity → Managed green cover | -0.043 | 0.061 | [-0.144, 0.058] | 0.76 | 1.000 | 13,590 | 5,794 |
| A-path | Urban intensity → Seminatural cover | -0.523 | 0.045 | [-0.598, -0.450] | 1.00 | 1.000 | 13,303 | 5,626 |
| B-path | Temperature → Richness | -0.086 | 0.253 | [-0.395, 0.296] | 0.69 | 1.001 | 4,384 | 2,811 |
| B-path | Edge density → Richness | -0.025 | 0.265 | [-0.344, 0.329] | 0.57 | 1.001 | 2,136 | 1,338 |
| B-path | Landscape diversity → Richness | 0.137 | 0.261 | [-0.222, 0.546] | 0.77 | 1.002 | 5,066 | 3,774 |
| B-path | Managed green cover → Richness | 0.159 | 0.212 | [-0.153, 0.484] | 0.85 | 1.000 | 4,106 | 2,718 |
| B-path | Seminatural cover → Richness | -0.043 | 0.291 | [-0.473, 0.435] | 0.58 | 1.000 | 4,842 | 4,199 |
| Direct effect | Urban intensity → Richness | -0.110 | 0.222 | [-0.436, 0.226] | 0.73 | 1.000 | 5,137 | 3,873 |
| Total effect | Urban intensity → Richness | -0.169 | 0.278 | [-0.598, 0.271] | 0.77 |  |  |  |
| Control | Floral richness | 0.301 | 0.332 | [-0.217, 0.816] | 0.86 | 1.000 | 5,498 | 3,589 |
| Intercept | Intercept (Temperature) | -0.172 | 0.852 | [-1.589, 1.162] |  | 1.001 | 3,963 | 3,935 |
| Intercept | Intercept (Edge density) | -0.004 | 0.402 | [-0.550, 0.472] |  | 1.001 | 2,834 | 2,354 |
| Intercept | Intercept (Landscape diversity) | 0.022 | 0.449 | [-0.614, 0.657] |  | 1.001 | 2,961 | 2,448 |
| Intercept | Intercept (Managed green cover) | 0.000 | 0.344 | [-0.452, 0.391] |  | 1.001 | 3,546 | 2,443 |
| Intercept | Intercept (Seminatural cover) | 0.188 | 0.694 | [-0.933, 1.214] |  | 1.000 | 3,333 | 3,200 |
| Intercept | Intercept (Richness) | -0.801 | 0.901 | [-2.525, 0.284] |  | 1.000 | 3,905 | 3,712 |
| GP SD | GP (DOY) SD – Temperature | 1.726 | 0.876 | [0.896, 3.558] |  | 1.000 | 3,910 | 5,817 |
| GP SD | GP (DOY × Impervious cover) SD – Hoverfly richness | 0.261 | 0.428 | [0.020, 1.151] |  | 1.001 | 4,386 | 4,892 |
| GP SD | GP (DOY × Temperature) SD – Hoverfly richness | 0.334 | 0.538 | [0.034, 1.359] |  | 1.002 | 3,790 | 4,710 |
| GP SD | GP (DOY × Edge density) SD – Hoverfly richness | 0.289 | 0.482 | [0.026, 1.311] |  | 1.001 | 2,544 | 3,124 |
| GP SD | GP (DOY × Landscape diversity) SD – Hoverfly richness | 0.425 | 0.518 | [0.047, 1.494] |  | 1.002 | 2,816 | 2,906 |
| GP SD | GP (DOY × Managed green cover) SD – Hoverfly richness | 0.284 | 0.508 | [0.024, 1.328] |  | 1.001 | 3,045 | 4,152 |
| GP SD | GP (DOY × Seminatural cover) SD – Hoverfly richness | 0.557 | 0.537 | [0.086, 1.690] |  | 1.001 | 3,025 | 2,464 |
| GP SD | GP (DOY × Floral richness) SD – Hoverfly richness | 0.742 | 0.627 | [0.243, 2.069] |  | 1.001 | 4,206 | 4,819 |
| GP SD | GP (DOY) SD – Hoverfly richness | 0.471 | 0.614 | [0.056, 1.675] |  | 1.001 | 3,385 | 3,711 |
| GP SD | GP (Spatial) SD – Hoverfly richness | 0.995 | 0.748 | [0.184, 2.553] |  | 1.001 | 2,890 | 2,846 |
| Multilevel SD | City SD – Temperature | 0.830 | 0.795 | [0.351, 2.608] |  | 1.000 | 4,009 | 4,923 |
| Multilevel SD | City SD – Edge density | 0.295 | 0.545 | [0.056, 1.486] |  | 1.001 | 1,680 | 2,410 |
| Multilevel SD | City SD – Landscape diversity | 0.402 | 0.643 | [0.130, 1.827] |  | 1.002 | 2,083 | 3,370 |
| Multilevel SD | City SD – Managed green cover | 0.223 | 0.544 | [0.026, 1.352] |  | 1.001 | 1,828 | 2,701 |
| Multilevel SD | City SD – Seminatural cover | 0.904 | 0.827 | [0.393, 2.749] |  | 1.000 | 3,123 | 4,422 |
| Multilevel SD | City SD – Hoverfly richness | 0.504 | 0.846 | [0.041, 2.477] |  | 1.001 | 4,686 | 5,245 |

**Supplementary Table 19.** Bayesian spatiotemporal SEM estimates relating urban intensity, landscape characteristics and local habitat conditions to bee abundance. A-paths describe urban-intensity associations with landscape mediators; B-paths link those mediators to abundance. Direct and total urban-intensity associations and local habitat covariates are also reported. Gaussian-process (GP) standard deviations describe fitted temporal variation, time-varying predictor associations and spatial variation where included; city-level standard deviations quantify among-city variation. Estimates are reported as posterior medians, posterior standard deviations (SD), 90% credible intervals (CI90), and probabilities of direction (PD). R-hat and bulk and tail effective sample sizes (ESS) are provided as convergence and sampling diagnostics.

| **Type** | **Parameter** | **Median** | **SD** | **CI90** | **PD** | **Rhat** | **Bulk ESS** | **Tail ESS** |
| --- | --- | --- | --- | --- | --- | --- | --- | --- |
| A-path | Urban intensity → Temperature | 0.002 | 0.054 | [-0.085, 0.091] | 0.51 | 1.000 | 11,105 | 5,834 |
| A-path | Urban intensity → Edge density | 0.158 | 0.056 | [0.066, 0.246] | 1.00 | 1.001 | 10,663 | 5,702 |
| A-path | Urban intensity → Landscape diversity | -0.401 | 0.058 | [-0.496, -0.306] | 1.00 | 1.000 | 10,919 | 5,970 |
| A-path | Urban intensity → Managed green cover | -0.163 | 0.061 | [-0.264, -0.061] | 1.00 | 1.000 | 11,364 | 5,647 |
| A-path | Urban intensity → Seminatural cover | -0.508 | 0.046 | [-0.585, -0.431] | 1.00 | 1.000 | 12,634 | 5,534 |
| B-path | Temperature → Abundance | -0.198 | 0.300 | [-0.616, 0.287] | 0.80 | 1.000 | 4,048 | 2,778 |
| B-path | Edge density → Abundance | 0.011 | 0.206 | [-0.246, 0.320] | 0.53 | 1.000 | 3,433 | 2,428 |
| B-path | Landscape diversity → Abundance | -0.013 | 0.271 | [-0.341, 0.459] | 0.53 | 1.001 | 3,627 | 3,215 |
| B-path | Managed green cover → Abundance | -0.026 | 0.189 | [-0.258, 0.269] | 0.59 | 1.000 | 2,736 | 1,891 |
| B-path | Seminatural cover → Abundance | -0.417 | 0.238 | [-0.698, -0.028] | 0.96 | 1.000 | 3,918 | 2,662 |
| Direct effect | Urban intensity → Abundance | -0.151 | 0.187 | [-0.445, 0.127] | 0.85 | 1.000 | 4,997 | 3,997 |
| Total effect | Urban intensity → Abundance | 0.061 | 0.235 | [-0.339, 0.400] | 0.62 |  |  |  |
| Control | Floral richness | 0.249 | 0.221 | [-0.053, 0.567] | 0.93 | 1.000 | 2,747 | 2,205 |
| Control | Bare soil | 0.319 | 0.191 | [0.016, 0.583] | 0.96 | 1.001 | 3,984 | 2,736 |
| Intercept | Intercept (Temperature) | -0.203 | 0.847 | [-1.569, 1.099] |  | 1.000 | 3,116 | 3,697 |
| Intercept | Intercept (Edge density) | -0.012 | 0.324 | [-0.458, 0.408] |  | 1.001 | 2,216 | 1,815 |
| Intercept | Intercept (Landscape diversity) | 0.000 | 0.369 | [-0.397, 0.555] |  | 1.002 | 1,897 | 1,287 |
| Intercept | Intercept (Managed green cover) | 0.020 | 0.304 | [-0.356, 0.361] |  | 1.002 | 2,016 | 1,524 |
| Intercept | Intercept (Seminatural cover) | 0.173 | 0.697 | [-0.968, 1.182] |  | 1.004 | 2,152 | 2,275 |
| Intercept | Intercept (Abundance) | 1.840 | 1.146 | [-0.069, 3.629] |  | 1.001 | 4,564 | 4,309 |
| GP SD | GP (DOY) SD – Temperature | 1.623 | 0.843 | [0.809, 3.346] |  | 1.001 | 3,002 | 4,513 |
| GP SD | GP (DOY × Impervious cover) SD – Bee abundance | 0.252 | 0.440 | [0.026, 1.081] |  | 1.002 | 4,036 | 4,684 |
| GP SD | GP (DOY × Temperature) SD – Bee abundance | 0.593 | 0.566 | [0.153, 1.781] |  | 1.000 | 3,029 | 3,476 |
| GP SD | GP (DOY × Edge density) SD – Bee abundance | 0.244 | 0.418 | [0.022, 1.097] |  | 1.002 | 3,096 | 3,737 |
| GP SD | GP (DOY × Landscape diversity) SD – Bee abundance | 0.522 | 0.565 | [0.089, 1.634] |  | 1.002 | 2,483 | 2,233 |
| GP SD | GP (DOY × Managed green cover) SD – Bee abundance | 0.227 | 0.405 | [0.020, 1.052] |  | 1.002 | 2,696 | 3,739 |
| GP SD | GP (DOY × Seminatural cover) SD – Bee abundance | 0.291 | 0.445 | [0.026, 1.212] |  | 1.000 | 2,932 | 3,216 |
| GP SD | GP (DOY × Floral richness) SD – Bee abundance | 0.308 | 0.433 | [0.033, 1.193] |  | 1.000 | 2,995 | 3,481 |
| GP SD | GP (DOY × Bare soil) SD – Bee abundance | 0.298 | 0.422 | [0.033, 1.111] |  | 1.000 | 2,753 | 3,109 |
| GP SD | GP (DOY) SD – Bee abundance | 1.125 | 0.725 | [0.516, 2.648] |  | 1.001 | 4,908 | 5,778 |
| GP SD | GP (Spatial) SD – Bee abundance | 0.993 | 0.910 | [0.116, 2.725] |  | 1.000 | 2,274 | 2,196 |
| Multilevel SD | City SD – Temperature | 0.828 | 0.770 | [0.353, 2.546] |  | 1.001 | 3,660 | 4,851 |
| Multilevel SD | City SD – Edge density | 0.229 | 0.485 | [0.028, 1.303] |  | 1.002 | 1,834 | 2,434 |
| Multilevel SD | City SD – Landscape diversity | 0.249 | 0.554 | [0.031, 1.458] |  | 1.005 | 1,319 | 1,787 |
| Multilevel SD | City SD – Managed green cover | 0.145 | 0.450 | [0.011, 1.082] |  | 1.002 | 1,699 | 1,782 |
| Multilevel SD | City SD – Seminatural cover | 0.837 | 0.845 | [0.354, 2.674] |  | 1.000 | 2,332 | 3,118 |
| Multilevel SD | City SD – Bee abundance | 1.097 | 1.053 | [0.132, 3.362] |  | 1.001 | 3,376 | 3,388 |

**Supplementary Table 20.** Bayesian spatiotemporal SEM estimates relating urban intensity, landscape characteristics and local habitat conditions to wasp abundance. A-paths describe urban-intensity associations with landscape mediators; B-paths link those mediators to abundance. Direct and total urban-intensity associations and local habitat covariates are also reported. Gaussian-process (GP) standard deviations describe fitted temporal variation, time-varying predictor associations and spatial variation where included; city-level standard deviations quantify among-city variation. Estimates are reported as posterior medians, posterior standard deviations (SD), 90% credible intervals (CI90), and probabilities of direction (PD). R-hat and bulk and tail effective sample sizes (ESS) are provided as convergence and sampling diagnostics.

| **Type** | **Parameter** | **Median** | **SD** | **CI90** | **PD** | **Rhat** | **Bulk ESS** | **Tail ESS** |
| --- | --- | --- | --- | --- | --- | --- | --- | --- |
| A-path | Urban intensity → Temperature | 0.001 | 0.055 | [-0.089, 0.090] | 0.51 | 1.000 | 16,998 | 4,987 |
| A-path | Urban intensity → Edge density | 0.198 | 0.059 | [0.102, 0.295] | 1.00 | 1.000 | 17,079 | 5,518 |
| A-path | Urban intensity → Landscape diversity | -0.426 | 0.057 | [-0.521, -0.333] | 1.00 | 1.001 | 16,407 | 5,191 |
| A-path | Urban intensity → Managed green cover | -0.118 | 0.060 | [-0.217, -0.020] | 0.98 | 1.000 | 16,442 | 5,247 |
| A-path | Urban intensity → Seminatural cover | -0.513 | 0.046 | [-0.589, -0.437] | 1.00 | 1.001 | 17,577 | 5,016 |
| B-path | Temperature → Abundance | -0.026 | 0.236 | [-0.387, 0.341] | 0.56 | 1.000 | 6,106 | 3,958 |
| B-path | Edge density → Abundance | 0.122 | 0.212 | [-0.151, 0.492] | 0.80 | 1.001 | 5,275 | 3,765 |
| B-path | Landscape diversity → Abundance | -0.174 | 0.244 | [-0.510, 0.185] | 0.84 | 1.000 | 4,309 | 2,782 |
| B-path | Managed green cover → Abundance | 0.080 | 0.203 | [-0.155, 0.419] | 0.75 | 1.000 | 5,054 | 3,530 |
| B-path | Seminatural cover → Abundance | -0.275 | 0.265 | [-0.680, 0.148] | 0.89 | 1.000 | 6,325 | 4,258 |
| Direct effect | Urban intensity → Abundance | -0.295 | 0.184 | [-0.562, -0.034] | 0.96 | 1.000 | 4,480 | 3,343 |
| Total effect | Urban intensity → Abundance | -0.067 | 0.238 | [-0.435, 0.293] | 0.65 |  |  |  |
| Control | Floral richness | 0.093 | 0.272 | [-0.256, 0.562] | 0.71 | 1.001 | 4,846 | 3,606 |
| Intercept | Intercept (Temperature) | -0.188 | 0.859 | [-1.576, 1.138] |  | 1.002 | 4,978 | 4,358 |
| Intercept | Intercept (Edge density) | -0.002 | 0.359 | [-0.534, 0.468] |  | 1.001 | 3,520 | 3,101 |
| Intercept | Intercept (Landscape diversity) | 0.001 | 0.354 | [-0.446, 0.483] |  | 1.001 | 3,975 | 3,278 |
| Intercept | Intercept (Managed green cover) | 0.014 | 0.280 | [-0.357, 0.330] |  | 1.001 | 3,764 | 2,630 |
| Intercept | Intercept (Seminatural cover) | 0.177 | 0.676 | [-0.968, 1.142] |  | 1.001 | 3,806 | 3,972 |
| Intercept | Intercept (Abundance) | 1.537 | 0.836 | [0.140, 2.822] |  | 1.001 | 4,794 | 4,001 |
| GP SD | GP (DOY) SD – Temperature | 1.710 | 0.869 | [0.893, 3.585] |  | 1.001 | 5,113 | 5,785 |
| GP SD | GP (DOY × Impervious cover) SD – Wasp abundance | 0.206 | 0.432 | [0.016, 0.990] |  | 1.000 | 4,508 | 4,681 |
| GP SD | GP (DOY × Temperature) SD – Wasp abundance | 0.523 | 0.459 | [0.144, 1.487] |  | 1.001 | 4,349 | 3,959 |
| GP SD | GP (DOY × Edge density) SD – Wasp abundance | 0.355 | 0.474 | [0.032, 1.370] |  | 1.001 | 3,190 | 4,894 |
| GP SD | GP (DOY × Landscape diversity) SD – Wasp abundance | 0.400 | 0.515 | [0.058, 1.379] |  | 1.000 | 3,390 | 3,825 |
| GP SD | GP (DOY × Managed green cover) SD – Wasp abundance | 0.259 | 0.471 | [0.021, 1.244] |  | 1.002 | 3,289 | 3,971 |
| GP SD | GP (DOY × Seminatural cover) SD – Wasp abundance | 0.563 | 0.495 | [0.164, 1.614] |  | 1.001 | 4,044 | 3,289 |
| GP SD | GP (DOY × Floral richness) SD – Wasp abundance | 0.457 | 0.560 | [0.056, 1.620] |  | 1.002 | 2,913 | 3,909 |
| GP SD | GP (DOY) SD – Wasp abundance | 0.804 | 0.650 | [0.298, 2.194] |  | 1.000 | 5,807 | 5,300 |
| GP SD | GP (Spatial) SD – Wasp abundance | 0.372 | 0.575 | [0.031, 1.535] |  | 1.000 | 4,859 | 4,834 |
| Multilevel SD | City SD – Temperature | 0.833 | 0.778 | [0.358, 2.571] |  | 1.001 | 4,362 | 4,846 |
| Multilevel SD | City SD – Edge density | 0.291 | 0.533 | [0.048, 1.437] |  | 1.001 | 1,815 | 2,462 |
| Multilevel SD | City SD – Landscape diversity | 0.276 | 0.517 | [0.045, 1.392] |  | 1.001 | 1,925 | 3,003 |
| Multilevel SD | City SD – Managed green cover | 0.165 | 0.451 | [0.015, 1.064] |  | 1.001 | 2,193 | 2,699 |
| Multilevel SD | City SD – Seminatural cover | 0.849 | 0.836 | [0.367, 2.667] |  | 1.001 | 3,053 | 4,507 |
| Multilevel SD | City SD – Wasp abundance | 0.680 | 0.843 | [0.112, 2.474] |  | 1.001 | 4,999 | 4,110 |

**Supplementary Table 21.** Bayesian spatiotemporal SEM estimates relating urban intensity, landscape characteristics and local habitat conditions to hoverfly abundance. A-paths describe urban-intensity associations with landscape mediators; B-paths link those mediators to abundance. Direct and total urban-intensity associations and local habitat covariates are also reported. Gaussian-process (GP) standard deviations describe fitted temporal variation, time-varying predictor associations and spatial variation where included; city-level standard deviations quantify among-city variation. Estimates are reported as posterior medians, posterior standard deviations (SD), 90% credible intervals (CI90), and probabilities of direction (PD). R-hat and bulk and tail effective sample sizes (ESS) are provided as convergence and sampling diagnostics.

| **Type** | **Parameter** | **Median** | **SD** | **CI90** | **PD** | **Rhat** | **Bulk ESS** | **Tail ESS** |
| --- | --- | --- | --- | --- | --- | --- | --- | --- |
| A-path | Urban intensity → Temperature | -0.020 | 0.055 | [-0.110, 0.072] | 0.64 | 1.000 | 13,173 | 5,247 |
| A-path | Urban intensity → Edge density | 0.270 | 0.062 | [0.168, 0.370] | 1.00 | 1.000 | 17,027 | 4,802 |
| A-path | Urban intensity → Landscape diversity | -0.470 | 0.055 | [-0.561, -0.381] | 1.00 | 1.000 | 16,992 | 4,800 |
| A-path | Urban intensity → Managed green cover | -0.043 | 0.060 | [-0.142, 0.057] | 0.76 | 1.000 | 14,063 | 5,976 |
| A-path | Urban intensity → Seminatural cover | -0.524 | 0.044 | [-0.595, -0.451] | 1.00 | 1.000 | 15,261 | 6,394 |
| B-path | Temperature → Abundance | -0.060 | 0.299 | [-0.477, 0.445] | 0.60 | 1.000 | 5,172 | 3,736 |
| B-path | Edge density → Abundance | -0.097 | 0.296 | [-0.582, 0.336] | 0.68 | 1.000 | 5,049 | 4,016 |
| B-path | Landscape diversity → Abundance | 0.220 | 0.342 | [-0.311, 0.757] | 0.79 | 1.000 | 5,374 | 3,682 |
| B-path | Managed green cover → Abundance | 0.231 | 0.321 | [-0.223, 0.756] | 0.85 | 1.000 | 4,335 | 3,481 |
| B-path | Seminatural cover → Abundance | -0.053 | 0.387 | [-0.664, 0.583] | 0.57 | 1.000 | 7,155 | 5,149 |
| Direct effect | Urban intensity → Abundance | -0.247 | 0.272 | [-0.657, 0.171] | 0.86 | 1.000 | 6,324 | 4,544 |
| Total effect | Urban intensity → Abundance | -0.359 | 0.354 | [-0.916, 0.204] | 0.87 |  |  |  |
| Control | Floral richness | 0.387 | 0.452 | [-0.400, 1.060] | 0.82 | 1.001 | 6,107 | 4,706 |
| Intercept | Intercept (Temperature) | -0.181 | 0.872 | [-1.551, 1.205] |  | 1.001 | 4,053 | 3,556 |
| Intercept | Intercept (Edge density) | 0.002 | 0.364 | [-0.515, 0.525] |  | 1.000 | 3,132 | 2,453 |
| Intercept | Intercept (Landscape diversity) | 0.029 | 0.458 | [-0.568, 0.699] |  | 1.001 | 2,794 | 2,616 |
| Intercept | Intercept (Managed green cover) | 0.002 | 0.290 | [-0.417, 0.376] |  | 1.002 | 3,700 | 2,776 |
| Intercept | Intercept (Seminatural cover) | 0.179 | 0.690 | [-0.945, 1.203] |  | 1.000 | 3,544 | 3,391 |
| Intercept | Intercept (Abundance) | -0.339 | 1.043 | [-2.318, 0.937] |  | 1.001 | 4,176 | 4,049 |
| GP SD | GP (DOY) SD – Temperature | 1.757 | 0.889 | [0.897, 3.556] |  | 1.001 | 4,580 | 5,495 |
| GP SD | GP (DOY × Impervious cover) SD – Hoverfly abundance | 0.336 | 0.539 | [0.031, 1.444] |  | 1.000 | 4,811 | 4,594 |
| GP SD | GP (DOY × Temperature) SD – Hoverfly abundance | 0.481 | 0.653 | [0.049, 1.787] |  | 1.000 | 3,863 | 4,847 |
| GP SD | GP (DOY × Edge density) SD – Hoverfly abundance | 0.487 | 0.648 | [0.045, 1.911] |  | 1.001 | 3,201 | 4,273 |
| GP SD | GP (DOY × Landscape diversity) SD – Hoverfly abundance | 0.696 | 0.681 | [0.102, 2.183] |  | 1.000 | 3,874 | 4,140 |
| GP SD | GP (DOY × Managed green cover) SD – Hoverfly abundance | 0.520 | 0.780 | [0.042, 2.291] |  | 1.001 | 3,083 | 4,816 |
| GP SD | GP (DOY × Seminatural cover) SD – Hoverfly abundance | 0.980 | 0.730 | [0.229, 2.496] |  | 1.001 | 3,301 | 3,405 |
| GP SD | GP (DOY × Floral richness) SD – Hoverfly abundance | 1.295 | 0.860 | [0.493, 3.101] |  | 1.001 | 5,031 | 5,748 |
| GP SD | GP (DOY) SD – Hoverfly abundance | 0.846 | 0.782 | [0.224, 2.446] |  | 1.000 | 3,823 | 4,166 |
| GP SD | GP (Spatial) SD – Hoverfly abundance | 0.910 | 0.897 | [0.108, 2.650] |  | 1.001 | 3,111 | 3,844 |
| Multilevel SD | City SD – Temperature | 0.829 | 0.769 | [0.350, 2.561] |  | 1.001 | 3,760 | 4,722 |
| Multilevel SD | City SD – Edge density | 0.303 | 0.563 | [0.059, 1.468] |  | 1.001 | 1,951 | 3,262 |
| Multilevel SD | City SD – Landscape diversity | 0.405 | 0.614 | [0.130, 1.796] |  | 1.002 | 2,441 | 3,257 |
| Multilevel SD | City SD – Managed green cover | 0.213 | 0.481 | [0.024, 1.248] |  | 1.001 | 1,962 | 3,252 |
| Multilevel SD | City SD – Seminatural cover | 0.912 | 0.835 | [0.385, 2.763] |  | 1.002 | 3,156 | 4,543 |
| Multilevel SD | City SD – Hoverfly abundance | 0.612 | 0.910 | [0.055, 2.686] |  | 1.000 | 4,524 | 4,657 |

**Supplementary Table 22.** Temporal dispersion of environmental coefficient trajectories for species richness in bees, wasps and hoverflies, compared with 100 datasets simulated under temporally constant environmental associations. Observed root-mean-square deviation (RMSD) measures the temporal variability of each fitted coefficient relative to its temporal mean. The null median and median absolute deviation (MAD) summarise the simulated RMSD distribution. The threshold equals the null median plus three MADs, and the MAD-standardised score (Z(MAD)) equals (observed RMSD − null median)/null MAD. Values of Z(MAD) > 3 indicate temporal dispersion exceeding this simulation-based threshold. Direct and total urban-intensity associations are listed separately.

| **Guild** | **Effect** | **RMSD observed** | **Null median** | **Null MAD** | **Threshold** | **Z (MAD)** |
| --- | --- | --- | --- | --- | --- | --- |
| Bee | Total effect (impervious cover) | 0.082 | 0.097 | 0.015 | 0.141 | -0.98 |
| Bee | Direct effect (impervious cover) | 0.056 | 0.074 | 0.018 | 0.130 | -1.00 |
| Bee | Temperature | 0.112 | 0.066 | 0.013 | 0.107 | 3.39 |
| Bee | Edge density | 0.074 | 0.072 | 0.016 | 0.120 | 0.11 |
| Bee | Landscape diversity | 0.074 | 0.069 | 0.014 | 0.111 | 0.37 |
| Bee | Managed green cover | 0.049 | 0.072 | 0.015 | 0.118 | -1.45 |
| Bee | Seminatural cover | 0.076 | 0.070 | 0.013 | 0.110 | 0.41 |
| Bee | Floral richness | 0.122 | 0.069 | 0.014 | 0.111 | 3.74 |
| Bee | Bare soil | 0.077 | 0.068 | 0.017 | 0.118 | 0.52 |
| Wasp | Total effect (impervious cover) | 0.147 | 0.102 | 0.014 | 0.144 | 3.20 |
| Wasp | Direct effect (impervious cover) | 0.071 | 0.071 | 0.014 | 0.113 | -0.02 |
| Wasp | Temperature | 0.151 | 0.068 | 0.016 | 0.116 | 5.16 |
| Wasp | Edge density | 0.062 | 0.073 | 0.016 | 0.120 | -0.69 |
| Wasp | Landscape diversity | 0.086 | 0.072 | 0.018 | 0.127 | 0.78 |
| Wasp | Managed green cover | 0.065 | 0.070 | 0.015 | 0.114 | -0.36 |
| Wasp | Seminatural cover | 0.197 | 0.080 | 0.016 | 0.129 | 7.11 |
| Wasp | Floral richness | 0.091 | 0.079 | 0.023 | 0.147 | 0.54 |
| Hoverfly | Total effect (impervious cover) | 0.215 | 0.168 | 0.020 | 0.229 | 2.29 |
| Hoverfly | Direct effect (impervious cover) | 0.090 | 0.126 | 0.024 | 0.199 | -1.48 |
| Hoverfly | Temperature | 0.124 | 0.121 | 0.024 | 0.193 | 0.14 |
| Hoverfly | Edge density | 0.106 | 0.108 | 0.021 | 0.173 | -0.11 |
| Hoverfly | Landscape diversity | 0.168 | 0.110 | 0.022 | 0.175 | 2.68 |
| Hoverfly | Managed green cover | 0.099 | 0.124 | 0.035 | 0.230 | -0.70 |
| Hoverfly | Seminatural cover | 0.234 | 0.119 | 0.021 | 0.182 | 5.44 |
| Hoverfly | Floral richness | 0.311 | 0.111 | 0.028 | 0.195 | 7.17 |

**Supplementary Table 23.** Temporal dispersion of environmental coefficient trajectories for abundance in bees, wasps and hoverflies, compared with 100 datasets simulated under temporally constant environmental associations. Observed root-mean-square deviation (RMSD) measures the temporal variability of each fitted coefficient relative to its temporal mean. The null median and median absolute deviation (MAD) summarise the simulated RMSD distribution. The threshold equals the null median plus three MADs, and the MAD-standardised score (Z(MAD)) equals (observed RMSD − null median)/null MAD. Values of Z(MAD) > 3 indicate temporal dispersion exceeding this simulation-based threshold. Direct and total urban-intensity associations are listed separately.

| **Guild** | **Effect** | **RMSD observed** | **Null median** | **Null MAD** | **Threshold** | **Z (MAD)** |
| --- | --- | --- | --- | --- | --- | --- |
| Bee | Total effect (impervious cover) | 0.145 | 0.129 | 0.019 | 0.187 | 0.81 |
| Bee | Direct effect (impervious cover) | 0.089 | 0.094 | 0.018 | 0.147 | -0.28 |
| Bee | Temperature | 0.245 | 0.095 | 0.020 | 0.156 | 7.45 |
| Bee | Edge density | 0.087 | 0.099 | 0.021 | 0.161 | -0.59 |
| Bee | Landscape diversity | 0.201 | 0.086 | 0.017 | 0.136 | 6.89 |
| Bee | Managed green cover | 0.079 | 0.100 | 0.025 | 0.175 | -0.81 |
| Bee | Seminatural cover | 0.106 | 0.111 | 0.026 | 0.189 | -0.17 |
| Bee | Floral richness | 0.126 | 0.103 | 0.027 | 0.183 | 0.87 |
| Bee | Bare soil | 0.120 | 0.088 | 0.019 | 0.143 | 1.76 |
| Wasp | Total effect (impervious cover) | 0.162 | 0.129 | 0.016 | 0.175 | 2.14 |
| Wasp | Direct effect (impervious cover) | 0.075 | 0.094 | 0.017 | 0.145 | -1.11 |
| Wasp | Temperature | 0.217 | 0.092 | 0.021 | 0.155 | 5.90 |
| Wasp | Edge density | 0.118 | 0.090 | 0.019 | 0.148 | 1.44 |
| Wasp | Landscape diversity | 0.161 | 0.087 | 0.020 | 0.146 | 3.75 |
| Wasp | Managed green cover | 0.096 | 0.093 | 0.018 | 0.147 | 0.15 |
| Wasp | Seminatural cover | 0.222 | 0.097 | 0.022 | 0.163 | 5.66 |
| Wasp | Floral richness | 0.179 | 0.081 | 0.016 | 0.128 | 6.27 |
| Hoverfly | Total effect (impervious cover) | 0.334 | 0.234 | 0.034 | 0.337 | 2.91 |
| Hoverfly | Direct effect (impervious cover) | 0.120 | 0.165 | 0.029 | 0.253 | -1.55 |
| Hoverfly | Temperature | 0.186 | 0.160 | 0.040 | 0.280 | 0.65 |
| Hoverfly | Edge density | 0.184 | 0.150 | 0.026 | 0.227 | 1.34 |
| Hoverfly | Landscape diversity | 0.298 | 0.148 | 0.030 | 0.236 | 5.09 |
| Hoverfly | Managed green cover | 0.172 | 0.158 | 0.040 | 0.277 | 0.33 |
| Hoverfly | Seminatural cover | 0.403 | 0.160 | 0.035 | 0.264 | 7.03 |
| Hoverfly | Floral richness | 0.525 | 0.142 | 0.032 | 0.239 | 11.88 |

**Supplementary Table 24.** Prior distributions specified for the Bayesian hierarchical models and structural equation models. Priors are organised by model type and parameter class; the final column gives additional implementation notes where applicable. Distribution names and parameter values are reproduced as specified in the fitted models.

| **Model type** | **Parameter** | **Prior** | **Note** |
| --- | --- | --- | --- |
| LU models (brms) | b (population-level effects) | normal(0, 1) |  |
|  | Intercept | student_t(3, μ, 2.5) | Auto-scaled from response |
|  | sd (group-level SD) | student_t(3, 0, 2.5)⁺ |  |
|  | sdgp (GP SD) | student_t(3, 0, 2.5)⁺ |  |
|  | lscale (GP lengthscale — DOY) | inv_gamma(1.558, 0.066) | K = 15, c = 2 |
|  | lscale (GP lengthscale — spatial) | inv_gamma(1.494, 0.057) | K = 60, c = 2 |
|  | shape (overdispersion) | inv_gamma(0.4, 0.3); gamma(2, 0.7) for hoverfly richness | Richness / abundance outcomes (gamma(2, 0.7) for hoverfly richness) |
| SEM demographic (brms) | b (population-level effects) | normal(0, 1) |  |
|  | Intercept | student_t(3, μ, 2.5) | Submodel-specific auto-scale |
|  | sd (city random intercept) | student_t(3, 0, 2.5)⁺ |  |
|  | sdgp (GP SD) | student_t(3, 0, 2.5)⁺ |  |
|  | lscale (GP lengthscale) | inv_gamma(1.558, 0.066) (DOY) \| inv_gamma(1.494, 0.057) (spatial) | K = 15, c = 2 (DOY); K = 60, c = 2 (spatial) |
|  | sigma (mediators), sigma / shape (outcome) | student_t(3, 0, 2.5)⁺ / inv_gamma(0.4, 0.3); gamma(2, 0.7) for hoverfly richness | sigma for the Gaussian mediators; shape for the negbinomial outcome (richness/abundance; gamma(2, 0.7) for hoverfly richness) |
| SEM trait CWM (brms) | b (population-level effects) | normal(0, 1) |  |
|  | Intercept | student_t(3, μ, 2.5) | Submodel-specific auto-scale |
|  | sd (city random intercept) | student_t(3, 0, 2.5)⁺ |  |
|  | sdgp (GP SD) | student_t(3, 0, 2.5)⁺ | K = 15, c = 2 (temporal); K = 20, c = 2 (spatial) |
|  | sigma (all submodels) | student_t(3, 0, 2.5)⁺ |  |
|  | rescor (residual correlation) | lkj_corr_cholesky(1) |  |
| SEM community — mediator submodel (Stan) | a_med (mediator intercepts) | normal(0, 1) |  |
|  | b_med_imp (impervious → mediator) | normal(0, 0.3) |  |
|  | b_med_doy (DOY → LST) | normal(0, 0.3) |  |
|  | sigma_med_resid (mediator residual SD) | exponential(1) |  |
|  | L_Omega_resid (mediator residual corr.) | lkj_corr_cholesky(2) |  |
|  | sigma_city_med / sigma_site_med (RE SD) | exponential(1) |  |
|  | L_city_rho / L_site_rho (RE corr.) | lkj_corr_cholesky(2) |  |
|  | z_city_med / z_site_med (non-cent. RE) | std_normal() |  |
| SEM community — outcome submodel (Stan) | alpha (outcome intercept) | normal(0, 0.7) |  |
|  | beta_imp_direct, beta_med, beta_controls | normal(0, 0.3) |  |
|  | beta_geo_doy (Geo x DOY interaction) | normal(0, 0.3) | Alternative Geo x DOY specification only |
|  | sigma_city_outcome (city SD) | normal(0, 0.1) |  |
|  | sigma_site_outcome[j] (site SD, per city) | exponential(1) |  |
|  | z_city_outcome / z_site_outcome (non-cent. RE) | std_normal() |  |
|  | kappa (beta precision) | exponential(0.1) |  |
|  | cutpoints (ordered) | induced_dirichlet(rep_vector(1,3), 0) |  |

**References**

1.	Folmer, O., Black, M., Hoeh, W., Lutz, R. & Vrijenhoek, R. DNA primers for amplification of mitochondrial cytochrome c oxidase subunit I from diverse metazoan invertebrates. *Mol. Mar. Biol. Biotechnol.* **3**, 294–299 (1994).

2.	Ratnasingham, S. & Hebert, P. D. N. bold: The Barcode of Life Data System (http://www.barcodinglife.org). *Mol. Ecol. Notes* **7**, 355–364 (2007).

3.	Sayers, E. W. *et al.* Database resources of the National Center for Biotechnology Information in 2025. *Nucleic Acids Res.* **53**, D20–D29 (2025).
